# Phylogeny-guided framework for combinatorial natural product diversification

**DOI:** 10.64898/2026.12.14.773958

**Authors:** Patrick Gonschorek, Christian Schelhas, Simon Klute, Melina Flakowski, Yaro Fokken, Lea Helfrich, Yossr Salama, Jaisaiarun Prathapam Srinivasan, Vishal Amith Kannan, Felix Künzer, Amalia Barsegian, Namaz Davrishov, Joelina Gärtner, Rowena-Elen Günther, Hans Christian Groß, Jonghak Im, Lena Jakobi, Jannik Johannes, Pascal Lindemann, Anna-Sophia Rydzeck, Kardelen Şabanoğlu, Yaroslav Smetana, Evmorfia Solakoudi, Johannes Wichert, Jennifer Herrmann, Karsten Siems, Sebastian Kaiser, Lars M. Voll, Georg K. A. Hochberg, Helge B. Bode

## Abstract

Non-ribosomal peptide synthetases (NRPSs) are biosynthetic assembly lines that generate diverse natural products with often promising biological activities. Due to their modular nature, NRPSs can be engineered applying synthetic biology methods, but engineering success is still difficult to predict. Here, we developed a scalable platform combining DNA- and protein-level combinatorics for high-throughput construction of hybrid NRPS enzymes. This platform provided the experimental scale needed to uncover NRPS compatibility patterns. Systematic diversification of a cyclic depsipeptide scaffold revealed that engineering success strongly correlates with evolutionary relatedness between the two fused NRPSs. Hybrids derived from related NRPS parts were 2.3-fold more likely to be functional than those from distant NRPSs, indicating that NRPS engineerability is constrained by assembly-line context and evolutionary history. Thioesterase sequence similarity proved to be a robust predictor of hybrid functionality, providing a simple metric of assembly-line compatibility. By integrating scalable assembly with compatibility scoring, our platform establishes a generalizable framework for diversifying natural products.

## INTRODUCTION

Natural products (NPs) have provided the structural blueprints for many of the most transformative clinical drugs, including antibiotics such as penicillin, anticancer agents such as paclitaxel, and immunosuppressants such as cyclosporin^1,2^. Evolution has generated structurally complex NP scaffolds that remain largely unmatched by synthetic compound libraries^3^. Yet this same structural complexity limits their accessibility by synthetic chemistry. Limited systematic derivatization strategies for NPs restrict the exploration of their structure-activity relationships, eventually slowing down their development into therapeutics. Technologies for systematic diversification of synthetically inaccessible NPs remain limited to derivatization or semisynthesis, which often addresses only the compounds’ periphery, and combinatorial biosynthesis, which can also address the backbone, but both strategies operate at comparatively low throughput^4^. Therefore, new technologies that have the potential to systematically and rapidly derivatize NPs into large, well-defined libraries could revive drug discovery from natural products.

Non-ribosomal peptide synthetases (NRPSs) represent particularly attractive targets for such approaches. NRPS enzymes assemble peptide natural products in an assembly-line-like fashion using modules composed of adenylation (A), thiolation (T), and condensation (C) domains and a final thioesterase (TE) domain that leads to linear or cyclic peptides via hydrolysis or N- or side chain- to C-terminal macrocyclization. Additionally, several modifications that are rarely found in ribosomal peptides, are commonly introduced directly during the biosynthesis, such as amino acid (AA) epimerization, dehydration, heterocyclization, N-methylation, or oxidation by specific domains. Therefore, NRPs can access a chemical space way beyond the 20 proteinogenic AAs, with more than 300 different building blocks that have been described, some of them derived from hybrids of NRPS with polyketide synthases (PKS)^5^. More recently, it was also shown that natural NRPSs can in fact accept non-natural and non-canonical AAs at surprisingly high incorporation rates^6^.

Overall, the modular architecture of NRPS and NRPS/PKS hybrids should in principle allow the assembly of different biosynthetic units to create novel peptides. In practice, however, many engineered hybrids remain inactive and the rules that determine compatibility between exchanged modules remain poorly understood^7,8^. Recent improvements in the field of NRPS engineering showed that evolutionarily the T domain belongs to the downstream C domain. It was also found that the T domains offer a fusion point to exchange TCA tridomains almost without affecting the functionality of the entire synthetase. Keeping the T and its following C domain intact explains the success of the eXchange Unit (XU)^9^ and eXchange Unit between T domains (XUT)^7^ approaches.

Another longstanding question, however, remained unsolved: Which NRPS recombinations are most likely to retain catalytic activity? The exceptional complexity of NRPS systems, whose activity depends on coordinated protein-protein and protein-substrate interactions across large multidomain assembly lines, makes this question challenging to address^10–12^. So far neither structural nor computational approach have provided a validated framework for predicting the functionality of hybrid NRPS enyzmes^13,14^. One reason may be the lack of systematic, large-scale datasets on hybrid NRPSs, which are difficult to generate because current NRPS derivatization technologies remain labour-intensive and poorly scalable.

Existing derivatization strategies that operate at the DNA-level are based on Gibson cloning or Golden Gate Assembly and rely on specific overhangs that hard-code the order of the underlaying NRPS fragments. Although such approaches can be performed in high-throughput, the reuse of the generated NRPS fragments to produce additional hybrid NRPS is limited due the hard-code overhangs^15,16^. To bypass this limitation, DNA-level assembly can be combined with protein-level reconstitution to create a two-level engineering strategy in which the same NRPS building blocks can be reused across multiple combinations. Protein-level approaches such as synthetic zippers (SYNZIPs)^17^ or split inteins^8^ enable separately encoded NRPS fragments to assemble into functional hybrid enzymes, thereby adding a second combinatorial layer without requiring every full-length NRPS variant to be cloned individually.

Here, we combine Golden Gate assembly with a tripartite split-intein architecture to create a two-level platform in which the same donor module can be introduced into multiple positions within an NRPS, alleviating the aforementioned limitations. This strategy enables highly scalable generation of combinatorial NRPS libraries while minimizing cloning and validation requirements. This enables the generation of large datasets, needed to address the fundamental question about module compatibility. By applying this platform to a cyclic depsipeptide scaffold using 36 donor modules systematically in three positions, we generated and analysed 108 engineered NRPSs. This compatibility dataset revealed that engineering success is strongly associated with evolutionary relatedness between donor and acceptor cluster, with TE domain similarity serving as a reliable predictor of hybrid functionality.

## RESULTS

### Two-level recombination increases combinatorial power

A major limitation of current NRPS engineering strategies is that donor building blocks are typically tied to a specific position within the assembly line. Consequently, increasing library size rapidly increases the number of plasmids that must be generated. We therefore sought to develop a more modular strategy in which a single donor can be inserted at different positions of an NRPS.

To enable biosynthetic diversification of three amino acids of a non-ribosomal peptide (NRP), three corresponding XUT modules in the NRPS must be exchanged. Using conventional DNA- or protein-level engineering, separate position-specific donor sets would be required for each of the three target positions. To overcome this limitation, we designed three orthogonal expression vectors that use the same pair of Golden Gate overhangs (‘A/B’). This allows each standardized donor unit to be introduced at any of the three positions and the resulting expression plasmids to be subsequently shuffled at the protein level (**Fig. 1a**). With 36 donor units available independently at each position, the two-level strategy provides 36^3^ = 46’656 possible hybrid NRPSs. In contrast, using either DNA-level Golden Gate assembly or protein-level shuffling alone would require the 36 available plasmids to be divided among the three positions, leaving 12 donors per position and therefore only 12^3^ = 1’728 possible hybrids (**Fig. 1b, Supplementary Fig. 1**).

**Figure 1.**
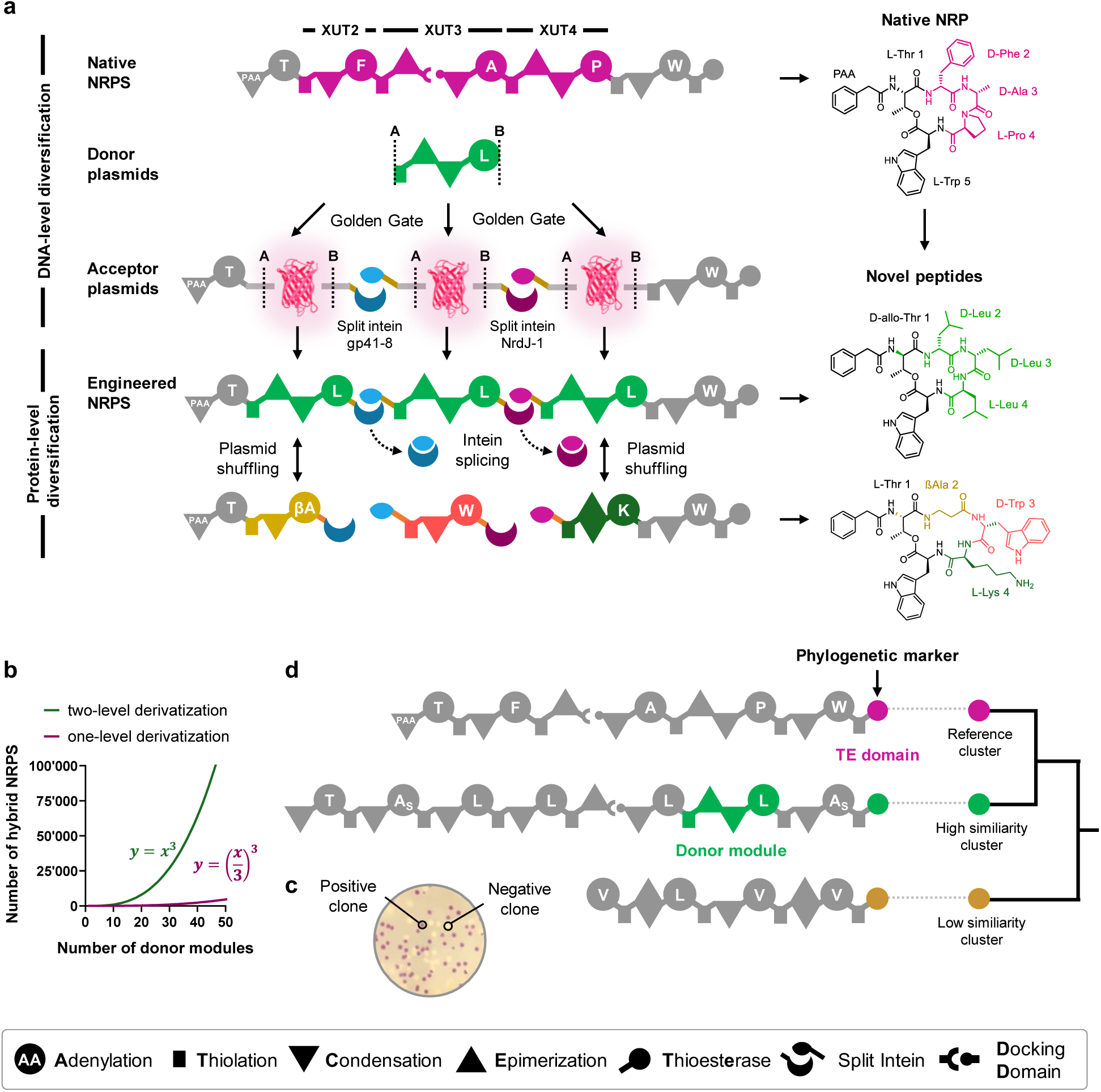
Two-level non-ribosomal peptide derivatization technology. (**a**) XUT2, XUT3, and XUT4 of the native ChpAB NRPS producing chaiyaphumine were targeted for diversification, allowing replacements of the three amino acids 2-4 in the parent compound. Universal donor XUT modules were introduced into three position-specific acceptor plasmids by Golden Gate cloning, replacing an mCherry drop-out cassette. Co-expression of the three resulting plasmids enabled split-intein-mediated splicing of the NRPS fragments to generate the engineered assembly line, that produces a novel peptide derivatized at three positions. Subsequent shuffling of the expression plasmids created an additional cloning-free combinatorial layer. (**b**) Theoretical scaling of accessible hybrid NRPSs for two-level versus one-level diversification. The calculations are illustrated in Supplementary Fig. 1 using a numerical example with three donor modules. (**c**) Clones with successful Golden Gate cloning were identified as white colonies, resulting from dropout of the mCherry cassette. (**d**) Schematic of phylogeny-guided donor-module selection. The terminal thioesterase (TE) domain was used as a phylogenetic marker to rank biosynthetic gene clusters by similarity to the ChpAB cluster. XUT modules with the desired substrate specificity and C-domain architecture were preferentially selected from clusters with high TE-domain similarity.

### Chaiyaphumine as an engineering scaffold

For realizing this concept of a NP derivatization platform, we selected an NRPS from *Xenorhabdus*, which produces chaiyaphumine, a highly constrained five AA cyclic depsipeptide containing two D-amino acids and an N-terminal acyl moiety (**Fig. 1a**), structural features associated with enhanced affinity, stability, and permeability. Furthermore, chaiyaphumine has reported activity against *Plasmodium falciparum* (IC_50_ = 0.61 μM)^18^ and represents a challenging scaffold for chemical synthesis due to the difficult macrocyclization reaction^19^, making it an interesting candidate for biosynthetic diversification. As systematic, biosynthetic diversification of natural products remains difficult with existing technologies, we used chaiyaphumine as a model scaffold to test how extensively its structure could be diversified and which chemical space could be accessed through NRPS engineering.

The native NRPS system is composed of two proteins, carrying five modules or XUTs (**Fig. 1a**). Here, we used the XUT^I^ engineering strategy^7^, which preserves T-C-A tridomains as intact units. We targeted XUT2, XUT3, and XUT4 for derivatization, which keeps the two amino acids required for ester-bond formation constant, and therefore likely minimizes interference with TE-domain-mediated cyclization. We decided to use the previously established tripartite split-intein system using the two orthogonal pairs gp41-8 and NrdJ-1^8^, placing each targeted XUT module on a separate plasmid. The first plasmid also contained the upstream XUT1, while the third plasmid also contained the last XUT5 module and the TE domain. In addition to chaiyaphumine, we similarly split the szentiamide^20^ and the xentrivalpeptide^21^ NRPS that produce two structurally similar cyclic depsipeptides, onto the same three plasmids. All three systems produced the expected NRPs after heterologous expression in *E. coli* DH10B::*mtaA*^22^, with high production observed for chaiyaphumine and xentrivalpeptide and slightly lower production observed for szentiamide (**Supplementary Fig. 2**). Production titers for chaiyaphumine D (**1**) and A (**2**) reached 21.8 and 3.4 mg/L after 3 days, respectively (**Supplementary Fig. 3**).

To assess the derivatization potential of chaiyaphumine we shuffled the initiation, elongation and termination plasmids of the three NRPS systems at the protein level, taking advantage of the two orthogonal split-intein pairs (**Supplementary Fig. 4a**). Of the 27 possible combinations, 21 produced the expected peptides (**Supplementary Figs. 4b, c and 5**). All six nonproductive combinations contained at least one module from the szentiamide producing NRPS SzeS. In contrast to the chaiyaphumine and xentrivalpeptide producing NRPS, SzeS contains not E-^D^C_L_ didomains but dual C/E domains, already suggesting a different evolutionary history of these NRPSs. The chaiyaphumine and xentrivalpeptide NRPS produced two derivates with either N-terminal phenylacetic acid (PAA) or acetic acid (C2) (chaiyaphumine A (**2**) and D (**1**) and xentrivalpeptide A (**5**) and B (**4**), respectively). Subsequent experiments focused on the PAA derivative **2** for relative quantification. The large number of productive hybrids confirmed that the chaiyaphumine NRPS ChpAB is a suitable biosynthetic platform for our systematic diversification study.

### Establishing a systematic derivatization platform

Having selected the ChpAB as a suitable NRPS for derivatization, we next had to establish a standardized GoldenGate cloning strategy. Golden Gate cloning was previously established for NRPS engineering, but only at the XUT^IV^ position relying on the conserved FFxxGGxS motif within the T domain, using different codon usages of the two glycine residues^15^. Here we wanted to use the XUT^I^ site upstream of the T domain, where no such highly conserved motif is present. Therefore, we introduced a two amino acid Ala-Ser linker to be able to use standardized Golden Gate overhangs also at the XUT^I^ position (**Supplementary Fig. 6**). To confirm that the two additionally introduced amino acids do not impair NRPS activity, scar control experiments were conducted at each site individually, and at all three sites simultaneously. The control experiments showed no significant change in chaiyaphumine A production (**Supplementary Fig. 7**). We then designed a set of three acceptor vectors were the native XUT modules was replaced with an mCherry dropout cassette surrounded by two BsaI sites generating ‘A/B’ overhangs within the Ala-Ser linker (**Fig. 1a**). This allows insertion of the same donor with complementary ‘A/B’ overhangs into all three acceptor vectors via BsaI-based Golden Gate cloning. Successful cloning success can be confirmed optically as white colonies, through replacement of the mCherry cassette (**Fig. 1c**). Subsequently, the resulting expression plasmids can be shuffled at the protein level to generate NRPS combinations without further cloning.

With this standardized exchange system in place, the next challenge was to find a set of donor modules that would expand the chemical diversity of the peptide but also remain functional in the chaiyaphumine assembly line. We aimed to include modules incorporating all 20 proteinogenic amino acids, each with and without an epimerization function. To this end, we asked how to select donor modules that would remain functional in the chaiyaphumine assembly line. To answer this question, we sought inspiration from NRPS evolution: Due to horizontal gene transfer, gene and species trees are often incongruent in bacteria. Therefore, species relatedness cannot be used to reliably infer BGC relatedness. Additionally, A and C domains are affected by individual duplication and recombination events that cause additional incongruences between the gene tree and trees of those individuals’ domains. Since the TE-domain usually occurs just once in an NRPS and is not affected by recombination events, it can serve as a phylogenetic yardstick to determine the relationships of different NRPS^23^. We hypothesized that XUT modules from evolutionarily related pathways would be more compatible than modules from distant pathways. Hence, we used the TE domain to search for related clusters that contained XUT modules with the desired architecture and specificity. (**Fig. 1d**).

Using the chaiyaphumine TE sequence as a query, we mined 60 *Xenorhabdus* and *Photorhabdus* (XP) genomes for related NRPS clusters. Candidate clusters were filtered for the presence of an A domain with the desired substrate specificity and then ranked by TE similarity. For each substrate specificity, we selected both an XUT module with an epimerizing C domain (E-^D^C_L_ or dual C/E) and one with a non-epimerizing ^L^C_L_ domain (**Fig. 2a**).

**Figure 2.**
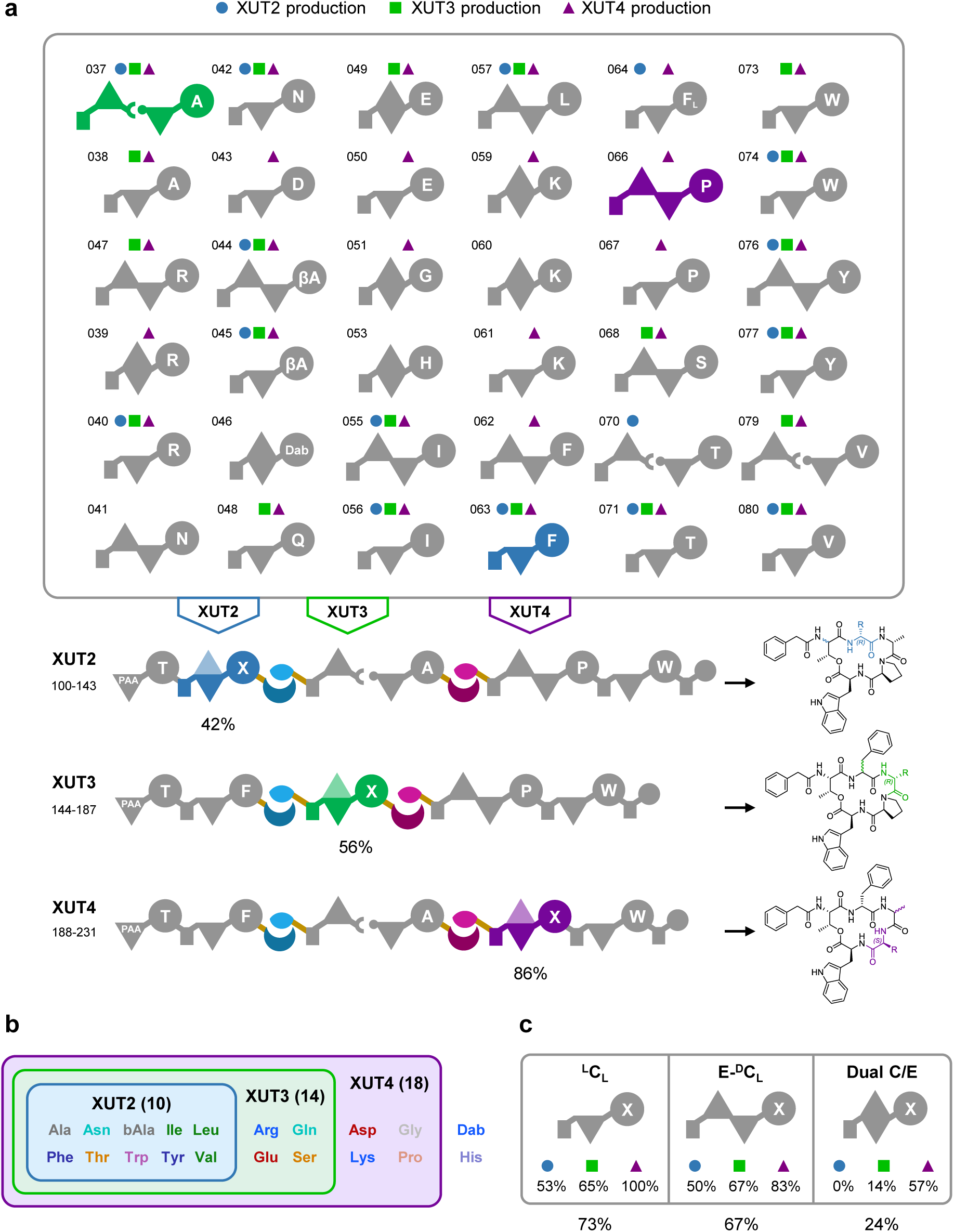
Derivatization of the chaiyaphumine scaffold using single donor modules with 20 different amino-acid specificities and varying epimerization functions. (**a**) 36 donor XUT modules with different substrate specificities and C-domain architectures, including the three native XUT modules, were tested individually at XUT2, XUT3, and XUT4 of the ChpAB NRPS. Colored symbols indicate production of the expected peptide after exchange at XUT2 (blue circles), XUT3 (green squares), or XUT4 (purple triangles). Overall engineering success increased from 42% at XUT2 to 56% at XUT3 and 86% at XUT4. Representative peptide structures illustrate diversification at the respective positions. (**b**) Amino-acid specificities of productive donor modules at XUT2, XUT3, and XUT4. Boxes indicate the increasing substrate diversity tolerated toward downstream positions. (**c**) Engineering success rates according to donor C-domain architecture. Success rates are shown for ^L^C_L_, E-^D^C_L_, and dual C/E-containing donor modules at XUT2, XUT3, and XUT4, with overall success rates indicated below. Data represent *n* = 2 biological replicates. For NRPS domain symbols, see Fig. 1.

### NRPS hybrids reveal assembly line context-dependence

Out of the 60 XP genomes, we extracted modules from 19 genomes, originating from 29 different BGCs (**Supplementary Fig. 8, Supplementary Table 1**). 36 donor XUT modules were successfully generated and transferred into all three corresponding expression vectors, yielding 36 initiation, elongation, and termination vectors, respectively (**Supplementary Table 2**). This design enabled direct testing of 108 single-exchange NRPS combinations, in which only one XUT position was replaced at a time (**Fig. 2a**, **Supplementary Fig. 14, Supplementary Fig. 15, Supplementary Table 10**). Each construct was analysed by LC-MS for expected peptide production.

Overall, 66 of 108 single-exchange combinations produced the expected peptide (61%), but success depended strongly on exchanged position. Replacement of XUT2 yielded detectable products for 15 (42%), XUT3 for 20 (56%), and XUT4 for 31 of the 36 modules (86%), respectively (**Fig. 2a**). Thus, compatibility increased progressively toward the end of the assembly line: 32 of 36 (89%) were active in at least one position. This suggests that catalytic inactivity is reflected by position-dependent incompatibility rather than general inactivity of the donor module.

This increasing downstream tolerance was also reflected in the amino-acid diversity accepted at each position. Productive XUT2, XUT3, and XUT4 exchanges covered 10, 14, and 18 amino-acid specificities, respectively. Remarkably, all specificities tolerated at upstream positions were retained downstream, resulting in a nested substrate pattern (**Fig. 2b**).

We next asked whether donor C-domain class was associated with engineering success. Across all 108 single-module exchanges, ^L^C_L_-containing donors were productive in 37 of 51 combinations (73%), E-^D^C_L_-containing donors in 24 of 36 combinations (67%), and dual C/E-containing donors in only 5 of 21 combinations (24%). Thus, ^L^C_L_ and E-^D^C_L_ donors showed comparable success rates, whereas dual C/E-containing donors were noticeably less compatible with the ChpAB NRPS (**Fig. 2c**) that originally did not contain dual C/E domains (**Fig. 1a**).

One possible explanation for the increased engineering success for downstream modules in the investigated ChpAB NRPS is that substrates introduced early in the assembly line must pass a greater number of downstream catalytic steps. Condensation and epimerization domains may contribute to this filtering by imposing selectivity for the donor substrate, as in XUT-based engineering, C domains must process non-native substrates at their donor site. However, this dataset suggests, that this could be a preference for a specific subset of amino acids, rather than a specific amino acid.

### Cluster similarity correlates with NRPS engineering success

We next asked whether engineering success could be predicted from the evolutionary relatedness of donor and reference NRPSs. We therefore ranked the data by TE sequence between the donor pathway and the chaiyaphumine reference (**Fig. 3a**). Interestingly, this analysis clearly separated the donor set into two groups: one with similarities above 50%, ranging from 56 to 100%, and a second with similarities below 50%, ranging from 20 to 29%, with no values in between 30 and 55%. Related donor modules showed a high engineering success rate, with 46 of 54 tested combinations producing the expected peptide (85%). By contrast, unrelated donor modules were substantially less compatible, with only 20 of 54 combinations producing detectable products (37%). Thus, cluster relatedness was strongly associated with engineering success across the 108 single-exchange constructs.

**Figure 3.**
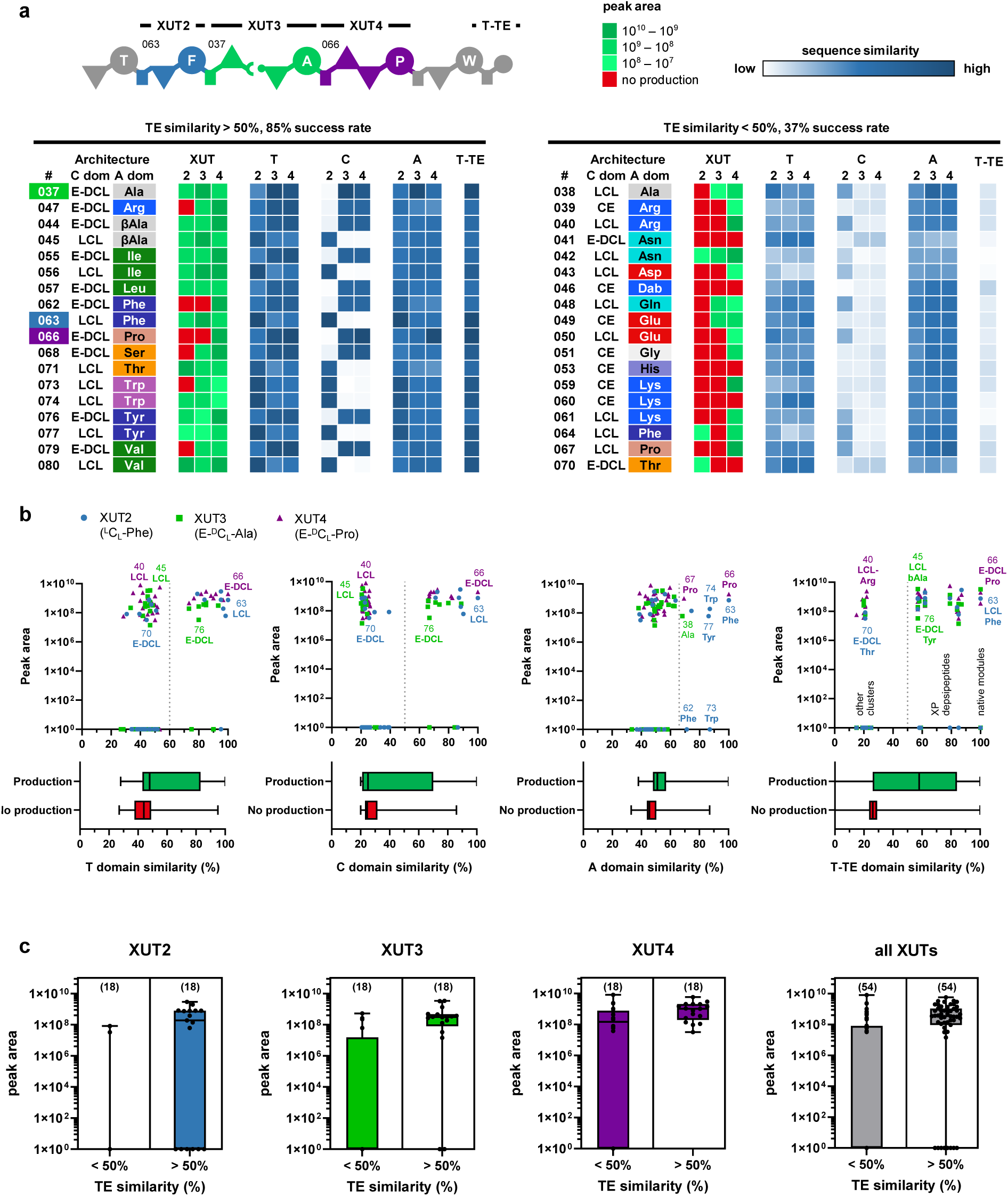
TE domain similarity correlates with engineering success. (**a**) Donor modules were grouped according to TE-domain similarity to the ChpAB NRPS into a high-similarity (>50%) and a low-similarity (<50%) group. For each XUT donor module, C-domain architecture and predicted A-domain substrate specificity are indicated. Production of the expected peptide after exchange at XUT2, XUT3, or XUT4 is indicated in three peak-area categories (green) or as no detectable production (red). Sequence similarities of the individual T, C, and A domains to the respective native ChpAB domains, as well as the similarity of the respective TE domains to the ChpB-TE are shown (white = low similarity, blue = high similarity). The three native modules 063 (XUT2, blue), 037 (XUT3, green), and 066 (XUT4, purple) are highlighted. Donors from the high-TE-similarity group were productive in 85% of tested combinations, compared with 37% for the low-similarity group. (**b**) Relationship between sequence similarity and peptide production for T, C, A, and TE domains. Peak areas of the expected NRP products are plotted against sequence similarity for exchanges at XUT2 (blue circles), XUT3 (green squares), and XUT4 (purple triangles); selected donor modules are labeled. Box plots below summarize sequence-similarity distributions for productive vs nonproductive combinations. (**c**) Peptide production shown as peak area, was binned according to <50% or >50% TE-domain similarity, and shown separately for XUT2, XUT3, XUT4, and all positions combined. Individual data points represent tested donor-position combinations; numbers above the groups indicate the number of data points. Data represent mean of n = 2 biological replicates. For NRPS domain symbols, see Fig. 1.

Additionally, within the two groups of donor modules form related and unrelated clusters, we observed two distinct pools of amino acid specificity: The pool of amino acids from TE-related clusters contained mostly hydrophobic aliphatic, aromatic and polar AAs, such as Thr, Phe, Leu, Tyr, Pro, and Val. In contrast, modules from more unrelated clusters contained mostly polar and charged AAs, including Arg, Asn, Asp, Gln, Glu, His, and Lys. This suggests that NRPS cluster families operate with constrained amino acids pools^24^. C and TE domains may therefore have specialized over evolutionary time for a limited set of AAs while losing the ability to process others. The present dataset did not allow us to distinguish whether the higher success rate of related donors reflects an adaptation to a shared AA pool, a preservation of co-evolved protein-protein interactions, or both. Nevertheless, the data indicated that cluster relatedness enriches for modules that are compatible with the recipient assembly line.

To understand whether TE similarity is more informative than other similarity metrics, we calculated T, C, and A domain similarity of the donor module to the respectively exchanged module in this position. Note that in contrast to TE domain similarity, this gives three position specific scores, while TE similarity is position independent (**Fig. 3a**). Corresponding phylogenetic trees of the T, C, A, TCA, and TE domains are shown in **Supplementary Figs. 9-13**.

T domain similarity showed a trend related to C domain similarity, consistent with the known coevolution of T domains with their downstream C domains^7^. C domain similarity largely reflected C domain class, distinguishing ^L^C_L_, E-^D^C_L_, and dual C/E architectures (**Fig. 3a, b**). However, successful engineering was observed in both cases, when C domain class was preserved (module 63, 76 and 66) and when it was changed (module 70, 45, 40) resulting in an altered stereochemistry of the product. (**Fig. 3b**). Thus, C domain similarity would not provide a useful guide for diversification, as it would select for the native C domain types at the respective positions, retaining native stereochemistry. Interestingly, among epimerizing C-domain classes, E-^D^C_L_-containing donors were substantially more compatible than dual C/E-containing donors (67% vs. 24%). The lower compatibility of dual C/E-containing donors likely reflects their greater evolutionary distance, as all dual C/E modules in our dataset also originated from the low-TE-similarity group.

A domain similarity was equally uncorrelated to engineering success. Highly similar A domains generally incorporated the same or closely related substrates as the native modules (**Fig. 3a, b**). At XUT2 the most similar modules 62, 63, 73, 74, 77 also incorporate aromatic amino acids, at XUT3 the most similar module 38 would also incorporate Ala and for XUT4 modules 66, 67 would maintain Pro. However, productive hybrids were also obtained with donor modules with different A domain specificity (**Fig. 3b**). Therefore, selecting donor modules by A domain similarity would only select for modules with native-like specificity, neither being useful for diversification, nor guaranteeing engineering success.

In summary, relying on metric related to sequence similarity of the exchanged T, C or A domains would preferentially select native-like modules and therefore counteract the identification of donor modules that expand the substrate and stereochemical diversity.

In contrast, TE similarity identified donor modules that retained high compatibility while allowing variation in both, amino acid specificity and C domain type. The mean TE similarity was 75% in the pool of active exchanges vs. 25% in the unsuccessful exchanges. Importantly, the predictive value of TE similarity was observed across all three tested XUT positions, despite the position-dependent success rates described above (**Fig. 3c**). Thus, although compatibility is influenced by local assembly line context, cluster relatedness provides a robust criterion for selecting functional NRPS recombinations. Together, these data suggest that TE similarity captures an evolutionary compatibility signal that can guide NRPS engineering.

### Simultaneous exchange of multiple NRPS modules

The initial compatibility screen evaluated each donor module individually by replacing either XUT2, XUT3, or XUT4 of the ChpAB NRPS. We next asked whether donors that were functional as single exchanges could be combined in NRPSs containing multiple non-native units.

To this end, we first exchanged two modules simultaneously. Therefore, we chose module 080 (^L^C_L_-Val) that was functional at all three tested positions before and fixed it at XUT4. This exchange replaced Pro with Val and simultaneously changed the C domain architecture from E-^D^C_L_ to ^L^C_L_. Against this background, we tested 14 donors previously functional at XUT2 and 19 donors previously functional at XUT3. Twenty-five of the resulting 33 double-exchange NRPSs produced the expected peptides (76%) (**Supplementary Fig. 16, Supplementary Fig. 17**).

Next, we wanted to assemble NRPSs containing three non-native modules, by simultaneously exchanging XUT2, XUT3 and XUT4. Three donors were selected for each exchanged position, generating 27 possible combinations (**Fig. 4a**). Eight of the nine selected donors belonged to the high TE similarity group, while donor 059 (C/E-Lys) was included from the low-similarity group, but had also been functional at XUT4 before. Fifteen of the 27 triple-exchange NRPSs produced the expected peptide, corresponding to an overall success rate of 56% (**Fig. 4b, Supplementary Fig. 18, Supplementary Fig. 19**).

**Figure 4.**
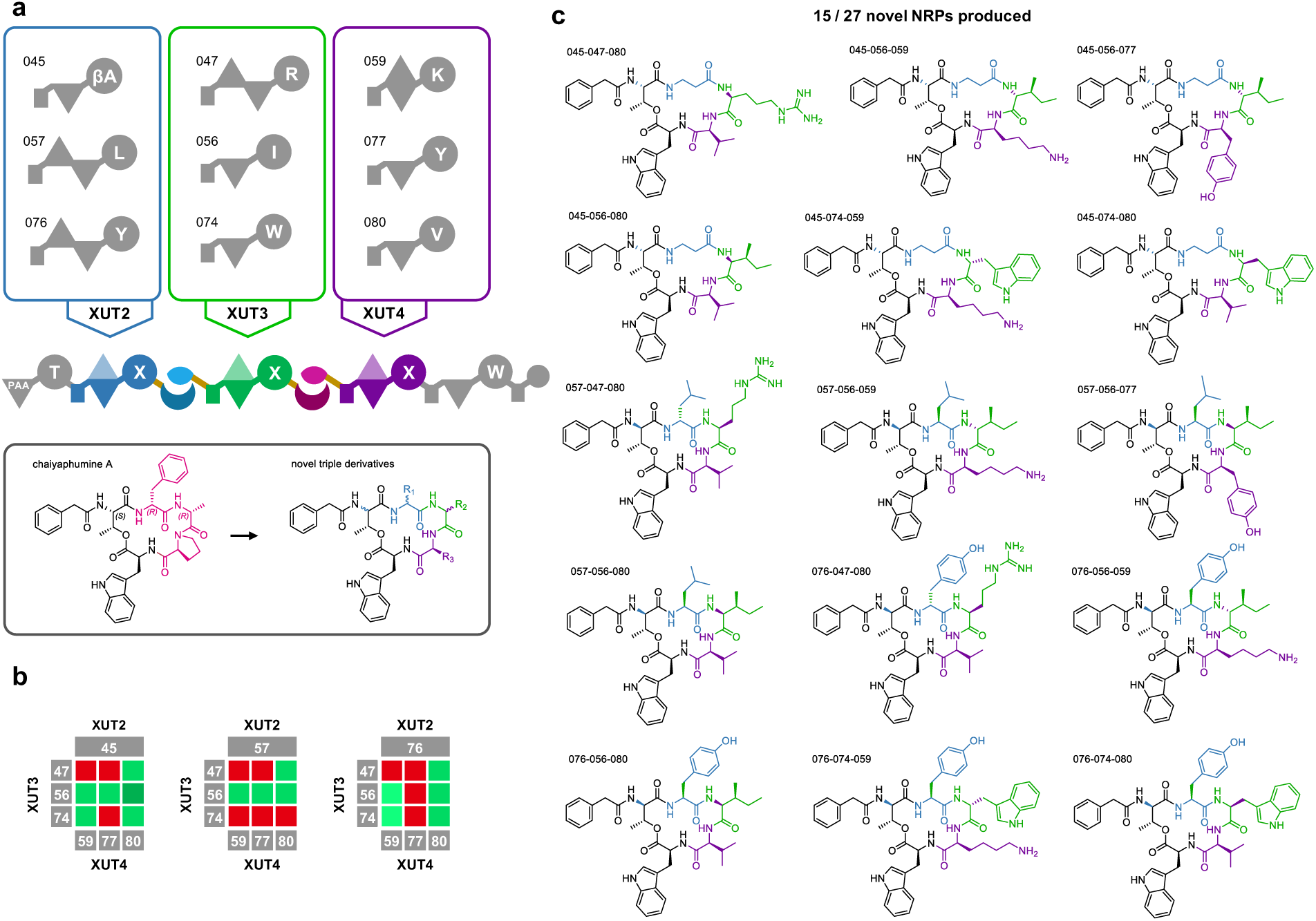
Chaiyaphumine triple derivatives. Simultaneous exchange of three XUT modules result in production of chaiyaphumine derivatives with three exchanged AAs. (**a**) Three donor modules previously functional as single exchanges were selected for each position: modules 045, 057, and 076 for XUT2; modules 047, 056, and 074 for XUT3; and modules 059, 077, and 080 for XUT4; except module 059 all from the high-TE-similarity group. Combinatorial exchange of XUT2, XUT3, and XUT4 generated 27 possible triple-exchange NRPSs. (**b**) Production of the expected peptide for all 27 triple-exchange combinations. Matrices are grouped by the XUT2 module; rows indicate the XUT3 module and columns the XUT4 module. Production is indicated in three peak-area categories (green) or as no detectable production (red). Fifteen of the 27 combinations produced the expected NRP. (**c**) Chemical structures of the 15 detected triple-exchanged chaiyaphumines. Residues and stereochemistries introduced via the XUT2, XUT3, and XUT4 module are highlighted in blue, green, and purple, respectively. For NRPS domain symbols, see Fig. 1.

Each selected donor module was represented in more than one productive triple combination, indicating that all nine modules were, in principle, suited for shuffling. The failure of individual combinations therefore likely reflects specific incompatibilities between two modules. Product-level constraints may also contribute, particularly because the chaiyaphumine scaffold forms a highly constrained macrocycle. For example, construct 076-074-077 (E-^D^C_L_-Tyr – ^L^C_L_-Trp – ^L^C_L_-Tyr) would introduces three consecutive aromatic residues, which may impair elongation, or cyclization.

Productive triple exchanges nevertheless generated peptides substantially different from the native natural product, chaiyaphumine. In construct 045-074-059, for example, the native Phe, Ala, and Pro residues were replaced by βAla, Trp, and Lys, respectively. This demonstrates that several changes in amino-acid composition can be introduced simultaneously. The fact that only about half of the combinations were catalytically active indicates that NRPS functionality remains influenced by additional factors beyond the compatibility of individual modules, which requires further investigation. Nevertheless, this demonstrates that the existing plasmid library can generate many additional NRPs without further cloning, enabling exploration of chemical space that is challenging to access by chemical synthesis. Overall, we characterized 128 new-to-nature compounds, comprising 31 compounds from the initial intein shuffling, 60 single derivatives, 22 double derivatives, and 15 triple derivatives. NMR data were obtained for 12 compounds, including the two native chaiyaphumines, five single derivatives, one double derivative, and four triple derivatives (**Supplementary Tables 9-12**).

### Mapping BGC engineering compatibility

After establishing TE similarity as a predictor of hybrid NRPS functionality, we asked whether this relationship could be used to organize known biosynthetic pathways into compatibility groups beyond the ChpAB system. Therefore, we extracted, aligned and clustered 752 TE-containing sequences from MIBiG^25^. To define BGC families, we used the experimentally defined 50% TE-identity threshold. This analysis generated 304 families, of which many were single member families. Based on this, we generated an interactive map to explore relationships among biosynthetic gene clusters based on their TE domains (**Fig. 5a, Supplementary Data 2**).

**Figure 5.**
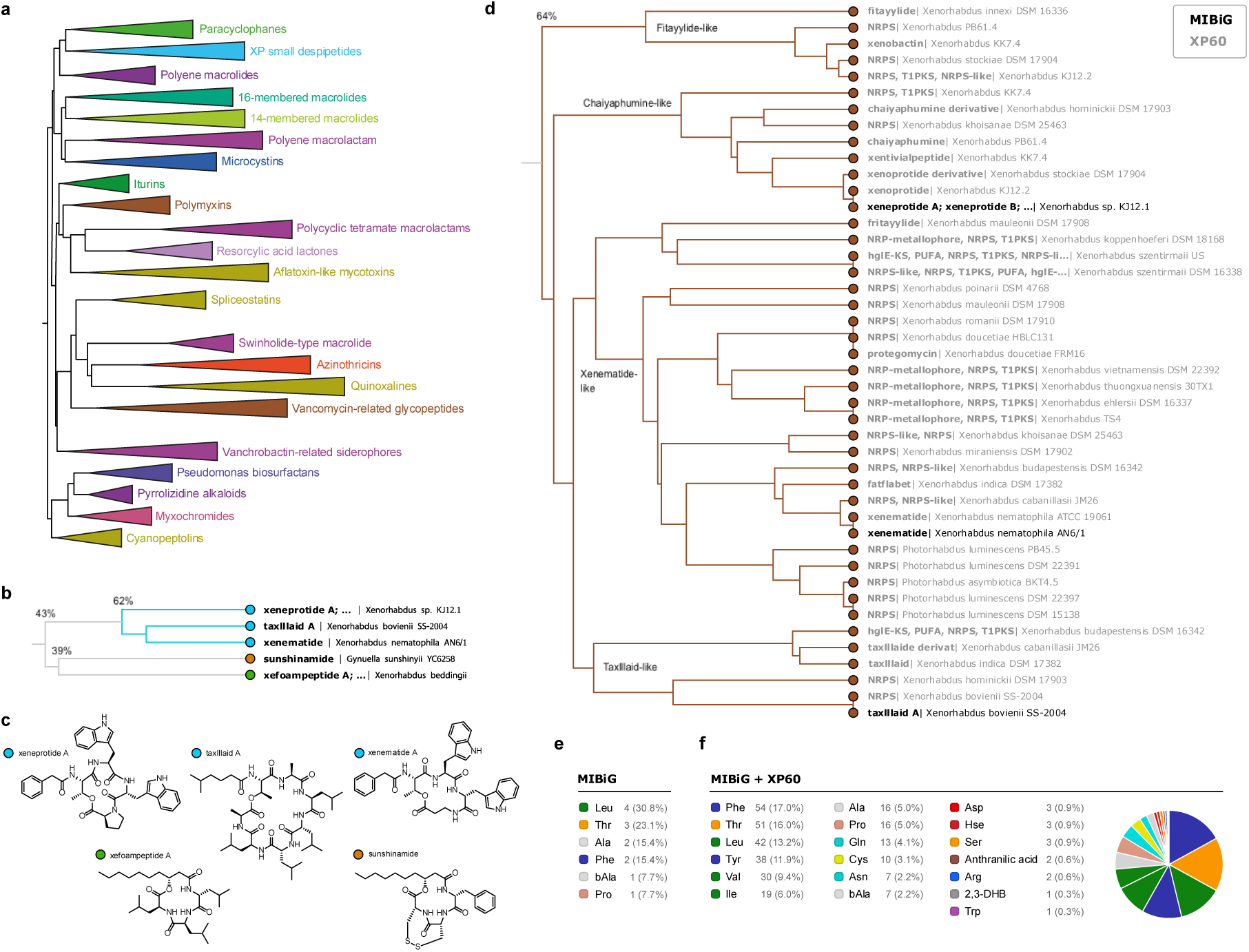
BGC compatibility map. (**a**) TE-domain based phylogenetic tree of NRPS-containing BGCs from the complete MIBiG database. BGCs sharing >50% TE-domain identity are grouped into putative compatibility groups. Relationships between all larger groups corresponding to known natural-product families are shown. (**b**) Expanded TE view of the group containing the XP NRPSs responsible for the production of the depsipeptides xeneprotide, taxlllaid, and xenematide, together with the neighboring sunshinamide and xefoampeptide producing NRPSs. Percentages indicate TE-domain sequence similarities at the respective branches. (**c**) Chemical structures of the five natural products encoded by the BGCs shown in b. (**d**) Expansion of the XP small-depsipeptide family after addition of all BGCs from 60 *Xenorhabdus* and *Photorhabdus* genomes (XP60). MIBiG entries are shown in black and XP60 entries in grey. The expanded compatibly family contained 44 BGCs and resolved into several related subfamilies, which we termed fitayylide-, chaiyaphumine-, xenematide-, and taxlllaid-like pathways. (**e, f**) Predicted A-domain substrate repertoires of the XP small-depsipeptide family in MIBiG alone (**e**) and after addition of XP60 BGCs (**f**). Numbers indicate the occurrence and relative frequency of each predicted A domain substrate specificity. The substrate repertoire increased from 6 specificities in MIBiG to 19 after addition of XP60. An interactive version of the complete MIBiG map is provided as Supplementary Data 2.

Several larger clusters clearly grouped BGCs belonging to well-described natural-product families, such as vancomycins, polymyxins, quinoxalines, 16- and 14-membered macrolides, microcystins, cyanopeptolins, and biosurfactants from *Pseudomonas*. This validated that TE similarity can resemble evolutionary relationships between biosynthetic assembly lines across entire databases (**Fig. 5a**).

We next examined the group containing the XP small depsipeptides used in our engineering platform. In the map generated only with MIBiG entries, this group only contained three BGCs, corresponding to taxlllaid-, xenematide-, and xeneprotide-related pathways. Although these entries defined a recognizable biosynthetic family, they would only provide a very limited module diversity for engineering, with A domains for only six different substrates (**Fig. 5e**). Interestingly, the map also revealed previously unrecognized evolutionary relationships between BGC families, with neighboring pathways such as those for xefoampeptides^26^ and sunshinamide^27^ highlighting opportunities for combinatorial engineering (**Fig. 5b**).

To determine whether genome mining could expand these putative compatibility groups, we added TE-containing BGCs from 60 *Xenorhabdus* and *Photorhabdus* genomes (XP60). This increased the whole dataset from 752 to 1,272 sequences, but the number of 50%-identity clusters increased only from 304 to 328. Thus, the 520 additional sequences generated only 24 new clusters, indicating that most XP60 BGCs expanded existing compatibility groups rather than forming new ones. The XP small-depsipeptide expanded particularly strongly, from three MIBiG entries to 44 BGCs after addition of XP60 with the encoded substrate repertoire increasing from six (**Fig. 5e**) to 19 (**Fig. 5f**).

At higher sequence identities, this group resolved into NRPS subfamilies producing fitayylide, chaiyaphumine, xenematide, and taxlllaid-like derivatives (**Fig. 5d**). Those relationships had previously only been partially revealed by metabolomics-based molecular networking^26^. Interestingly, the szentiamide NRPS was clustered with the xenotetrapeptide/GameXPeptide family rather than with the small-depsipeptide family as suggested by its chemical structure. This evolutionary relationship retrospectively explains the outcome of the initial shuffling experiment (**Supplementary Fig. 4**): while the ChpAB and XtrAB NRPS showed broad compatibility, all non-productive hybrids involved parts of the evolutionarily more distant SzeS. Thus, the compatibility pattern that initially remained unexplained becomes clear in light of evolution.

### mATChmaker makes TE-guided engineering accessible

To make this compatibility framework accessible for NRPS engineering, we developed mATChmaker, a web-based tool for phylogeny-guided donor-module selection, available at www.nrps-matchmaker.mpi-marburg.mpg.de. Users can upload a reference BGC that they wish to diversify and select candidate pathways from MIBiG, or a custom uploaded sequence collection. mATChmaker extracts the terminal TE region of the reference assembly line, identifies related BGCs, and ranks them according to TE sequence similarity. For each candidate pathway, it displays the available NRPS modules and their predicted substrate specificities, allowing users to filter for desired specificities. Additionally, functions are available to automatically annotate XU and XUT modules, as well as antiSMASH annotations. Thus, mATChmaker translates the experimentally derived TE similarity metric into a practical workflow for phylogeny-guided NRPS engineering.

## CONCLUSION

Recent advances in NRPS engineering have established exchange units as robust strategy for constructing hybrid assembly lines, but it has remained difficult to predict which donor modules will function in a hybrid assembly-line context. Here, we identify evolutionary relatedness between donor and recipient biosynthetic pathways as design principle for NRPS engineering. This extends evolution-guided engineering from identifying fusion points to predicting which biosynthetic pathways are likely to be compatible. These findings provide the basis for selecting NRPS donor modules using a simple and quantifiable metric rather than by trial and error.

TE-domain similarity provides a practical measure of this relationship. It serves as a marker of shared pathway history and of co-evolved constraints distributed across the assembly line. Accordingly, evolutionary relatedness strongly enriched for functional hybrids but did not predict functionality absolutely. The position-dependent epistasis observed in our experiments further shows that module compatibility remains context dependent, with increasing permissiveness toward downstream positions. Its molecular basis may involve preserved protein-protein interactions, substrate-processing preferences, or downstream catalytic constraints. The characteristic AA pools observed within related BGC families further suggest that pathway evolution constrains both enzyme compatibility and accessible chemical space as also observed previously^23^. Nevertheless, the 50% similarity threshold established here was derived from one NRPS family and will require validation across more diverse biosynthetic systems.

While our intein-Golden Gate platform provides the throughput for large-scale NRPS diversification, the BGC compatibility map defines the accessible engineering space, and mATChmaker translates these compatibility relationships into a practical workflow for donor selection. More broadly, similar principles may apply to polyketide synthases and other multidomain biosynthetic systems. Our work establishes a framework for designing NRPS enzymes that can readily synthesize desired peptide structures or explore chemical space that remains difficult to access by conventional synthesis.

## ACKNOWLEDGEMENTS

Part of this work was achieved in the 2025 iGEM project NRPieceS (https://2025.igem.wiki/marburg/) and we thank all supporters from Marburg University and the MPI for terrestrial Microbiology, especially Isabelle Bekeredjian-Ding, Adrian Bunzel, and Anke Becker for helpful discussions and scientific input. We thank Peter Grün, Kevin Hoffmann, Nicole Rössel, Elmar Meyer, Berthold Sämann, Viktoria George, Tabea Trampert for their excellent technical support.

## AUTHOR CONTRIBUTIONS

PG and CS conceptualized the study. PG, CS, SKl, and MF developed the methodology. YF, LH, YSa, JPS, VAK, FK, AB, ND, JG, R-EG, HCG, JI, LJ, JJ, PL, A-SR, KŞa, YSm, ES, and JW performed the experimental investigation as part of the 2025 iGEM project NRPieceS. YF, LH, YSa, VAK, and FK analysed and curated the experimental data. KSi performed compound purification, NMR measurements, and NMR data analysis. SKa performed the phylogenetic analysis. JPS developed the software and computational workflows. JH supervised bioactivity screening experiments. PG, CS, SKl, and MF supervised the study. YF, LH, and YSa contributed to project administration. PG prepared the visualizations with input from all authors. PG and CS wrote the original manuscript draft. PG, CS, SKa, LMV, GKAH, and HBB reviewed and edited the manuscript. LMV, GKAH, and HBB contributed to scientific discussion and interpretation of the results. LMV and HBB provided resources and funding. PG and HBB wrote the paper with input from all authors.

