## Supplementary material for "Phylogeny-guided framework for combinatorial natural product diversification": Materials and Methods, Supplementary Tables & Figures

Corresponding authors: Patrick Gonschorek (patrick.gonschorek@mpi-marburg.mpg.de), Helge B. Bode (helge.bode@mpi-marburg.mpg.de).

- **METHODS** ... 4
  - Cultivation of strains ... 4
  - Genomic DNA preparation ... 4
  - Polymerase chain reaction (PCR) ... 4
  - Gibson cloning of biosynthetic gene clusters ... 4
  - Golden Gate cloning of expression vectors ... 5
  - Donor selection ... 5
  - Preparation of chemically competent cells ... 6
  - Plasmid transformation ... 6
  - NRPS expression and NRP extraction ... 6
  - High-throughput transformation and expression of NRPS library ... 7
  - LC-MS/MS measurement ... 7
  - Automated generation of SMILES structures ... 8
  - Analysis of MS data ... 8
  - NRP purification and production titer determination ... 11
  - NMR ... 12
  - Phylogenetic analysis ... 12
  - Web Portal Development ... 13

**SUPPLEMENTARY TABLES** ... 15

Supplementary Table 1 | Strains used in this work. ... 15
Supplementary Table 2 | Donor and expression plasmid overview. ... 16
Supplementary Table 3 | Native NRPS expression plasmids generated in this work. ... 17
Supplementary Table 4 | Golden Gate acceptor plasmids generated in this work. ... 18
Supplementary Table 5 | NRPS donor plasmids generated in this work. ... 18
Supplementary Table 6 | Initiation expression plasmids generated in this work. ... 20
Supplementary Table 7 | Elongation expression plasmids generated in this work. ... 21
Supplementary Table 8 | Termination expression plasmids generated in this work. ... 23
Supplementary Table 9 | NRP products generated by intein-mediated shuffling ... 25
Supplementary Table 10 | Chaiyaphumine single-exchange derivatives ... 26
Supplementary Table 11 | Chaiyaphumine double-exchange derivatives. ... 29
Supplementary Table 12 | Chaiyaphumine triple-exchange derivatives ... 30

**SUPPLEMENTARY FIGURES** ... **31**

Supplementary Figure 1 | Two-level derivatization technology combining Golden Gate cloning with split inteins increases combinatorial power ... 31
Supplementary Figure 2 | Heterologous expression of native BGCs ... 32
Supplementary Figure 3 | Production titer determination ... 33
Supplementary Figure 4 | Intein-mediated shuffling ... 34
Supplementary Figure 5 | Intein-mediated shuffling chromatograms ... 35
Supplementary Figure 6 | Golden Gate overhangs ... 38
Supplementary Figure 7 | Scar controls ... 39
Supplementary Figure 8 | Source BGCs ... 40
Supplementary Figure 9 | T domain tree ... 43
Supplementary Figure 10 | C domain tree ... 44
Supplementary Figure 11 | A domain tree ... 45
Supplementary Figure 12 | TCA tridomain tree ... 46
Supplementary Figure 13 | TE domain tree. ... 47
Supplementary Figure 14 | Single-exchange NRPS. All corresponding chromatograms are shown in Supplementary Fig. 15. ... 48
Supplementary Figure 15 | Single-exchange NRPS chromatograms ... 50
Supplementary Figure 16 | Double-exchange NRPS ... 60
Supplementary Figure 17 | Double-exchange NRPS chromatograms ... 62
Supplementary Figure 18 | Triple-exchange NRPS ... 65

Supplementary Figure 19 | Triple-exchange NRPS chromatograms ................................... 66

**SUPPLEMENTARY REFERENCES**.............................................................................. 68

### METHODS

#### Cultivation of strains

*E. coli* DH10B::mtaA and the *Photorhabdus* and *Xenorhabdus* strains were cultivated in LB medium (5 g/L NaCl, 10 g/L tryptone, 5 g/L yeast extract and pH 7.5). Medium for cultures with plasmids was complemented with the respective antibiotics chloramphenicol (33 µg/mL in ethanol), gentamicin (10 µg/mL in $ddH_2O$), kanamycin (50 µg/mL in $ddH_2O$) and spectinomycin (100 µg/mL in $ddH_2O$). Overnight liquid cultures were mixed 1:1 (v/v) with glycerol (50% v/v) for cryopreservation at -80°C.

#### Genomic DNA preparation

For genomic DNA extractions from *Photorhabdus* and *Xenorhabdus* strains one colony was inoculated in 10 mL LB medium and grown for 24 h at 28°C and 200 rpm. For extraction the Monarch Genomic DNA Purification Kit (NEB) was utilized according to the manufacturer’s instructions.

#### Polymerase chain reaction (PCR)

For PCR amplification of DNA fragments and vector backbones, primers were designed with 30 bp overhangs and to remove BsaI sites from the sequences. The reaction was performed with Q5 High-Fidelity DNA Polymerase (NEB) and the following reaction mix: 32.5 µL nuclease-free water, 10 µL Q5 Reaction Buffer, 3 µL DMSO, 1 µL 10 mM dNTPs, 1 µL forward primer 10 µM, 1 µL reverse primer 10 µM, 1 µL (~ 20 ng/µL) template DNA, 0.5 µL Q5 High-Fidelity DNA Polymerase. The thermocycler was set to the following program: an initial denaturation at 98°C for 5 min, 30 cycles of the 3 steps denaturation at 98°C for 30 s, annealing at 65°C for 30 s and elongation at 72°C for 30 s per kb and a final elongation at 72°C for 5 min. In case plasmids were used as templates, they were digested with 1 µL DpnI at 37°C for 20 min. The resulting products were confirmed with 1% agarose gel electrophoresis with TAE buffer stained with MIDORI Green Advance (0.02 µL/L, NIPPON Genetics) and purified with the Monarch DNA Gel Extraction Kit (NEB).

#### Gibson cloning of biosynthetic gene clusters

The fragments for pIG001 (fPG040, fPG041), pIG002 (fPG040, fPG042) and pIG003 (fPG040, fPG043) were ordered as fragments from Twist bioscience. The plasmids pIG001 to pIG080 were constructed using Gibson assembly of fragments with 30 bp homologous overhangs. 20 fmol of backbones and 4 molar equivalents of the inserts with NEBuilder HiFi DNA

Assembly Master Mix (NEB) incubating at 50°C for 1 h were used in the reaction at 50°C for 1 h. Afterwards 1-2 µL were transformed into chemically competent *E. coli* DH10B::mtaA. Plasmids were extracted from overnight cultures using the Monarch plasmid miniprep kit (NEB) and validated by Sanger sequencing (Microsynth).

#### Golden Gate cloning of expression vectors

As there is no conserved motif at the $XUT^{I}$ position, we introduced Ala-Ser linker to standardize overhangs for Golden Gate cloning at the $XUT^{I}$ position. Using the third base of the Ala codon and Ser codon we screened candidate four-base overhangs for ligation fidelity[1]. Six highly compatible orthogonal overhangs were defined, of which the ‘A’ and ‘B’ combination was used for all constructs (**Supplementary Fig. 6**).

The plasmids pIG100 to pIG231 (**Supplementary Tables 6 - 8**) were assembled with Golden Gate cloning using 10 fmol of the acceptor and 20 fmol of the donor vector. For the reaction 2 µL of T4 DNA Ligase Buffer (NEB) and 1 µL of NEBridge Golden Gate Enzyme Mix (BsaI-HFv2) (NEB) were added and the total volume filled to 20 µL with water. For the thermocycler, the following protocol was used: 30 cycles of the 2 steps digestion at 37°C for 1 min and ligation at 16°C for 1 min and then enzyme inactivation at 60°C for 5 min. Subsequently 1 µL of the reaction mix was transformed into the chemically competent *E. coli* DH10B::mtaA and plated on 2% LB agar with the respective antibiotic. One white colony was inoculated overnight and the plasmids were extracted using the Monarch plasmid miniprep kit (NEB).

#### Donor selection

The terminal TE-domain sequence of the chaiyaphumine NRPS was used as the reference for donor selection across 60 *Xenorhabdus* and *Photorhabdus* genomes (XP60). The genomes were annotated using antiSMASH 8.0[2]. NRPS-containing BGCs were filtered for the presence of an A domain with the desired substrate specificity and then ranked by TE similarity. For each substrate specificity, we selected both an XUT module with an epimerizing C domain (E-$^{D}C_{L}$ or dual C/E) and one with a non-epimerizing $^{L}C_{L}$ domain.

When selecting XUT modules from source BGCs as donor module, each module had to meet the following criteria: (i) it was an elongation unit; (ii) it originated from an NRPS-only BGC or, if this was not possible, was flanked by NRPS domains to avoid NRPS-PKS incompatibilities; and (iii) it contained no BsaI sites required for our Golden Gate strategy.

#### Preparation of chemically competent cells

*E. coli* DH10B::mtaA colonies were grown in 5 mL LB medium overnight at 37°C. The overnight culture was diluted 1:100 in LB medium and incubated at 37°C until reaching an $OD_{600}$ of 0.5. Cells were cooled on ice, then centrifuged at 2500 rpm and 4°C for 10 min. The supernatant was removed and the cell pellet was resuspended in buffer 1 (glycerol (15% v/v), 2.94 g/L potassium acetate, 1.47 g/L $CaCl_2·2H_2O$, 12.1 g/L RbCl, 7.2 g/L $MnCl_2·H_2O$, pH 5.9). Cells were placed on ice for 90 min and centrifuged again at 2500 rpm and 4°C for 10 min. The supernatant was removed and the pellet was resuspended in buffer 2 (15% glycerol (v/v), 0.42 g/L MOPS, 0.24 g/L RbCl, 2.21 g/L $CaCl_2·2H_2O$, pH 7.0), before preparing aliquots for storage at −80°C.

#### Plasmid transformation

For transformation competent cells were thawed on ice and 0.5 µL of plasmid DNA (~100 ng) was added to the cells. The cells were incubated for 15 min on ice, heat shocked at 42°C for 45 s and then set on ice for another 3 min. Afterwards they were recovered in SOC medium (0.9 g/L glucose, 0.09 g/L KCl, 1.0 g/L $MgCl_2·6H_2O$, 1.23 g/L $MgSO_4·7H_2O$, 0.25 g/L NaCl, 10 g/L tryptone, 2.5 g/L yeast extract) for 1 h at 37°C and either plated on LB agar or inoculated in 5 mL of LB medium, each with the respective antibiotics.

#### NRPS expression and NRP extraction

100 µL of overnight culture was inoculated into 10 mL XPP3 medium (10 g/L glycerol, 20 mL/L M9 salt A, 20 mL/L M9 salt B, 20 g/L Proteose Peptone No. 3; M9 salt A: 350 g/L $K_2HPO_4$, 100 g/L $KH_2PO_4$; M9 salt B: 5 g/L $MgSO_4$, 50 g/L $(NH_4)2SO4$, 29.4 g/L sodium citrate) supplemented with 2 mL/L vitamins (6 mg/L biotin, 10 mg/L folic acid, 2.3 g/L nicotinic acid, 1.2 g/L pantothenic acid, 200 mg/L p-aminobenzoic acid, 12 g/L pyridoxine-HCl, 100 mg/L riboflavin, 1 g/L Thiamine-HCl, 20 mg/L vitamin B12) and 1 mL/L trace elements (10 mg/L $(NH_4)_6Mo_7O_{24}·4H_2O$, 10 mg/L $CuCl_2·2H_2O$, 10 mg/L $MnCl_2·4H_2O$, 10 mg/L $Na_2B_4O_7·10H_2O$, 200 mg/L $FeCl_3·6H_2O$, 40 mg/L $ZnCl_2$). Antibiotics were added at one third of the previous concentrations (11 µg/mL chloramphenicol, 17 µg/mL kanamycin, spectinomycin 33 µg/mL) and phenylacetic acid, beta-alanine and 2,4-Diaminobutyric acid (dissolved in DMSO) were supplemented at 100 µM final concentration if required by the NRPS. For induction 0.2% Arabinose (v/v) and for peptide binding 300 µL Amberlite XAD16N beads (20-60 mesh, Sigma Aldrich) were added per 10 mL culture.

Cultures were grown at 25°C for 72 h shaken at 200 rpm in 50 mL flasks. For peptide extraction, the medium was poured off and the XAD beads washed once with ddH2O.

Afterwards the beads were incubated with 10 mL of a 1:1 (v/v) solution of methanol and acetonitrile for 30 minutes at 200 rpm and 25°C. 1 mL of the extract was centrifuged at 13000 rpm for 20 minutes and 100 µL of the supernatant was measured on the HPLC-MS.

Extracts were analysed by HR-LC-MS for the expected peptide product, and detected compounds were quantified by extracted ion chromatogram (EIC) peak area and grouped into abundance classes.

#### High-throughput transformation and expression of NRPS library

For high-throughput library characterization, cultivation and extraction were executed with following modifications to the “NRPS expression and NRP extraction” method above.

40 µL of overnight culture were inoculated into 4 mL XPP3 medium with 2 mL/L vitamins and 1 mL/L trace elements in 24 deep well plates, 150 µL of Amberlite XAD16N beads and the antibiotics one third of the previous concentration (11 µg/mL chloramphenicol, 17 µg/mL kanamycin, spectinomycin 33 µg/mL) were added. Phenylacetic acid, beta-alanine and 2,4-Diaminobutyric acid (dissolved in DMSO) were supplemented at 100 µM final concentration if required by the NRPS. The plates were subsequently sealed with gas-permeable seals and the cultures were grown at 25°C for 72 h in a plate shaker (25 mm diameter) at 290 rpm. For extraction, the medium was removed with a liquid aspiration system and the beads washed once with $ddH_2O$. Then 4 mL of a 1:1 (v/v) solution of methanol and acetonitrile were added for 30 minutes in a plate shaker (25 mm) at 200 rpm and 25°C. Afterwards the plates were centrifuged at 4350 g for 20 min and 100 µL of the supernatant were transferred into 96 well plates for HPLC/MS measurement.

#### LC-MS/MS measurement

HPLC-MS analysis was conducted using an Agilent 1290 Infinity II UPLC system equipped with a Waters ACQUITY Premier BEH C18 column (186009453) coupled to a Bruker AmaZon Speed ESI-IT mass spectrometer. Samples (5 µL injection volume) were separated via a 16 min gradient from 5% to 95% acetonitrile (+0.1% formic acid) in water (+0.1% formic acid). Mass spectra were acquired in positive ionization mode (m/z 100–1200, cone voltage 4500 V), and data processing was performed with Bruker's DataAnalysis software.

For relative quantification of chaiyaphumine A and D production, biological triplicates of chaiyaphumine synthetase expressed from three plasmids with and without Golden Gate scars were analyzed. Peak areas were calculated from the extracted ion chromatogram (EIC) of chaiyaphumine A and D and compared between different scar insertions. All data are presented as mean ± SD (n = 3 biological replicates) and visualized in GraphPad Prism 10.

#### Automated generation of SMILES structures

NRP sequences, structures, and exact masses were generated using a custom Microsoft Excel VBA workflow provided in Supplementary Data 4. Each initiation, elongation, and termination plasmid was linked to its encoded amino-acid sequence and additional biosynthetic information in the “module_lookup_table” tab. Amino acids were represented by one-letter codes, with uppercase and lowercase letters denoting L- and D-configured residues, respectively, while non-canonical amino acids and terminal modifications were assigned specific identifiers. Because epimerization by an E or dual C/E domain acts on the amino acid incorporated by the preceding module, the stereochemistry of the C-terminal residue of an upstream unit was adjusted according to the annotation of the following plasmid. The sequences encoded by the three expression plasmids were then concatenated to obtain the predicted NRP sequence.

Predicted NRP sequences were converted into SMILES using the “AA_lookup_table” tab in Supplementary Data 4. Each residue or modification identifier was replaced by a predefined, stereochemically explicit SMILES fragment. Amino-acid fragments were defined from the N-terminal nitrogen to the carbonyl carbon, with the C-terminal hydroxy group omitted, allowing successive fragments to be directly concatenated to form the peptide backbone. Cyclization was encoded according to the termination unit: linear products were assigned no ring closure, head-to-tail cyclic peptides were generated by connecting the N- and C-termini, and depsipeptides were generated by connecting the C-terminus to the designated Ser or Thr side-chain hydroxy group. For the latter, the cyclization residue was specifically annotated in the sequence (e.g., “S1” or “T1”). Macrocyclization was represented in the generated SMILES using ring-closure index 3, which was reserved for the macrocycle and therefore did not interfere with ring indices already present within individual residue fragments.

For each generated SMILES, the molecular formula was derived by counting C, N, O, S, and P atoms and calculating the number of hydrogen atoms from atom counts, bond orders, ring closures, aromaticity, and formal charges. The neutral monoisotopic exact mass was calculated from the resulting elemental composition using the exact isotope masses of $^{1}H$, $^{12}C$, $^{14}N$, $^{16}O$, $^{31}P$, and $^{32}S$. During LC-MS analysis using the DataAnalysis script described below, the corresponding $[M+H]^+$ values were obtained by adding the proton mass (1.007276 Da) to the calculated exact masses and then used to generate extracted-ion chromatograms.

#### Analysis of MS data

MS data were analysed with the batch processing function of the DataAnalysis software (Bruker) using the following script together with an Excel sheet, providing names of analysis folders (.d folders) in column C (“sample name”) and target m/z values in columns K, S, and subsequent columns offset by 8. The used sheet is the same one as used for the automated generation of SMILES structures as described above and is provided as Supplementary Data 4. For low resolution measurements, the peak aera threshold ($x_1$) was set to 3’000’000 and the EIC width ($x_2$) was set to ±0.2. For high resolution measurement, the peak aera threshold ($x_1$) was set to 50’000 and the EIC width ($x_2$) was set to ±0.01. The path to the sheet has to be provided as “excelFilePath = …”. The script as to be applied to one analysis file first (Ctrl+F2), then saved as method (.m), which then can be applied to all files through the Compass Automation Engine (Tools > ProcessWithMethod).

```
Dim BPC
Dim EIC
Dim areaThreshold
areaThreshold = x_1
Dim EICwidth
EICwidth = X_2
Dim relAreaFracThreshold
relAreaFracThreshold = 50

' Define the Excel file path
Dim excelFilePath
excelFilePath = "C:\Users\ ... \Desktop\LC-MS_analysis_template.xlsm "

' Create an instance of Excel
Dim excelApp
Set excelApp = CreateObject("Excel.Application")
Dim workbook

' Open the Excel workbook
Set workbook = excelApp.Workbooks.Open(excelFilePath)

' Work only on sheet1 now
Dim sheet
Set sheet = workbook.Sheets(1)

' Search column C for the cell that matches the current dataset name
Dim cell
Dim foundCell
Set foundCell = Nothing

For Each cell In sheet.Range("C:C")
    If cell.Value = analysis.name Then
        Set foundCell = cell
        Exit For
    End If
Next

' Check if the matching cell was found
If Not foundCell Is Nothing Then
    Set BPC = CreateObject("DataAnalysis.BPCChromatogramDefinition")
    Set EIC = CreateObject("DataAnalysis.EICChromatogramDefinition")

    ' Set the colors for the chromatograms
```

```vb
    BPC.Color = RGB(144, 144, 144) ' grey
    EIC.Color = RGB(200, 0, 60)    ' red

    ' Add the TIC chromatogram (BPC) without integrating
    Analysis.Chromatograms.Clear
    Analysis.Chromatograms.AddChromatogram BPC

    ' Check for target masses in columns K, then every 8th column
    Dim targetMass
    Dim col
    Dim count
    For col = 11 To sheet.UsedRange.Columns.Count Step 8
        targetMass = sheet.Cells(foundCell.Row, col).Value
        If Not IsEmpty(targetMass) Then
            count = count + 1
            Set EIC = CreateObject("DataAnalysis.EICChromatogramDefinition")
            EIC.Range = targetMass + 1.007276
            EIC.Color = RGB(200 - (count * 25), 0, 60)
            EIC.widthleft = EICwidth
            EIC.widthright = EICwidth
            EIC.BackgroundType = daSpectral
            Analysis.Chromatograms.AddChromatogram EIC
            Analysis.Chromatograms(count + 1).AddRangeSelection 1.0, 15.0, 0, 0
            Analysis.Chromatograms(count + 1).IntegrateOnly

            Dim compoundFound
            compoundFound = False

            ' Determine output columns for RT + Area
            Dim rtCol, areaCol
            rtCol = col + 2   ' retention time
            areaCol = col + 3 ' peak area

            For num = 1 To Analysis.Compounds.Count
                ' Check thresholds
                If Analysis.Compounds(num).Area > areaThreshold _
                   And InStr(Analysis.Compounds(num).Chromatogram, "EIC") > 0 _
                   And Analysis.Compounds(num).RelativeAreaFraction >
relAreaFracThreshold Then

                    ' Write values into sheet1, same row as dataset
                    sheet.Cells(foundCell.Row, rtCol).Value =
Analysis.Compounds(num).RetentionTime / 60
                    sheet.Cells(foundCell.Row, areaCol).Value =
Analysis.Compounds(num).Area

                    compoundFound = True
                End If
            Next

            ' Color the mass cell green/red depending on detection
            If compoundFound Then
                sheet.Cells(foundCell.Row, col).Interior.Color = RGB(0, 255, 0) '
Green
            Else
                sheet.Cells(foundCell.Row, col).Interior.Color = RGB(255, 0, 0) '
Red
            End If
```

```
            Analysis.Compounds.Clear ' clear compound list
        End If
    Next
Else
    MsgBox "No matching dataset name found in column C."
    workbook.Close False
    excelApp.Quit
    Set workbook = Nothing
    Set excelApp = Nothing
    WScript.Quit
End If

' Close the workbook and quit Excel
workbook.Close True ' Save changes
excelApp.Quit

' Release Excel object references
Set workbook = Nothing
Set excelApp = Nothing

' Save data
analysis.Save

' Close script window
form.Close
```

#### NRP purification and production titer determination

For peptide purification, cultivation and extraction were executed with following modifications to the “NRPS expression and NRP extraction” method above.

10 mL of overnight culture was inoculated into 1 L XPP3 medium supplemented with 2 mL/L vitamins and 1 mL/L trace elements. Antibiotics were added at one third of the previous concentrations (11 µg/mL chloramphenicol, 17 µg/mL kanamycin, spectinomycin 33 µg/mL) and phenylacetic acid and beta-alanine (dissolved in DMSO) were supplemented at 100 µM final concentration if required by the NRPS. For induction 0.2% Arabinose (v/v) and for peptide binding 20 mL Amberlite XAD16N beads (20-60 mesh, Sigma Aldrich) were added.

Cultures were grown at 25°C for 72 h shaken at 200 rpm in 5 L flasks. For peptide extraction, the medium was decanted while collecting the XAD beads with a 200 µm strainers (pluriSelect Life Science, 43-76200-50), then the beads were washed with ddH2O. Afterwards the beads were incubated with 400 mL of a 1:1 (v/v) solution of methanol and acetonitrile for 1 h in a beaker with a magnetic stirrer and afterwards the extract transferred into a 2 L round bottom flask. This step was repeated twice to reach 1.2 L of extract. The methanol/acetonitrile was evaporated with a rotary evaporator at 175 mbar, 120 rpm, 40°C heat bath. Afterwards the sample was flash frozen in liquid nitrogen and lyophilized. For HPLC loading the sample was redissolved in 2 mL DMSO and loaded onto a Agilent 1290 Infinity II Autoscale Preparative

LC System with a ZORBAX Eclipse XDB-C18, PrepHT column (AG-977250-102, Agilent). Samples (600 µL injection volume) were separated via a 30 min gradient from 40% to 60% acetonitrile (+0.1% formic acid) in water (+0.1% formic acid) with a flow rate of 20 mL/min and the expected elution concentration collected. Subsequently the samples were lyophilized and weighed. For production titer determination of the NRP a standard curve was created from the purified compound and the peak area of the EIC from a production culture used to calculate the yield.

#### NMR

The NRP structure was confirmed via NMR of the purified compound obtained as explained above. Subsequently to the lyophilization after the HPLC the peptide was redissolved in 550 µL deuterated DMSO and sonicated to ensure complete dissolution. Of this solution $^{1}H$ and $^{13}C$ spectra were measured and analyzed using correlation spectroscopy (COSY), Heteronuclear Single Quantum Coherence NMR-spectroscopy (HSQC) and Heteronuclear Multiple Bond Correlation NMR-spectroscopy (HMBC).

#### Phylogenetic analysis

Experimentally characterized nonribosomal peptide synthetase (NRPS) biosynthetic gene clusters (BGCs) were obtained from the MIBiG database, version 4.0 (15 November 2024 release), which served as the reference dataset throughout this analysis. Additionally 60 XP genomes were analysed (Supplementary Table 1).

All input BGCs and genomes were annotated with antiSMASH 8.0 using default parameters[2], with the --genefinding-tool none flag set to preserve existing gene annotations and the --pfam2go flag enabled to obtain Pfam-to-Gene Ontology mappings used in downstream T-TE comparisons. NRPS BGCs were extracted from the resulting antiSMASH output, and A domain coordinates were parsed from the annotated GenBank (.gbk) files using BioPython v1.88[3].

Substrate specificity of the extracted A domain sequences was predicted using PARAS v2.0.0[4], obtained from https://github.com/BTheDragonMaster/parasect. Predictions were generated using the full 34-substrate model, and the top three substrate calls per A-domain were retained and appended as qualifier fields to the corresponding aSDomain features in the annotated GenBank files.

Terminal thioesterase-associated (T-TE) di-domains were identified by scanning the annotated GenBank files for coding sequences (CDS) containing a peptidyl carrier protein (PCP) domain immediately followed by a thioesterase (TE) domain, with Pfam accession-based domain pairs prioritized over aSDomain-based thioesterase calls where both were available. For each hit, the amino-acid sequence spanning from the start of the TE domain to the end of the CDS was extracted using BioPython. The extracted T-TE sequences, together with their corresponding per-A-domain top substrate predictions, were collated into a CSV file with the following fields: TTE sequence, file name, file locus, region ID (the antiSMASH protocluster from which the sequence was extracted), monomer pairings within the region, CDS locus tag, and TTE sequence length.

The MIBiG v4.0 subset filtered to NRPS BGCs was processed through the identical pipeline (antiSMASH annotation, T-TE extraction, and PARAS prediction) to generate the reference corpus for downstream multiple sequence alignment and phylogenetic analysis. This yielded 743 unique T-TE sequences from the MIBiG dataset.

Multiple sequence alignment (MSA) of the combined query and reference T-TE sequences was performed with Clustal Omega[5] using default parameters. Alignments were manually inspected and trimmed in Geneious Prime 2026 to remove poorly aligned regions and subsequently re-aligned with Clustal Omega. As T domains did not aligning for all BGCs, T domains were also removed during trimming. The final trimmed alignments are provided as Supplementary Data 3.

SMILES strings and bioactivity information for all natural product were mined from PubChem.

#### Web Portal Development

The web-based graphical user interface was implemented as a single-page application (SPA) using React v18.3.1, bootstrapped with Create React App (react-scripts v5.0.1). UI components were styled using Material-UI (MUI) v6.5.0, built on Emotion for CSS-in-JS. Interactive results tables were rendered using MUI X Data Grid v7, charts and plots were rendered client-side with Recharts v3.6.0, and chemical structures encoded as SMILES strings were rendered client-side using SMILES Drawer v2.1.7[6]. Bot and abuse protection on submission forms was implemented via Cloudflare Turnstile.

The REST API was built with Python Flask v3.1.3, served by Gunicorn v23.0.0 as the WSGI server, running under Python 3.9. The backend orchestrates HMMER v3 and v2[7], MUSCLE v3.8.1551[8], Clustal Omega[5], antiSMASH v7.1.0[9], and PARAS/PARASECT[4] as subprocesses and library calls within a single conda/mamba environment (channels: conda-forge, bioconda). Reference and query metadata are stored in a local SQLite database (mibig_nrps.db), generated from a curated MIBiG-derived GenBank corpus at first startup, which is exposed through a read-only, SELECT-only SQL query interface for ad-hoc exploration of clusters, CDS, domains, and T–TE sequences. Job submissions are handled asynchronously: each is dispatched to a background thread, tracked by a unique job identifier, and polled via a dedicated retrieval endpoint, with results automatically expired after 7 days by a scheduled cleanup task (APScheduler).

The frontend and backend were packaged as separate Docker containers, a multi-stage Node.js v20 build serving the compiled SPA via nginx:stable-alpine, and a condaforge/mambaforge-based image for the backend, orchestrated via Docker Compose. The application was deployed on a virtual machine hosted on the GWDG (Gesellschaft für wissenschaftliche Datenverarbeitung Göttingen) OpenStack cloud platform. An internal nginx instance within the client container serves the compiled React SPA and reverse-proxies /api/ requests to the Flask backend over the Docker bridge network; public access is additionally provided by a host-level nginx v1.18.0 acting as the externally facing reverse proxy, terminating TLS with a certificate issued by the GÉANT TLS RSA CA via MPI Marburg IT. The service is accessible at https://nrps-matchmaker.mpi-marburg.mpg.de/..

The web portal supports submission of protein sequences (FASTA) or nucleotide GenBank files for antiSMASH annotation, A-domain identification, and PARAS substrate prediction; extraction and PARAS-based prediction of T–TE di-domains from user-supplied sequences; similarity searching of query sequences against the curated reference T–TE database, with hits scored by best pairwise Clustal Omega alignment and grouped by reference protocluster; motif-based classification of condensation-domain subtype (Xu/Xu′) from GenBank annotations using curated regular-expression signature motifs; ad-hoc SQL querying and CSV/TSV export of the curated MIBiG-derived reference database, subject to read-only (SELECT/WITH-only), rate-, and time-limited access; community-driven substrate-annotation submission, whereby users may check a candidate SMILES string, substrate name, protein name, or domain name against the existing PARAS training dataset and submit new experimentally supported annotations, which are filed as GitHub issues for curator review prior to inclusion in the training data; and per-hit download of annotated GenBank files, individually or as a batch ZIP archive, together with CSV export of results tables.

### SUPPLEMENTARY TABLES

**Supplementary Table 1 | Strains used in this work.**

| Strain | Genotype / strain designation | Reference |
| --- | --- | --- |
| *E. coli* DH10B | F_mcrA (mrr-hsdRMS-mcrBC), 80lacZΔ, M15, ΔlacX74 recA1 endA1 araD 139Δ(ara, leu)7697 galU galK λ rpsL (Strr) nupG / - | [10] |
| *E. coli* DH10B::mtaA | DH10B with mtaA from *Stigmatella aurantiaca* Δ entD | [11] |
| *Photorhabdus kayaii* | DSM 15194 | |
| *Photorhabdus laumondii* | TT01, DSM 15139 | |
| *Photorhabdus luminescens* | IT4.1 | |
| Photorhabdus temperata | K122 | |
| *Photorhabdus thracensis* | DSM 15199 | |
| *Xenorhabdus beddingii* | DSM 4764 | |
| *Xenorhabdus cabanillasii* | JM26 | |
| *Xenorhabdus hominickii* | DSM 17903 | |
| *Xenorhabdus innexi* | DSM 16336 | |
| *Xenorhabdus khoisanae* | DSM 25463 | |
| *Xenorhabdus mauleonii* | DSM 17908 | |
| *Xenorhabdus miraniensis* | DSM 17902 | |
| *Xenorhabdus nematophila* | ATCC 19061 | |
| *Xenorhabdus romanii* | DSM 17910 | |
| *Xenorhabdus sp.* | KJ12.1 | |
| *Xenorhabdus sp.* | KK7.4 | |
| *Xenorhabdus sp.* | PB61.4 | |
| Xenorhabdus stockiae | DSM 17904 | |
| Xenorhabdus szentirmaii | DSM 16338 | |

**Supplementary Table 2 | Donor and expression plasmid overview.** Additional information on the donor modules and their sequence similarities is provided in Supplementary Data 1.

| Donor plasmid | Module architecture | | Expression plasmids | | | Strain | Natural product |
|---|---|---|---|---|---|---|---|
| | **C dom** | **A dom** | **XUT2** | **XUT3** | **XUT4** | | |
| **pIG037** | E-DCL | Ala | pIG100 | pIG144 | pIG188 | *Xenorhabdus* PB61.4 | Chaiyaphumine |
| **pIG038** | LCL | Ala | pIG101 | pIG145 | pIG189 | *X. khoisanae* DSM 25463 | Xenoamicin |
| **pIG039** | Dual CE | Arg | pIG102 | pIG146 | pIG190 | *X. cabanillasii* JM26 | Bicornitin derivative |
| **pIG040** | LCL | | pIG103 | pIG147 | pIG191 | *X. cabanillasii* JM26 | Bicornitin derivative |
| **pIG041** | E-DCL | Asn | pIG104 | pIG148 | pIG192 | *X. cabanillasii* JM26 | Fabclavine |
| **pIG042** | LCL | | pIG105 | pIG149 | pIG193 | *X. innexi* DSM 16336 | Fabclavine |
| **pIG043** | LCL | Asp | pIG106 | pIG150 | pIG194 | *X. khoisanae* DSM 25463 | Unknown |
| **pIG044** | E-DCL | bAla | pIG107 | pIG151 | pIG195 | *X. nematophila* ATCC 19061 | Xenematide |
| **pIG045** | LCL | | pIG108 | pIG152 | pIG196 | *X. innexi* DSM 16336 | Fitayylide |
| **pIG046** | Dual CE | Dab | pIG109 | pIG153 | pIG197 | *P. kayaii* DSM 15194 | Unknown |
| **pIG047** | E-DCL | Arg | pIG110 | pIG154 | pIG198 | *X. mauleonii* DSM 17908 | Fritayylide |
| **pIG048** | LCL | Gln | pIG111 | pIG155 | pIG199 | *X. romanii* DSM 17910 | Unknown |
| **pIG049** | Dual CE | Glu | pIG112 | pIG156 | pIG200 | *P. thracensis* DSM 15199 | Intraszentin / Xenolindicin |
| **pIG050** | LCL | | pIG113 | pIG157 | pIG201 | *X. beddingii* DSM 4764 | Unknown |
| **pIG051** | Dual CE | Gly | pIG114 | pIG158 | pIG202 | *X. szentirmaii* DSM 16338 | Intraszentin / Xenolindicin |
| **pIG053** | Dual CE | His | pIG116 | pIG160 | pIG204 | *X. miraniensis* DSM 17902 | Intraszentin / Xenolindicin |
| **pIG055** | E-DCL | Ile | pIG118 | pIG162 | pIG206 | *Xenorhabdus* KK7.4 | Xenobactin |
| **pIG056** | LCL | | pIG119 | pIG163 | pIG207 | *Xenorhabdus* KK7.4 | Unknown |
| **pIG057** | E-DCL | Leu | pIG120 | pIG164 | pIG208 | *X. cabanillasii* JM26 | Taxlllaide derivative |
| **pIG059** | Dual CE | Lys | pIG122 | pIG166 | pIG210 | *P. luminescens* IT4.1 | Unknown |
| **pIG060** | Dual CE | | pIG123 | pIG167 | pIG211 | *X. hominickii* DSM 17903 | PAX peptide |
| **pIG061** | LCL | | pIG124 | pIG168 | pIG212 | *X. mauleonii* DSM 17908 | PAX peptide |
| **pIG062** | E-DCL | Phe | pIG125 | pIG169 | pIG213 | *X. mauleonii* DSM 17908 | Unknown |
| **pIG063** | LCL | | pIG126 | pIG170 | pIG214 | *Xenorhabdus* PB61.4 | Chaiyaphumine |
| **pIG064** | LCL | | pIG127 | pIG171 | pIG215 | *P. laumondii* TT01 DSM 15139 | GameXPeptide |
| **pIG066** | E-DCL | Pro | pIG129 | pIG173 | pIG217 | *Xenorhabdus* PB61.4 | Chaiyaphumine |

| | | | | | | | |
|---|---|---|---|---|---|---|---|
| **pIG067** | LCL | | pIG130 | pIG174 | pIG218 | *X. nematophila* ATCC 19061 | Xenoamicin |
| **pIG068** | E-DCL | Ser | pIG131 | pIG175 | pIG219 | *Xenorhabdus* KK7.4 | Unknown |
| **pIG070** | E-DCL | Thr | pIG133 | pIG177 | pIG221 | *P. temperata* K122 | Unknown |
| **pIG071** | LCL | | pIG134 | pIG178 | pIG222 | *Xenorhabdus* KK7.4 | Xenobactin |
| **pIG073** | LCL | Trp | pIG136 | pIG180 | pIG224 | *X. hominickii* DSM 17903 | Chaiyaphumine derivative |
| **pIG074** | LCL | | pIG137 | pIG181 | pIG225 | *Xenorhabdus* KJ12.1 | Xenoprotide |
| **pIG076** | E-DCL | Tyr | pIG139 | pIG183 | pIG227 | *X. innexi* DSM 16336 | Fitayylide |
| **pIG077** | LCL | | pIG140 | pIG184 | pIG228 | *X. stockiae* DSM 17904 | Xenoprotide derivative |
| **pIG079** | E-DCL | Val | pIG142 | pIG186 | pIG230 | *X. hominickii* DSM 17903 | Chaiyaphumine derivative |
| **pIG080** | LCL | | pIG143 | pIG187 | pIG231 | *Xenorhabdus* KK7.4 | Xentrivalpeptide |

**Supplementary Table 3 | Native NRPS expression plasmids generated in this work.** Plasmids encoding the native initiation, elongation, and termination units of the chaiyaphumine, szentiamide, and xentrivalpeptide NRPSs. Additional plasmid and cloning information is provided in Supplementary Data 1.

| Plasmid | NRPS | Part | Encoded XUTs | Res. | Ori | Promoter | iGEM Registry ID | Reference |
|---|---|---|---|---|---|---|---|---|
| **pIG001** | pACYC_SEVA empty backbone | Initiation | - | Cm | p15A | araBAD | - | This work |
| **pIG002** | pCOLA_SEVA empty backbone | Elongation | - | Kan | ColA | araBAD | - | This work |
| **pIG003** | pCDF_SEVA empty backbone | Termination | - | Spec | ColDF13 | araBAD | - | This work |
| **pIG016** | ChaiyaphumineS | Initiation | XUT1-2 | Cm | p15A | araBAD | BBa_25KICM3F | This work |
| **pIG017** | ChaiyaphumineS | Elongation | XUT3 | Kan | ColA | araBAD | BBa_257KLRC3 | This work |
| **pIG018** | ChaiyaphumineS | Termination | XUT4-5 | Spec | ColDF13 | araBAD | BBa_25G3Z1O2 | This work |
| **pIG019** | SzentiamideS | Initiation | XUT1-3 | Cm | p15A | araBAD | BBa_258Q239A | This work |
| **pIG020** | SzentiamideS | Elongation | XUT4 | Kan | ColA | araBAD | BBa_25YZIK5X | This work |
| **pIG021** | SzentiamideS | Termination | XUT5-6 | Spec | ColDF13 | araBAD | BBa_25GQWRHJ | This work |
| **pIG022** | XentrivalpeptideS | Initiation | XUT1-3 | Cm | p15A | araBAD | BBa_25IKQCY4 | This work |
| **pIG023** | XentrivalpeptideS | Elongation | XUT4-5 | Kan | ColA | araBAD | BBa_25JFZRUO | This work |
| **pIG024** | XentrivalpeptideS | Termination | XUT6-7 | Spec | ColDF13 | araBAD | BBa_25ZTUS5R | This work |

**Supplementary Table 4 | Golden Gate acceptor plasmids generated in this work.** Plasmids contain an mCherry dropout cassette for insertion of XUT donor modules by Golden Gate assembly. Additional plasmid and cloning information is provided in Supplementary Data 1.

| Plasmid | NRPS | Part | Exchanged XUT | Inserted Module | Parent plasmid | Res. | Ori | Promoter | iGEM Registry ID | Reference |
|---|---|---|---|---|---|---|---|---|---|---|
| **pIG028** | ChaiyaphumineS | Initiation | XUT2 | mCherry | pIG016 | Cm | p15A | araBAD | BBa_2563YNE3 | This work |
| **pIG029** | Universal | Elongation | XUT3 | mCherry | pIG017 | Kan | ColA | araBAD | BBa_25VGJB39 | This work |
| **pIG030** | ChaiyaphumineS | Termination | XUT4 | mCherry | pIG018 | Spec | ColDF13 | araBAD | BBa_25GUYZYZ | This work |
| **pIG031** | SzentiamideS | Initiation | XUT3 | mCherry | pIG019 | Cm | p15A | araBAD | BBa_25VR9LRX | This work |
| **pIG032** | SzentiamideS | Termination | XUT5 | mCherry | pIG021 | Spec | ColDF13 | araBAD | BBa_25FDLCK3 | This work |
| **pIG033** | XentrivalpeptideS | Initiation | XUT3 | mCherry | pIG022 | Cm | p15A | araBAD | BBa_2564YS7S | This work |
| **pIG034** | XentrivalpeptideS | Elongation 1 | XUT4 | mCherry | pIG023 | Kan | ColA | araBAD | BBa_25LICFW3 | This work |
| **pIG035** | XentrivalpeptideS | Elongation 2 | XUT5 | mCherry | pIG023 | Kan | ColA | araBAD | BBa_25G6W0D7 | This work |
| **pIG036** | XentrivalpeptideS | Termination | XUT6 | mCherry | pIG024 | Spec | ColDF13 | araBAD | BBa_25927OXA | This work |

**Supplementary Table 5 | NRPS donor plasmids generated in this work.** Additional plasmid and cloning information is provided in Supplementary Data 1.

| Plasmid | Source BGC | Part | Used XUT | Module Architecture | Res. | Ori. | Promoter | iGEM Registry ID | Reference |
|---|---|---|---|---|---|---|---|---|---|
| **pIG037** | Chaiyaphumine | Elongation | XUT3 | E-DCL-Ala | Gent | ColE1 | - | - | This work |
| **pIG038** | Xenoamicin | Elongation | XUT2 | LCL-Ala | Gent | ColE1 | - | BBa_25GRKS3J | This work |
| **pIG039** | Bicornutin derivative | Elongation | XUT6 | CE-Arg | Gent | ColE1 | - | BBa_2546K4QE | This work |
| **pIG040** | Bicornutin derivative | Elongation | XUT3 | LCL-Arg | Gent | ColE1 | - | BBa_25I5QU6P | This work |
| **pIG041** | Fabclavine | Elongation | XUT4 | E-DCL-Asn | Gent | ColE1 | - | BBa_253F5MN6 | This work |
| **pIG042** | Fabclavine | Elongation | XUT3 | LCL-Asn | Gent | ColE1 | - | BBa_25W6NAAK | This work |
| **pIG043** | Unknown | Elongation | XUT6 | LCL-Asp | Gent | ColE1 | - | BBa_25CZ42LP | This work |
| **pIG044** | Xenematide | Elongation | XUT4 | E-DCL-bAla | Gent | ColE1 | - | BBa_25ODH20W | This work |
| **pIG045** | Fitayylide | Elongation | XUT3 | LCL-bAla | Gent | ColE1 | - | BBa_25C8C5FV | This work |
| **pIG046** | Unknown | Elongation | XUT3 | CE-Dab | Gent | ColE1 | - | BBa_255Z007P | This work |
| **pIG047** | Fritayylide | Elongation | XUT6 | E-DCL-Arg | Gent | ColE1 | - | BBa_25JQ5Y0E | This work |
| **pIG048** | Unknown | Elongation | XUT4 | LCL-Gln | Gent | ColE1 | - | BBa_25DUZZVM | This work |
| **pIG049** | Intraszentin / Xenolindicin | Elongation | XUT5 | CE-Glu | Gent | ColE1 | - | BBa_25L885HE | This work |

| | | | | | | | | | |
|---|---|---|---|---|---|---|---|---|---|
| **pIG050** | Unknown | Elongation | XUT2 | LCL-Glu | Gent | ColE1 | - | BBa_25498JTE | This work |
| **pIG051** | Intraszentin / Xenolindicin | Elongation | XUT8 | CE-Gly | Gent | ColE1 | - | BBa_25631CKS | This work |
| **pIG053** | Intraszentin / Xenolindicin | Elongation | XUT13 | CE-His | Gent | ColE1 | - | BBa_25A33AG4 | This work |
| **pIG055** | Xenobactin | Elongation | XUT5 | E-DCL-Ile | Gent | ColE1 | - | BBa_25RUHHBG | This work |
| **pIG056** | Unknown | Elongation | XUT6 | LCL-Ile | Gent | ColE1 | - | BBa_25SPBXEH | This work |
| **pIG057** | Taxlllaide derivative | Elongation | XUT6 | E-DCL-Leu | Gent | ColE1 | - | BBa_25L2LT9Z | This work |
| **pIG059** | Unknown | Elongation | XUT3 | CE-Lys | Gent | ColE1 | - | BBa_25QM73MD | This work |
| **pIG060** | PAX peptide | Elongation | XUT6 | CE-Lys | Gent | ColE1 | - | BBa_257L92YL | This work |
| **pIG061** | PAX peptide | Elongation | XUT3 | LCL-Lys | Gent | ColE1 | - | BBa_25E3QF9W | This work |
| **pIG062** | Unknown | Elongation | XUT3 | E-DCL-Phe | Gent | ColE1 | - | BBa_25B6CBPG | This work |
| **pIG063** | Chaiyaphumine | Elongation | XUT2 | LCL-Phe | Gent | ColE1 | - | BBa_25JVF1RU | This work |
| **pIG064** | GameXPeptide | Elongation | XUT3 | LCL-Phe | Gent | ColE1 | - | BBa_25P50E3H | This work |
| **pIG066** | Chaiyaphumine | Elongation | XUT4 | E-DCL-Pro | Gent | ColE1 | - | BBa_256QSWQN | This work |
| **pIG067** | Xenoamicin | Elongation | XUT11 | LCL-Pro | Gent | ColE1 | - | BBa_2544KP0W | This work |
| **pIG068** | Unknown | Elongation | XUT2 | E-DCL-Ser | Gent | ColE1 | - | BBa_25NMTD8Y | This work |
| **pIG070** | Unknown | Elongation | XUT4 | E-DCL-Thr | Gent | ColE1 | - | BBa_25E7OHKD | This work |
| **pIG071** | Xenobactin | Elongation | XUT3 | LCL-Thr | Gent | ColE1 | - | BBa_255BCE4G | This work |
| **pIG073** | Chaiyaphumine derivative | Elongation | XUT5 | LCL-Trp | Gent | ColE1 | - | BBa_25SPZFCP | This work |
| **pIG074** | Xenoprotide | Elongation | XUT3 | LCL-Trp | Gent | ColE1 | - | BBa_25055HQG | This work |
| **pIG076** | Fitayylide | Elongation | XUT5 | E-DCL-Tyr | Gent | ColE1 | - | BBa_25APRBKS | This work |
| **pIG077** | Xenoprotide derivative | Elongation | XUT3 | LCL-Tyr | Gent | ColE1 | - | BBa_25KE336Y | This work |
| **pIG079** | Chaiyaphumine derivative | Elongation | XUT3 | E-DCL-Val | Gent | ColE1 | - | BBa_25F2MQ35 | This work |
| **pIG080** | Xentrivalpeptide | Elongation | XUT6 | LCL-Val | Gent | ColE1 | - | BBa_25X9PUZ6 | This work |

**Supplementary Table 6 | Initiation expression plasmids generated in this work.** Additional plasmid and cloning information is provided in Supplementary Data 1.

| Plasmid | NRPS | Part | Exchanged XUT | Inserted Module | Res. | Ori. | Promoter | iGEM Registry ID | Reference |
| --- | --- | --- | --- | --- | --- | --- | --- | --- | --- |
| **pIG100** | ChaiyaphumineS | Initiation | XUT2 | E-DCL-Ala | Cm | p15A | araBAD | - | This work |
| **pIG101** | ChaiyaphumineS | Initiation | XUT2 | LCL-Ala | Cm | p15A | araBAD | BBa_25O5HCVX | This work |
| **pIG102** | ChaiyaphumineS | Initiation | XUT2 | CE-Arg | Cm | p15A | araBAD | BBa_251SWGLU | This work |
| **pIG103** | ChaiyaphumineS | Initiation | XUT2 | LCL-Arg | Cm | p15A | araBAD | BBa_2585O7JE | This work |
| **pIG104** | ChaiyaphumineS | Initiation | XUT2 | E-DCL-Asn | Cm | p15A | araBAD | BBa_25M17972 | This work |
| **pIG105** | ChaiyaphumineS | Initiation | XUT2 | LCL-Asn | Cm | p15A | araBAD | BBa_25ZGNUI4 | This work |
| **pIG106** | ChaiyaphumineS | Initiation | XUT2 | LCL-Asp | Cm | p15A | araBAD | BBa_25HPRG5E | This work |
| **pIG107** | ChaiyaphumineS | Initiation | XUT2 | E-DCL-bAla | Cm | p15A | araBAD | BBa_25HSSATK | This work |
| **pIG108** | ChaiyaphumineS | Initiation | XUT2 | LCL-bAla | Cm | p15A | araBAD | BBa_252ZQMN6 | This work |
| **pIG109** | ChaiyaphumineS | Initiation | XUT2 | CE-Dab | Cm | p15A | araBAD | BBa_25B9NJO8 | This work |
| **pIG110** | ChaiyaphumineS | Initiation | XUT2 | E-DCL-Arg | Cm | p15A | araBAD | BBa_25696F6U | This work |
| **pIG111** | ChaiyaphumineS | Initiation | XUT2 | LCL-Gln | Cm | p15A | araBAD | BBa_25J3CYXN | This work |
| **pIG112** | ChaiyaphumineS | Initiation | XUT2 | CE-Glu | Cm | p15A | araBAD | BBa_25UH5WSK | This work |
| **pIG113** | ChaiyaphumineS | Initiation | XUT2 | LCL-Glu | Cm | p15A | araBAD | BBa_25NILA3H | This work |
| **pIG114** | ChaiyaphumineS | Initiation | XUT2 | CE-Gly | Cm | p15A | araBAD | BBa_25RSCBJA | This work |
| **pIG116** | ChaiyaphumineS | Initiation | XUT2 | CE-His | Cm | p15A | araBAD | BBa_2530S92N | This work |
| **pIG118** | ChaiyaphumineS | Initiation | XUT2 | E-DCL-Ile | Cm | p15A | araBAD | BBa_25D8391D | This work |
| **pIG119** | ChaiyaphumineS | Initiation | XUT2 | LCL-Ile | Cm | p15A | araBAD | BBa_25NBWMXC | This work |
| **pIG120** | ChaiyaphumineS | Initiation | XUT2 | E-DCL-Leu | Cm | p15A | araBAD | BBa_255IBIXB | This work |
| **pIG122** | ChaiyaphumineS | Initiation | XUT2 | CE-Lys | Cm | p15A | araBAD | BBa_258D3BQX | This work |
| **pIG123** | ChaiyaphumineS | Initiation | XUT2 | CE-Lys | Cm | p15A | araBAD | BBa_25BPT7FT | This work |
| **pIG124** | ChaiyaphumineS | Initiation | XUT2 | LCL-Lys | Cm | p15A | araBAD | BBa_25IY3OJV | This work |
| **pIG125** | ChaiyaphumineS | Initiation | XUT2 | E-DCL-Phe | Cm | p15A | araBAD | BBa_25JQL2V1 | This work |
| **pIG126** | ChaiyaphumineS | Initiation | XUT2 | LCL-Phe | Cm | p15A | araBAD | BBa_2590ZIEO | This work |
| **pIG127** | ChaiyaphumineS | Initiation | XUT2 | LCL-Phe | Cm | p15A | araBAD | BBa_25WCBOUE | This work |
| **pIG129** | ChaiyaphumineS | Initiation | XUT2 | E-DCL-Pro | Cm | p15A | araBAD | BBa_25TIP463 | This work |

| | | | | | | | | | |
|---|---|---|---|---|---|---|---|---|---|
| **pIG130** | ChaiyaphumineS | Initiation | XUT2 | LCL-Pro | Cm | p15A | araBAD | BBa_25T4ZUXN | This work |
| **pIG131** | ChaiyaphumineS | Initiation | XUT2 | E-DCL-Ser | Cm | p15A | araBAD | BBa_253IIP3G | This work |
| **pIG133** | ChaiyaphumineS | Initiation | XUT2 | E-DCL-Thr | Cm | p15A | araBAD | BBa_25RVBZA5 | This work |
| **pIG134** | ChaiyaphumineS | Initiation | XUT2 | LCL-Thr | Cm | p15A | araBAD | BBa_257K6LLL | This work |
| **pIG136** | ChaiyaphumineS | Initiation | XUT2 | LCL-Trp | Cm | p15A | araBAD | BBa_25XEC79C | This work |
| **pIG137** | ChaiyaphumineS | Initiation | XUT2 | LCL-Trp | Cm | p15A | araBAD | BBa_25MDJISM | This work |
| **pIG139** | ChaiyaphumineS | Initiation | XUT2 | E-DCL-Tyr | Cm | p15A | araBAD | BBa_25CCQHIT | This work |
| **pIG140** | ChaiyaphumineS | Initiation | XUT2 | LCL-Tyr | Cm | p15A | araBAD | BBa_25C47GU4 | This work |
| **pIG142** | ChaiyaphumineS | Initiation | XUT2 | E-DCL-Val | Cm | p15A | araBAD | BBa_255GP9OC | This work |
| **pIG143** | ChaiyaphumineS | Initiation | XUT2 | LCL-Val | Cm | p15A | araBAD | BBa_25STMUQJ | This work |

**Supplementary Table 7 | Elongation expression plasmids generated in this work.** Additional plasmid and cloning information is provided in Supplementary Data 1.

| Plasmid | NRPS | Part | Exchanged XUT | Inserted Module | Res. | Ori | Promoter | iGEM Registry ID | Reference |
|---|---|---|---|---|---|---|---|---|---|
| **pIG144** | ChaiyaphumineS | Elongation | XUT3 | E-DCL-Ala | Kan | ColA | araBAD | - | This work |
| **pIG145** | ChaiyaphumineS | Elongation | XUT3 | LCL-Ala | Kan | ColA | araBAD | BBa_25V5G86W | This work |
| **pIG146** | ChaiyaphumineS | Elongation | XUT3 | CE-Arg | Kan | ColA | araBAD | BBa_25JQ6UGB | This work |
| **pIG147** | ChaiyaphumineS | Elongation | XUT3 | LCL-Arg | Kan | ColA | araBAD | BBa_257NQ6XB | This work |
| **pIG148** | ChaiyaphumineS | Elongation | XUT3 | E-DCL-Asn | Kan | ColA | araBAD | BBa_25CZFJ68 | This work |
| **pIG149** | ChaiyaphumineS | Elongation | XUT3 | LCL-Asn | Kan | ColA | araBAD | BBa_252KOVW6 | This work |
| **pIG150** | ChaiyaphumineS | Elongation | XUT3 | LCL-Asp | Kan | ColA | araBAD | BBa_251OOHAS | This work |
| **pIG151** | ChaiyaphumineS | Elongation | XUT3 | E-DCL-bAla | Kan | ColA | araBAD | BBa_257TGFX2 | This work |
| **pIG152** | ChaiyaphumineS | Elongation | XUT3 | LCL-bAla | Kan | ColA | araBAD | BBa_25YLDO0C | This work |
| **pIG153** | ChaiyaphumineS | Elongation | XUT3 | CE-Dab | Kan | ColA | araBAD | BBa_25RNFPM8 | This work |
| **pIG154** | ChaiyaphumineS | Elongation | XUT3 | E-DCL-Arg | Kan | ColA | araBAD | BBa_251I5HRE | This work |
| **pIG155** | ChaiyaphumineS | Elongation | XUT3 | LCL-Gln | Kan | ColA | araBAD | BBa_25ZGVXKU | This work |
| **pIG156** | ChaiyaphumineS | Elongation | XUT3 | CE-Glu | Kan | ColA | araBAD | BBa_25U8NYFH | This work |
| **pIG157** | ChaiyaphumineS | Elongation | XUT3 | LCL-Glu | Kan | ColA | araBAD | BBa_25A661VA | This work |

| | | | | | | | | | |
|---|---|---|---|---|---|---|---|---|---|
| **pIG158** | ChaiyaphumineS | Elongation | XUT3 | CE-Gly | Kan | ColA | araBAD | BBa_25N1JNJU | This work |
| **pIG160** | ChaiyaphumineS | Elongation | XUT3 | CE-His | Kan | ColA | araBAD | BBa_25DVND4I | This work |
| **pIG162** | ChaiyaphumineS | Elongation | XUT3 | E-DCL-Ile | Kan | ColA | araBAD | BBa_25HXHLBU | This work |
| **pIG163** | ChaiyaphumineS | Elongation | XUT3 | LCL-Ile | Kan | ColA | araBAD | BBa_25G6XSNC | This work |
| **pIG164** | ChaiyaphumineS | Elongation | XUT3 | E-DCL-Leu | Kan | ColA | araBAD | BBa_251C3KOQ | This work |
| **pIG166** | ChaiyaphumineS | Elongation | XUT3 | CE-Lys | Kan | ColA | araBAD | BBa_256CPU7S | This work |
| **pIG167** | ChaiyaphumineS | Elongation | XUT3 | CE-Lys | Kan | ColA | araBAD | BBa_25JCZSGT | This work |
| **pIG168** | ChaiyaphumineS | Elongation | XUT3 | LCL-Lys | Kan | ColA | araBAD | BBa_25N5CBXT | This work |
| **pIG169** | ChaiyaphumineS | Elongation | XUT3 | E-DCL-Phe | Kan | ColA | araBAD | BBa_25TBBHMJ | This work |
| **pIG170** | ChaiyaphumineS | Elongation | XUT3 | LCL-Phe | Kan | ColA | araBAD | BBa_258GSVNQ | This work |
| **pIG171** | ChaiyaphumineS | Elongation | XUT3 | LCL-Phe | Kan | ColA | araBAD | BBa_25U0C9DU | This work |
| **pIG173** | ChaiyaphumineS | Elongation | XUT3 | E-DCL-Pro | Kan | ColA | araBAD | BBa_25P6EHSR | This work |
| **pIG174** | ChaiyaphumineS | Elongation | XUT3 | LCL-Pro | Kan | ColA | araBAD | BBa_250NPZCE | This work |
| **pIG175** | ChaiyaphumineS | Elongation | XUT3 | E-DCL-Ser | Kan | ColA | araBAD | BBa_25T38H3M | This work |
| **pIG177** | ChaiyaphumineS | Elongation | XUT3 | E-DCL-Thr | Kan | ColA | araBAD | BBa_25DR5PII | This work |
| **pIG178** | ChaiyaphumineS | Elongation | XUT3 | LCL-Thr | Kan | ColA | araBAD | BBa_25AUL0PL | This work |
| **pIG180** | ChaiyaphumineS | Elongation | XUT3 | LCL-Trp | Kan | ColA | araBAD | BBa_25VFHJ3A | This work |
| **pIG181** | ChaiyaphumineS | Elongation | XUT3 | LCL-Trp | Kan | ColA | araBAD | BBa_25RYS8II | This work |
| **pIG183** | ChaiyaphumineS | Elongation | XUT3 | E-DCL-Tyr | Kan | ColA | araBAD | BBa_25IE7WWB | This work |
| **pIG184** | ChaiyaphumineS | Elongation | XUT3 | LCL-Tyr | Kan | ColA | araBAD | BBa_25Q44PSG | This work |
| **pIG186** | ChaiyaphumineS | Elongation | XUT3 | E-DCL-Val | Kan | ColA | araBAD | BBa_259OT3UF | This work |
| **pIG187** | ChaiyaphumineS | Elongation | XUT3 | LCL-Val | Kan | ColA | araBAD | BBa_25MF1AUK | This work |

**Supplementary Table 8 | Termination expression plasmids generated in this work.** Additional plasmid and cloning information is provided in Supplementary Data 1.

| Plasmid | NRPS | Part | Exchanged XUT | Inserted Module | Res. | Ori | Promoter | iGEM Registry ID | Reference |
|---|---|---|---|---|---|---|---|---|---|
| **pIG188** | ChaiyaphumineS | Termination | XUT4 | E-DCL-Ala | Spec | ColDF13 | araBAD | - | This work |
| **pIG189** | ChaiyaphumineS | Termination | XUT4 | LCL-Ala | Spec | ColDF13 | araBAD | BBa_253DFKWX | This work |
| **pIG190** | ChaiyaphumineS | Termination | XUT4 | CE-Arg | Spec | ColDF13 | araBAD | BBa_25GX3ZJ4 | This work |
| **pIG191** | ChaiyaphumineS | Termination | XUT4 | LCL-Arg | Spec | ColDF13 | araBAD | BBa_25HJOUSX | This work |
| **pIG192** | ChaiyaphumineS | Termination | XUT4 | E-DCL-Asn | Spec | ColDF13 | araBAD | BBa_25MBCAYC | This work |
| **pIG193** | ChaiyaphumineS | Termination | XUT4 | LCL-Asn | Spec | ColDF13 | araBAD | BBa_25XRQSSG | This work |
| **pIG194** | ChaiyaphumineS | Termination | XUT4 | LCL-Asp | Spec | ColDF13 | araBAD | BBa_259MYIUM | This work |
| **pIG195** | ChaiyaphumineS | Termination | XUT4 | E-DCL-bAla | Spec | ColDF13 | araBAD | BBa_253M7EBF | This work |
| **pIG196** | ChaiyaphumineS | Termination | XUT4 | LCL-bAla | Spec | ColDF13 | araBAD | BBa_25HDI0R9 | This work |
| **pIG197** | ChaiyaphumineS | Termination | XUT4 | CE-Dab | Spec | ColDF13 | araBAD | BBa_25LMDCTV | This work |
| **pIG198** | ChaiyaphumineS | Termination | XUT4 | E-DCL-Arg | Spec | ColDF13 | araBAD | BBa_25FFJF3V | This work |
| **pIG199** | ChaiyaphumineS | Termination | XUT4 | LCL-Gln | Spec | ColDF13 | araBAD | BBa_25TRMRJH | This work |
| **pIG200** | ChaiyaphumineS | Termination | XUT4 | CE-Glu | Spec | ColDF13 | araBAD | BBa_25P3Q1BQ | This work |
| **pIG201** | ChaiyaphumineS | Termination | XUT4 | LCL-Glu | Spec | ColDF13 | araBAD | BBa_25V2SUON | This work |
| **pIG202** | ChaiyaphumineS | Termination | XUT4 | CE-Gly | Spec | ColDF13 | araBAD | BBa_25L7FO2G | This work |
| **pIG204** | ChaiyaphumineS | Termination | XUT4 | CE-His | Spec | ColDF13 | araBAD | BBa_25S3RX4R | This work |
| **pIG206** | ChaiyaphumineS | Termination | XUT4 | E-DCL-Ile | Spec | ColDF13 | araBAD | BBa_25LZPWWI | This work |
| **pIG207** | ChaiyaphumineS | Termination | XUT4 | LCL-Ile | Spec | ColDF13 | araBAD | BBa_25ATPF1V | This work |
| **pIG208** | ChaiyaphumineS | Termination | XUT4 | E-DCL-Leu | Spec | ColDF13 | araBAD | BBa_25M92T4P | This work |
| **pIG210** | ChaiyaphumineS | Termination | XUT4 | CE-Lys | Spec | ColDF13 | araBAD | BBa_2590HRJX | This work |
| **pIG211** | ChaiyaphumineS | Termination | XUT4 | CE-Lys | Spec | ColDF13 | araBAD | BBa_250BLCIQ | This work |
| **pIG212** | ChaiyaphumineS | Termination | XUT4 | LCL-Lys | Spec | ColDF13 | araBAD | BBa_25TJHBMA | This work |
| **pIG213** | ChaiyaphumineS | Termination | XUT4 | E-DCL-Phe | Spec | ColDF13 | araBAD | BBa_25N8PT1Z | This work |
| **pIG214** | ChaiyaphumineS | Termination | XUT4 | LCL-Phe | Spec | ColDF13 | araBAD | BBa_2508MJ0Y | This work |
| **pIG215** | ChaiyaphumineS | Termination | XUT4 | LCL-Phe | Spec | ColDF13 | araBAD | BBa_25TFXXFO | This work |
| **pIG217** | ChaiyaphumineS | Termination | XUT4 | E-DCL-Pro | Spec | ColDF13 | araBAD | BBa_25Y2DS8P | This work |

| | | | | | | | | | |
|---|---|---|---|---|---|---|---|---|---|
| **pIG218** | ChaiyaphumineS | Termination | XUT4 | LCL-Pro | Spec | ColDF13 | araBAD | BBa_25GPAMZF | This work |
| **pIG219** | ChaiyaphumineS | Termination | XUT4 | E-DCL-Ser | Spec | ColDF13 | araBAD | BBa_25AXTKU8 | This work |
| **pIG221** | ChaiyaphumineS | Termination | XUT4 | E-DCL-Thr | Spec | ColDF13 | araBAD | BBa_25V5EA9I | This work |
| **pIG222** | ChaiyaphumineS | Termination | XUT4 | LCL-Thr | Spec | ColDF13 | araBAD | BBa_25SC77SH | This work |
| **pIG224** | ChaiyaphumineS | Termination | XUT4 | LCL-Trp | Spec | ColDF13 | araBAD | BBa_25CSBUH7 | This work |
| **pIG225** | ChaiyaphumineS | Termination | XUT4 | LCL-Trp | Spec | ColDF13 | araBAD | BBa_25HBVKHA | This work |
| **pIG227** | ChaiyaphumineS | Termination | XUT4 | E-DCL-Tyr | Spec | ColDF13 | araBAD | BBa_25ADPKBO | This work |
| **pIG228** | ChaiyaphumineS | Termination | XUT4 | LCL-Tyr | Spec | ColDF13 | araBAD | BBa_25FDWYMQ | This work |
| **pIG230** | ChaiyaphumineS | Termination | XUT4 | E-DCL-Val | Spec | ColDF13 | araBAD | BBa_2571R42T | This work |
| **pIG231** | ChaiyaphumineS | Termination | XUT4 | LCL-Val | Spec | ColDF13 | araBAD | BBa_2525JBI3 | This work |

**Supplementary Table 9 | NRP products generated by intein-mediated shuffling.** Additional compound information such as molecular formula and SMILES codes are in Supplementary Data 1.

| # | Plasmid combination | NRP sequence | Molecular formula | Exact mass | [M+H]+ expected | [M+H]+ observed | Δppm | Reference, PubChem ID |
|---|---|---|---|---|---|---|---|---|
| **1** | pIG016-pIG017-pIG018 | C2-cyclo[T-*f*-*a*-P-W] | $C34H40N6O7$ | 644.2958 | 645.3031 | 645.3035 | -0.6 | Chaiyaphumine D, 139584656 |
| **2** | | PAA-cyclo[T-*f*-*a*-P-W] | $C40H44N6O7$ | 720.3271 | 721.3344 | 721.3344 | 0.0 | Chaiyaphumine A, 86302630 |
| **3** | pIG016-pIG017-pIG024 | C2-cyclo[T-*f*-A-V-V] | $C28H41N5O7$ | 559.3006 | 560.3079 | 560.3078 | 0.1 | |
| **4** | | PAA-cyclo[T-*f*-A-V-V] | $C34H45N5O7$ | 635.3319 | 636.3392 | 636.3399 | -1.1 | |
| **5** | pIG016-pIG020-pIG018 | C2-cyclo[T-*f*-*v*-P-W] | $C36H44N6O7$ | 672.3271 | 673.3344 | 673.3344 | 0.0 | |
| **6** | | PAA-cyclo[T-*f*-*v*-P-W] | $C42H48N6O7$ | 748.3584 | 749.3657 | 749.3659 | -0.2 | |
| **7** | pIG016-pIG020-pIG021 | C2-cyclo[T-*f*-*v*-Y-W] | $C40H46N6O8$ | 738.3377 | 739.3450 | 739.3442 | 1.1 | |
| **8** | | PAA-cyclo[T-*f*-*v*-Y-W] | $C46H50N6O8$ | 814.3690 | 815.3763 | 815.3766 | -0.4 | |
| **9** | pIG016-pIG020-pIG024 | C2-cyclo[T-*f*-V-V-V] | $C30H45N5O7$ | 587.3319 | 588.3392 | 588.3398 | -1.1 | |
| **10** | | PAA-cyclo[T-*f*-V-V-V] | $C36H49N5O7$ | 663.3632 | 664.3705 | 664.3711 | -0.9 | |
| **11** | pIG016-pIG023-pIG018 | C2-cyclo[T-*f*-P-*v*-P-W] | $C41H51N7O8$ | 769.3799 | 770.3872 | 770.3869 | 0.4 | |
| **12** | | PAA-cyclo[T-*f*-P-*v*-P-W] | $C47H55N7O8$ | 845.4112 | 846.4185 | 846.4195 | -1.2 | |
| **13** | pIG016-pIG023-pIG024 | C2-cyclo[T-*f*-P-V-V-V] | $C35H52N6O8$ | 684.3847 | 685.3919 | 685.3925 | -0.8 | |
| **14** | | PAA-cyclo[T-*f*-P-V-V-V] | $C41H56N6O8$ | 760.4160 | 761.4232 | 761.4236 | -0.5 | |
| **15** | pIG019-pIG017-pIG018 | FOR-*l*-cyclo[T-*f*-*a*-P-W] | $C39H49N7O8$ | 743.3643 | 744.3715 | 744.3705 | 1.4 | |
| **16** | pIG019-pIG017-pIG024 | FOR-*l*-cyclo[T-*f*-A-V-V] | $C33H50N6O8$ | 658.3690 | 659.3763 | 659.3759 | 0.6 | |
| **17** | pIG019-pIG020-pIG018 | FOR-*l*-cyclo[T-*f*-*v*-P-W] | $C41H53N7O8$ | 771.3956 | 772.4028 | 772.4033 | -0.6 | |
| **18** | pIG019-pIG020-pIG021 | FOR-*l*-cyclo[T-*f*-*v*-Y-W] | $C45H55N7O9$ | 837.4061 | 838.4134 | 838.43 (LR) | ND | Szentiamide, 139586802 |
| **19** | pIG019-pIG020-pIG024 | FOR-*l*-cyclo[T-*f*-V-V-V] | $C35H54N6O8$ | 686.4003 | 687.4076 | 687.41 (LR) | ND | |
| **20** | pIG019-pIG023-pIG024 | FOR-*l*-cyclo[T-*f*-P-V-V-V] | $C40H61N7O9$ | 783.4531 | 784.4604 | 784.4609 | -0.7 | |
| **21** | pIG022-pIG017-pIG018 | C2-V-cyclo[T-*f*-*a*-P-W] | $C39H49N7O8$ | 743.3643 | 744.3715 | 744.3720 | -0.6 | |
| **22** | | PAA-V-cyclo[T-*f*-*a*-P-W] | $C45H53N7O8$ | 819.3956 | 820.4028 | 820.4035 | -0.8 | |
| **23** | pIG022-pIG017-pIG021 | C2-V-cyclo[T-*f*-*a*-Y-W] | $C43H51N7O9$ | 809.3748 | 810.3821 | 810.3822 | -0.1 | |
| **24** | | PAA-V-cyclo[T-*f*-*a*-Y-W] | $C49H55N7O9$ | 885.4061 | 886.4134 | 886.4150 | -1.8 | |

| | | | | | | | | |
|---|---|---|---|---|---|---|---|---|
| **25** | pIG022-pIG017-pIG024 | C2-V-cyclo[T-*f*-A-V-V] | $C33H50N6O8$ | 658.3690 | 659.3763 | 659.3761 | 0.3 | |
| **26** | | PAA-V-cyclo[T-*f*-A-V-V] | $C39H54N6O8$ | 734.4003 | 735.4076 | 735.4082 | -0.8 | |
| **27** | pIG022-pIG020-pIG018 | C2-V-cyclo[T-*f*-*v*-P-W] | $C41H53N7O8$ | 771.3956 | 772.4028 | 772.4028 | 0.0 | |
| **28** | | PAA-V-cyclo[T-*f*-*v*-P-W] | $C47H57N7O8$ | 847.4269 | 848.4341 | 848.4343 | -0.2 | |
| **29** | pIG022-pIG020-pIG021 | C2-V-cyclo[T-*f*-*v*-Y-W] | $C45H55N7O9$ | 837.4061 | 838.4134 | 838.4147 | -1.5 | |
| **30** | | PAA-V-cyclo[T-*f*-*v*-Y-W] | $C51H59N7O9$ | 913.4374 | 914.4447 | 914.4461 | -1.5 | |
| **31** | pIG022-pIG020-pIG024 | C2-V-cyclo[T-*f*-V-V-V] | $C35H54N6O8$ | 686.4003 | 687.4076 | 687.4080 | -0.6 | |
| **32** | | PAA-V-cyclo[T-*f*-V-V-V] | $C41H58N6O8$ | 762.4316 | 763.4389 | 763.4393 | -0.5 | |
| **33** | pIG022-pIG023-pIG018 | C2-V-cyclo[T-*f*-P-*v*-P-W] | $C46H60N8O9$ | 868.4483 | 869.4556 | 869.4574 | -2.1 | |
| **34** | | PAA-V-cyclo[T-*f*-P-*v*-P-W] | $C52H64N8O9$ | 944.4796 | 945.4869 | 945.4892 | -2.4 | |
| **35** | pIG022-pIG023-pIG024 | C2-V-cyclo[T-*f*-P-V-V-V] | $C40H61N7O9$ | 783.4531 | 784.4604 | 784.4611 | -1.0 | Xentrivalpeptide B, 71619626 |
| **36** | | PAA-V-cyclo[T-*f*-P-V-V-V] | $C46H65N7O9$ | 859.4844 | 860.4917 | 860.4928 | -1.3 | Xentrivalpeptide A, 71451247 |

**Supplementary Table 10 | Chaiyaphumine single-exchange derivatives.** Additional compound information such as molecular formula and SMILES codes are in Supplementary Data 1.

| # | Donor combination | NRP sequence | Molecular formula | Exact mass | [M+H]+ expected | [M+H]+ observed | Δppm | Reference, PubChem ID |
|---|---|---|---|---|---|---|---|---|
| **2** | X-X-X | PAA-cyclo[T-*f*-*a*-P-W] | $C40H44N6O7$ | 720.3271 | 721.3344 | 721.3349 | -0.7 | Chaiyaphumine A, 86302630 |
| **93** | 37-X-X | PAA-cyclo[*t*-*a*-*a*-P-W] | $C34H40N6O7$ | 644.2958 | 645.3031 | 645.3021 | 1.6 | |
| **2** | X-37-X | PAA-cyclo[T-*f*-*a*-P-W] | $C40H44N6O7$ | 720.3271 | 721.3344 | 721.3349 | -0.7 | Chaiyaphumine A, 86302630 |
| **94** | X-X-37 | | | | | | | |
| **37** | X-38-X | PAA-cyclo[T-F-*a*-P-W] | $C40H44N6O7$ | 720.3271 | 721.3344 | 721.3351 | -0.9 | |
| **38** | X-X-38 | PAA-cyclo[T-*f*-A-A-W] | $C38H42N6O7$ | 694.3115 | 695.3188 | 695.3189 | -0.2 | |
| **39** | X-X-39 | PAA-cyclo[T-*f*-*a*-R-W] | $C41H49N9O7$ | 779.3755 | 780.3828 | 780.3827 | 0.1 | |
| **40** | X-47-X | PAA-cyclo[T-*f*-*r*-P-W] | $C43H51N9O7$ | 805.3911 | 806.3984 | 806.3991 | -0.8 | |
| **39** | X-X-47 | PAA-cyclo[T-*f*-*a*-R-W] | $C41H49N9O7$ | 779.3755 | 780.3828 | 780.3841 | -1.7 | |
| **41** | X-X-40 | PAA-cyclo[T-*f*-A-R-W] | $C41H49N9O7$ | 779.3755 | 780.3828 | 780.3810 | 2.3 | |
| **42** | 42-X-X | PAA-cyclo[T-*n*-*a*-P-W] | $C35H41N7O8$ | 687.3017 | 688.3089 | 688.3090 | -0.1 | |

| | | | | | | | | |
|---|---|---|---|---|---|---|---|---|
| **43** | X-42-X | PAA-cyclo[T-F-*n*-P-W] | $C41H45N7O8$ | 763.3330 | 764.3402 | 764.3404 | -0.2 | |
| **44** | X-X-42 | PAA-cyclo[T-*f*-A-N-W] | $C39H43N7O8$ | 737.3173 | 738.3246 | 738.3246 | 0.0 | |
| **45** | X-X-43 | PAA-cyclo[T-*f*-A-D-W] | $C39H42N6O9$ | 738.3013 | 739.3086 | 739.3085 | 0.1 | |
| **46** | 44-X-X | PAA-cyclo[*t*-bA-*a*-P-W] | $C34H40N6O7$ | 644.2958 | 645.3031 | 645.3029 | 0.3 | |
| **47** | X-44-X | PAA-cyclo[T-*f*-bA-P-W] | $C40H44N6O7$ | 720.3271 | 721.3344 | 721.3346 | -0.2 | |
| **48** | X-X-44 | PAA-cyclo[T-*f*-*a*-bA-W] | $C38H42N6O7$ | 694.3115 | 695.3188 | 695.3194 | -0.9 | |
| **49** | 45-X-X | PAA-cyclo[T-bA-*a*-P-W] | $C34H40N6O7$ | 644.2958 | 645.3031 | 645.3056 | -3.8 | |
| **50** | X-45-X | PAA-cyclo[T-F-bA-P-W] | $C40H44N6O7$ | 720.3271 | 721.3344 | 721.3346 | -0.2 | |
| **51** | X-X-45 | PAA-cyclo[T-*f*-A-bA-W] | $C38H42N6O7$ | 694.3115 | 695.3188 | 695.3188 | 0.0 | |
| **52** | X-48-X | PAA-cyclo[T-F-*q*-P-W] | $C42H47N7O8$ | 777.3486 | 778.3559 | 778.3567 | -1.0 | |
| **53** | X-X-48 | PAA-cyclo[T-*f*-A-Q-W] | $C40H45N7O8$ | 751.3330 | 752.3402 | 752.3402 | 0.0 | |
| **54** | X-49-X | PAA-cyclo[T-*f*-*e*-P-W] | $C42H46N6O9$ | 778.3326 | 779.3399 | 779.3401 | -0.3 | |
| **55** | X-X-49 | PAA-cyclo[T-*f*-*a*-E-W] | $C40H44N6O9$ | 752.3170 | 753.3243 | 753.3244 | -0.2 | |
| **56** | X-X-50 | PAA-cyclo[T-*f*-A-E-W] | $C40H44N6O9$ | 752.3170 | 753.3243 | 753.3243 | -0.1 | |
| **57** | X-X-51 | PAA-cyclo[T-*f*-*a*-G-W] | $C37H40N6O7$ | 680.2958 | 681.3031 | 681.3028 | 0.5 | |
| **58** | 55-X-X | PAA-cyclo[*t*-*i*-*a*-P-W] | $C37H46N6O7$ | 686.3428 | 687.3501 | 687.3504 | -0.5 | |
| **59** | X-55-X | PAA-cyclo[T-*f*-*i*-P-W] | $C43H50N6O7$ | 762.3741 | 763.3814 | 763.3819 | -0.7 | |
| **60** | X-X-55 | PAA-cyclo[T-*f*-*a*-I-W] | $C41H48N6O7$ | 736.3584 | 737.3657 | 737.3666 | -1.2 | |
| **61** | 56-X-X | PAA-cyclo[T-*i*-*a*-P-W] | $C37H46N6O7$ | 686.3428 | 687.3501 | 687.3514 | -1.9 | |
| **62** | X-56-X | PAA-cyclo[T-F-*i*-P-W] | $C43H50N6O7$ | 762.3741 | 763.3814 | 763.3828 | -1.9 | |
| **63** | X-X-56 | PAA-cyclo[T-*f*-A-I-W] | $C41H48N6O7$ | 736.3584 | 737.3657 | 737.3691 | -4.6 | |
| **64** | 57-X-X | PAA-cyclo[*t*-*l*-*a*-P-W] | $C37H46N6O7$ | 686.3428 | 687.3501 | 687.3506 | -0.8 | |
| **65** | X-57-X | PAA-cyclo[T-*f*-*l*-P-W] | $C43H50N6O7$ | 762.3741 | 763.3814 | 763.3814 | 0.0 | |
| **66a** | X-X-57 | C2-cyclo[T-*f*-*a*-L-W] | $C35H44N6O7$ | 660.3271 | 661.3344 | 661.3341 | 0.5 | |
| **66b** | X-X-57 | PAA-cyclo[T-*f*-*a*-L-W] | $C41H48N6O7$ | 736.3584 | 737.3657 | 737.3663 | -0.8 | |
| **67** | X-X-59 | PAA-cyclo[T-*f*-*a*-K-W] | $C41H49N7O7$ | 751.3693 | 752.3766 | 752.3761 | 0.7 | |
| **68** | X-X-61 | PAA-cyclo[T-*f*-A-K-W] | $C41H49N7O7$ | 751.3693 | 752.3766 | 752.3759 | 1.0 | |
| **69** | X-X-62 | PAA-cyclo[T-*f*-*a*-F-W] | $C44H46N6O7$ | 770.3428 | 771.3501 | 771.3505 | -0.6 | |
| **2** | 63-X-X | PAA-cyclo[T-*f*-*a*-P-W] | $C40H44N6O7$ | 720.3271 | 721.3344 | 721.3354 | -1.4 | Chaiyaphumine A, 86302630 |
| **70** | X-63-X | PAA-cyclo[T-F-*f*-P-W] | $C46H48N6O7$ | 796.3584 | 797.3657 | 797.3662 | -0.6 | |
| **71** | X-X-63 | PAA-cyclo[T-*f*-A-F-W] | $C44H46N6O7$ | 770.3428 | 771.3501 | 771.3507 | -0.8 | |

| | | | | | | | | |
|---|---|---|---|---|---|---|---|---|
| **2** | 64-X-X | PAA-cyclo[T-*f*-*a*-P-W] | $C40H44N6O7$ | 720.3271 | 721.3344 | 721.3348 | -0.5 | Chaiyaphumine A, 86302630 |
| **71** | X-X-64 | PAA-cyclo[T-*f*-A-F-W] | $C44H46N6O7$ | 770.3428 | 771.3501 | 771.3507 | -0.8 | |
| **2** | X-X-66 | PAA-cyclo[T-*f*-*a*-P-W] | $C40H44N6O7$ | 720.3271 | 721.3344 | 721.3356 | -1.6 | Chaiyaphumine A, 86302630 |
| **72** | X-X-67 | PAA-cyclo[T-*f*-A-P-W] | $C40H44N6O7$ | 720.3271 | 721.3344 | 721.3344 | 0.0 | |
| **73** | X-68-X | PAA-cyclo[T-*f*-*s*-P-W] | $C40H44N6O8$ | 736.3221 | 737.3293 | 737.3290 | 0.5 | |
| **74** | X-X-68 | PAA-cyclo[T-*f*-*a*-S-W] | $C38H42N6O8$ | 710.3064 | 711.3137 | 711.3144 | -1.0 | |
| **75** | 70-X-X | PAA-cyclo[*t*-*t*-*a*-P-W] | $C35H42N6O8$ | 674.3064 | 675.3137 | 675.3133 | 0.6 | |
| **76** | 71-X-X | PAA-cyclo[T-*t*-*a*-P-W] | $C35H42N6O8$ | 674.3064 | 675.3137 | 675.3139 | -0.3 | |
| **77** | X-71-X | PAA-cyclo[T-F-*t*-P-W] | $C41H46N6O8$ | 750.3377 | 751.3450 | 751.3450 | 0.0 | |
| **78** | X-X-71 | PAA-cyclo[T-*f*-A-T-W] | $C39H44N6O8$ | 724.3221 | 725.3293 | 725.3293 | 0.1 | |
| **79** | X-73-X | PAA-cyclo[T-F-*w*-P-W] | $C48H49N7O7$ | 835.3693 | 836.3766 | 836.3769 | -0.3 | |
| **80** | X-X-73 | PAA-cyclo[T-*f*-A-W-W] | $C46H47N7O7$ | 809.3537 | 810.3610 | 810.3612 | -0.3 | |
| **81a** | 74-X-X | C2-cyclo[T-*w*-*a*-P-W] | $C36H41N7O7$ | 683.3067 | 684.3140 | 684.3134 | 0.9 | |
| **81b** | 74-X-X | PAA-cyclo[T-*w*-*a*-P-W] | $C42H45N7O7$ | 759.3380 | 760.3453 | 760.3464 | -1.4 | |
| **79** | X-74-X | PAA-cyclo[T-F-*w*-P-W] | $C48H49N7O7$ | 835.3693 | 836.3766 | 836.3768 | -0.2 | |
| **80** | X-X-74 | PAA-cyclo[T-*f*-A-W-W] | $C46H47N7O7$ | 809.3537 | 810.3610 | 810.3613 | -0.4 | |
| **82** | 76-X-X | PAA-cyclo[*t*-*y*-*a*-P-W] | $C40H44N6O8$ | 736.3221 | 737.3293 | 737.3296 | -0.4 | |
| **83** | X-76-X | PAA-cyclo[T-*f*-*y*-P-W] | $C46H48N6O8$ | 812.3534 | 813.3606 | 813.3606 | 0.0 | |
| **84a** | X-X-76 | C2-cyclo[T-*f*-*a*-Y-W] | $C38H42N6O8$ | 710.3064 | 711.3137 | 711.3130 | 1.0 | |
| **84b** | X-X-76 | PAA-cyclo[T-*f*-*a*-Y-W] | $C44H46N6O8$ | 786.3377 | 787.3450 | 787.3456 | -0.8 | |
| **85** | 77-X-X | PAA-cyclo[T-*y*-*a*-P-W] | $C40H44N6O8$ | 736.3221 | 737.3293 | 737.3300 | -0.9 | |
| **86** | X-77-X | PAA-cyclo[T-F-*y*-P-W] | $C46H48N6O8$ | 812.3534 | 813.3606 | 813.3613 | -0.8 | |
| **87** | X-X-77 | PAA-cyclo[T-*f*-A-Y-W] | $C44H46N6O8$ | 786.3377 | 787.3450 | 787.3456 | -0.8 | |
| **88** | X-79-X | PAA-cyclo[T-*f*-*v*-P-W] | $C42H48N6O7$ | 748.3584 | 749.3657 | 749.3662 | -0.6 | |
| **89** | X-X-79 | PAA-cyclo[T-*f*-*a*-V-W] | $C40H46N6O7$ | 722.3428 | 723.3501 | 723.3500 | 0.1 | |
| **90** | 80-X-X | PAA-cyclo[T-*v*-*a*-P-W] | $C36H44N6O7$ | 672.3271 | 673.3344 | 673.3355 | -1.6 | |
| **91** | X-80-X | PAA-cyclo[T-F-*v*-P-W] | $C42H48N6O7$ | 748.3584 | 749.3657 | 749.3664 | -0.9 | |
| **92** | X-X-80 | PAA-cyclo[T-*f*-A-V-W] | $C40H46N6O7$ | 722.3428 | 723.3501 | 723.3520 | -2.7 | |

**Supplementary Table 11 | Chaiyaphumine double-exchange derivatives.** Additional compound information such as molecular formula and SMILES codes are in Supplementary Data 1.

| # | Donor combination | NRP sequence | Molecular formula | Exact mass | [M+H]+ expected | [M+H]+ observed | Δppm | Reference, PubChem ID |
|---|---|---|---|---|---|---|---|---|
| **2** | X-X-X | PAA-cyclo[T-*f*-*a*-P-W] | $C40H44N6O7$ | 720.3271 | 721.3344 | 721.3340 | 0.6 | Chaiyaphumine A, 86302630 |
| **92** | X-X-80 | PAA-cyclo[T-*f*-A-V-W] | $C40H46N6O7$ | 722.3428 | 723.3501 | 723.3504 | -0.5 | |
| **95** | 45-X-80 | PAA-cyclo[T-bA-A-V-W] | $C34H42N6O7$ | 646.3115 | 647.3188 | 647.3183 | 0.7 | |
| **96** | 55-X-80 | PAA-cyclo[t-*i*-A-V-W] | $C37H48N6O7$ | 688.3584 | 689.3657 | 689.3654 | 0.5 | |
| **97** | 56-X-80 | PAA-cyclo[T-*i*-A-V-W] | $C37H48N6O7$ | 688.3584 | 689.3657 | 689.3656 | 0.2 | |
| **98** | 57-X-80 | PAA-cyclo[t-*l*-A-V-W] | $C37H48N6O7$ | 688.3584 | 689.3657 | 689.3656 | 0.2 | |
| **99** | 63-X-80 | PAA-cyclo[T-*f*-A-V-W] | $C40H46N6O7$ | 722.3428 | 723.3501 | 723.3503 | -0.3 | |
| **99** | 64-X-80 | PAA-cyclo[T-*f*-A-V-W] | $C40H46N6O7$ | 722.3428 | 723.3501 | 723.3507 | -0.9 | |
| **100** | 71-X-80 | PAA-cyclo[T-*t*-A-V-W] | $C35H44N6O8$ | 676.3221 | 677.3293 | 677.3288 | 0.8 | |
| **101** | 74-X-80 | PAA-cyclo[T-*w*-A-V-W] | $C42H47N7O7$ | 761.3537 | 762.3610 | 762.3612 | -0.3 | |
| **102** | 76-X-80 | PAA-cyclo[t-*y*-A-V-W] | $C40H46N6O8$ | 738.3377 | 739.3450 | 739.3454 | -0.6 | |
| **103** | 80-X-80 | PAA-cyclo[T-*v*-A-V-W] | $C36H46N6O7$ | 674.3428 | 675.3501 | 675.3498 | 0.4 | |
| **104** | X-42-80 | PAA-cyclo[T-F-N-V-W] | $C41H47N7O8$ | 765.3486 | 766.3559 | 766.3556 | 0.4 | |
| **105** | X-44-80 | PAA-cyclo[T-*f*-bA-V-W] | $C40H46N6O7$ | 722.3428 | 723.3501 | 723.3501 | 0.0 | |
| **106** | X-45-80 | PAA-cyclo[T-F-bA-V-W] | $C40H46N6O7$ | 722.3428 | 723.3501 | 723.3501 | 0.0 | |
| **107** | X-48-80 | PAA-cyclo[T-F-Q-V-W] | $C42H49N7O8$ | 779.3643 | 780.3715 | 780.3721 | -0.7 | |
| **108** | X-55-80 | PAA-cyclo[T-*f*-I-V-W] | $C43H52N6O7$ | 764.3897 | 765.3970 | 765.3966 | 0.6 | |
| **109** | X-56-80 | PAA-cyclo[T-F-I-V-W] | $C43H52N6O7$ | 764.3897 | 765.3970 | 765.3971 | -0.1 | |
| **110** | X-57-80 | PAA-cyclo[T-*f*-L-V-W] | $C43H52N6O7$ | 764.3897 | 765.3970 | 765.3976 | -0.8 | |
| **111** | X-63-80 | PAA-cyclo[T-F-F-V-W] | $C46H50N6O7$ | 798.3741 | 799.3814 | 799.3824 | -1.3 | |
| **112** | X-68-80 | PAA-cyclo[T-*f*-S-V-W] | $C40H46N6O8$ | 738.3377 | 739.3450 | 739.3447 | 0.4 | |
| **113** | X-71-80 | PAA-cyclo[T-F-T-V-W] | $C41H48N6O8$ | 752.3534 | 753.3606 | 753.3608 | -0.2 | |
| **114** | X-73-80 | PAA-cyclo[T-F-W-V-W] | $C48H51N7O7$ | 837.3850 | 838.3923 | 838.3933 | -1.2 | |
| **114** | X-74-80 | PAA-cyclo[T-F-W-V-W] | $C48H51N7O7$ | 837.3850 | 838.3923 | 838.3923 | 0.0 | |
| **115** | X-76-80 | PAA-cyclo[T-*f*-Y-V-W] | $C46H50N6O8$ | 814.3690 | 815.3763 | 815.3772 | -1.1 | |
| **116** | X-79-80 | PAA-cyclo[T-*f*-V-V-W] | $C42H50N6O7$ | 750.3741 | 751.3814 | 751.3812 | 0.2 | |

| | | | | | | | |
|---|---|---|---|---|---|---|---|
| **117** | X-80-80 | PAA-cyclo[T-F-V-V-W] | $C42H50N6O7$ | 750.3741 | 751.3814 | 751.3816 | -0.3 |

**Supplementary Table 12 | Chaiyaphumine triple-exchange derivatives.** Additional compound information such as molecular formula and SMILES codes are in Supplementary Data 1.

| # | Donor combination | NRP sequence | Molecular formula | Exact mass | [M+H]+ expected | [M+H]+ observed | Δppm | Reference, PubChem ID |
|---|---|---|---|---|---|---|---|---|
| **2** | X-X-X | PAA-cyclo[T-*f*-*a*-P-W] | C40H44N6O7 | 720.3271 | 721.3344 | 721.3346 | -0.2 | Chaiyaphumine A, 86302630 |
| **118** | 45-47-80 | PAA-cyclo[T-bA-R-V-W] | C37H49N9O7 | 731.3755 | 732.3828 | 732.3820 | 1.1 | |
| **119** | 45-56-59 | PAA-cyclo[T-bA-*i*-K-W] | C38H51N7O7 | 717.3850 | 718.3923 | 718.3919 | 0.5 | |
| **120** | 45-56-77 | PAA-cyclo[T-bA-I-Y-W] | C41H48N6O8 | 752.3534 | 753.3606 | 753.3605 | 0.2 | |
| **121** | 45-56-80 | PAA-cyclo[T-bA-I-V-W] | C37H48N6O7 | 688.3584 | 689.3657 | 689.3659 | -0.3 | |
| **122** | 45-74-59 | PAA-cyclo[T-bA-*w*-K-W] | C43H50N8O7 | 790.3802 | 791.3875 | 791.3872 | 0.4 | |
| **123** | 45-74-80 | PAA-cyclo[T-bA-W-V-W] | C42H47N7O7 | 761.3537 | 762.3610 | 762.3617 | -1.0 | |
| **124** | 57-47-80 | PAA-cyclo[*t*-*l*-R-V-W] | C40H55N9O7 | 773.4224 | 774.4297 | 774.4300 | -0.4 | |
| **125** | 57-56-59 | PAA-cyclo[*t*-L-*i*-K-W] | C41H57N7O7 | 759.4319 | 760.4392 | 760.4387 | 0.7 | |
| **126** | 57-56-77 | PAA-cyclo[*t*-L-I-Y-W] | C44H54N6O8 | 794.4003 | 795.4076 | 795.4086 | -1.3 | |
| **127** | 57-56-80 | PAA-cyclo[*t*-L-I-V-W] | C40H54N6O7 | 730.4054 | 731.4127 | 731.4125 | 0.2 | |
| **128** | 76-47-80 | PAA-cyclo[*t*-*y*-R-V-W] | C43H53N9O8 | 823.4017 | 824.4090 | 824.4098 | -1.0 | |
| **129** | 76-56-59 | PAA-cyclo[*t*-Y-*i*-K-W] | C44H55N7O8 | 809.4112 | 810.4185 | 810.4187 | -0.3 | |
| **130** | 76-56-80 | PAA-cyclo[*t*-Y-I-V-W] | C43H52N6O8 | 780.3847 | 781.3919 | 781.3921 | -0.2 | |
| **131** | 76-74-59 | PAA-cyclo[*t*-Y-*w*-K-W] | C49H54N8O8 | 882.4065 | 883.4137 | 883.4147 | -1.1 | |
| **132** | 76-74-80 | PAA-cyclo[*t*-Y-W-V-W] | C48H51N7O8 | 853.3799 | 854.3872 | 854.3884 | -1.4 | |

### SUPPLEMENTARY FIGURES

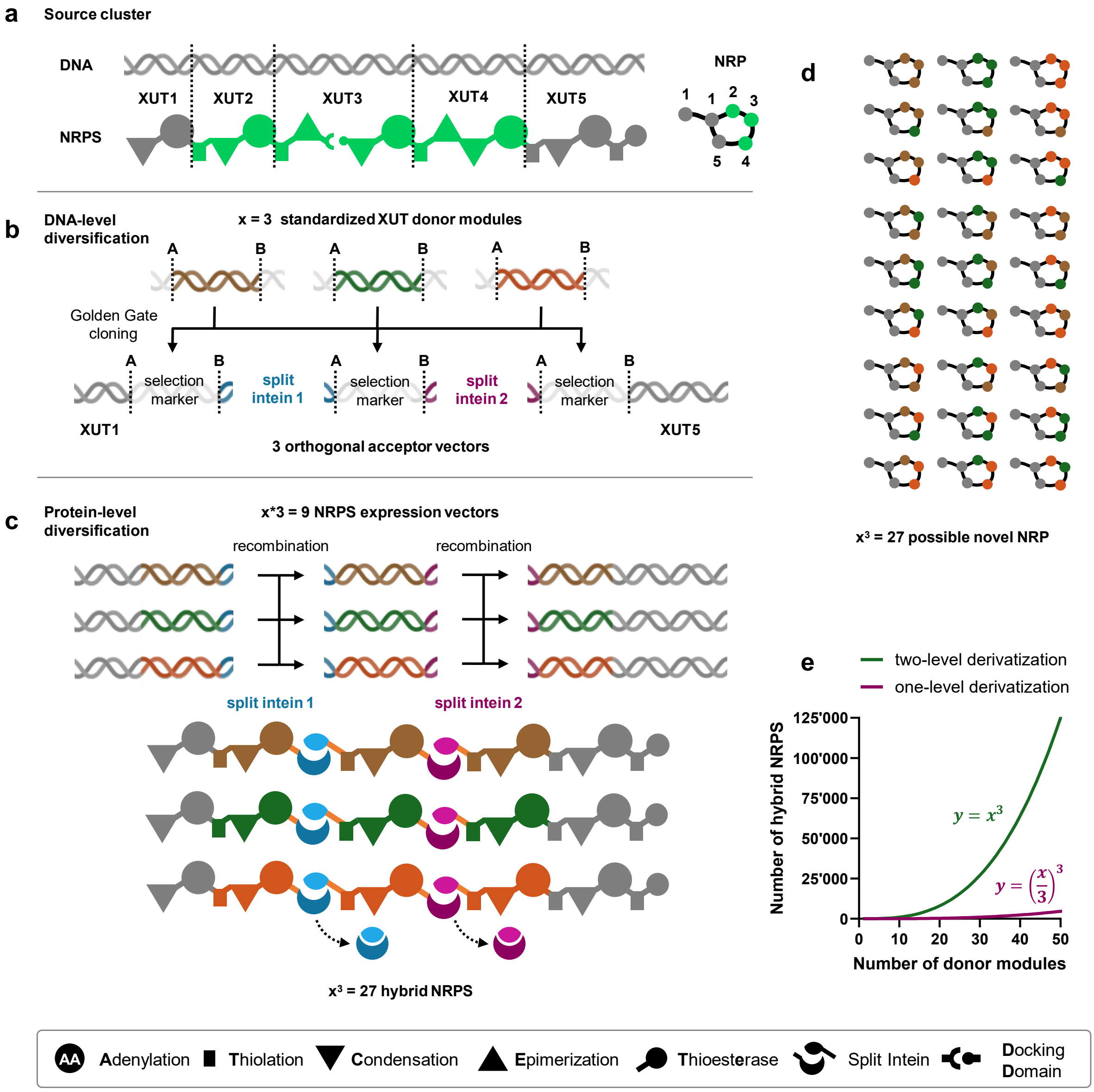

**Supplementary Figure 1 | Two-level derivatization technology combining Golden Gate cloning with split inteins increases combinatorial power.** (**a**) Three amino acids in the non-ribosomal peptide (NRP) are incorporated by the corresponding XUT modules of the non-ribosomal peptide synthetase (NRPS) enzyme, which are encoded by three DNA building blocks. The three XUT modules that need to be exchanged for diversification at the DNA, protein, and peptide levels are highlighted in green. (**b**) For DNA-level diversification the NRPS gene is cloned onto three orthogonal acceptor vectors carrying complementary split-intein fragments and the modules selected for derivatization are replaced by a selection marker, flanked by Golde Gate sites 'A' and 'B'. Golden Gate cloning of three donors into each of the three acceptors would generate 9 expression vectors. (**c**) Protein-level diversification generates 33 = 27 hybrid NRPSs by shuffling of the nine expression vectors. (**d**) 27 possible NRP products can be produced. (e) Theoretical scaling of accessible hybrid NRPSs for two-level versus one-level diversification. NRPS domain explanations are shown below.

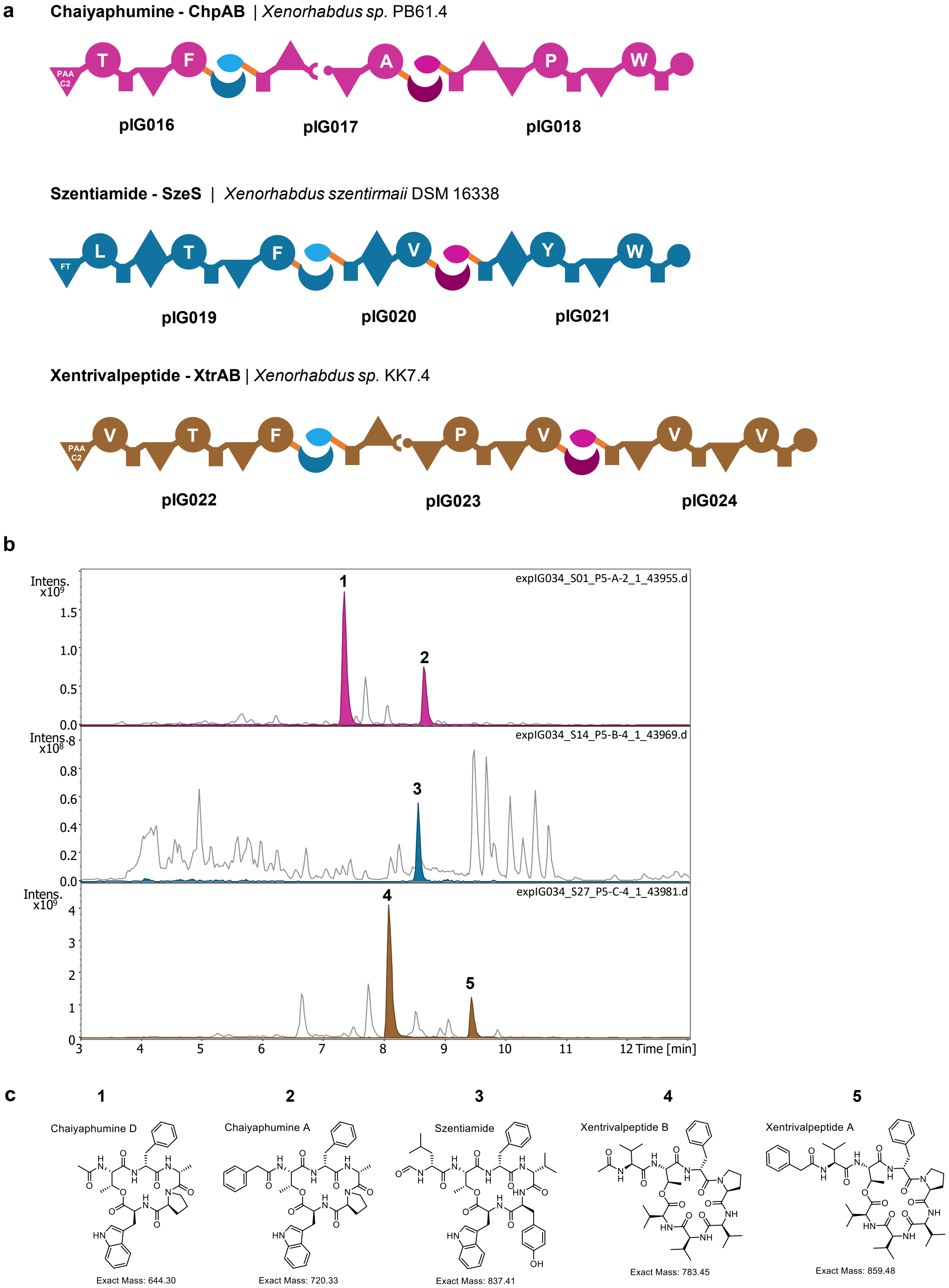

**Supplementary Figure 2 | Heterologous expression of native BGCs.** Chaiyaphumine, Szentiamide, and Xentrivalpeptide NRPSs were split across three plasmids and heterologously expressed in *E. coli* DH10B::mtaA using a tripartite split-intein system with gp41-8 and NrdJ-1.

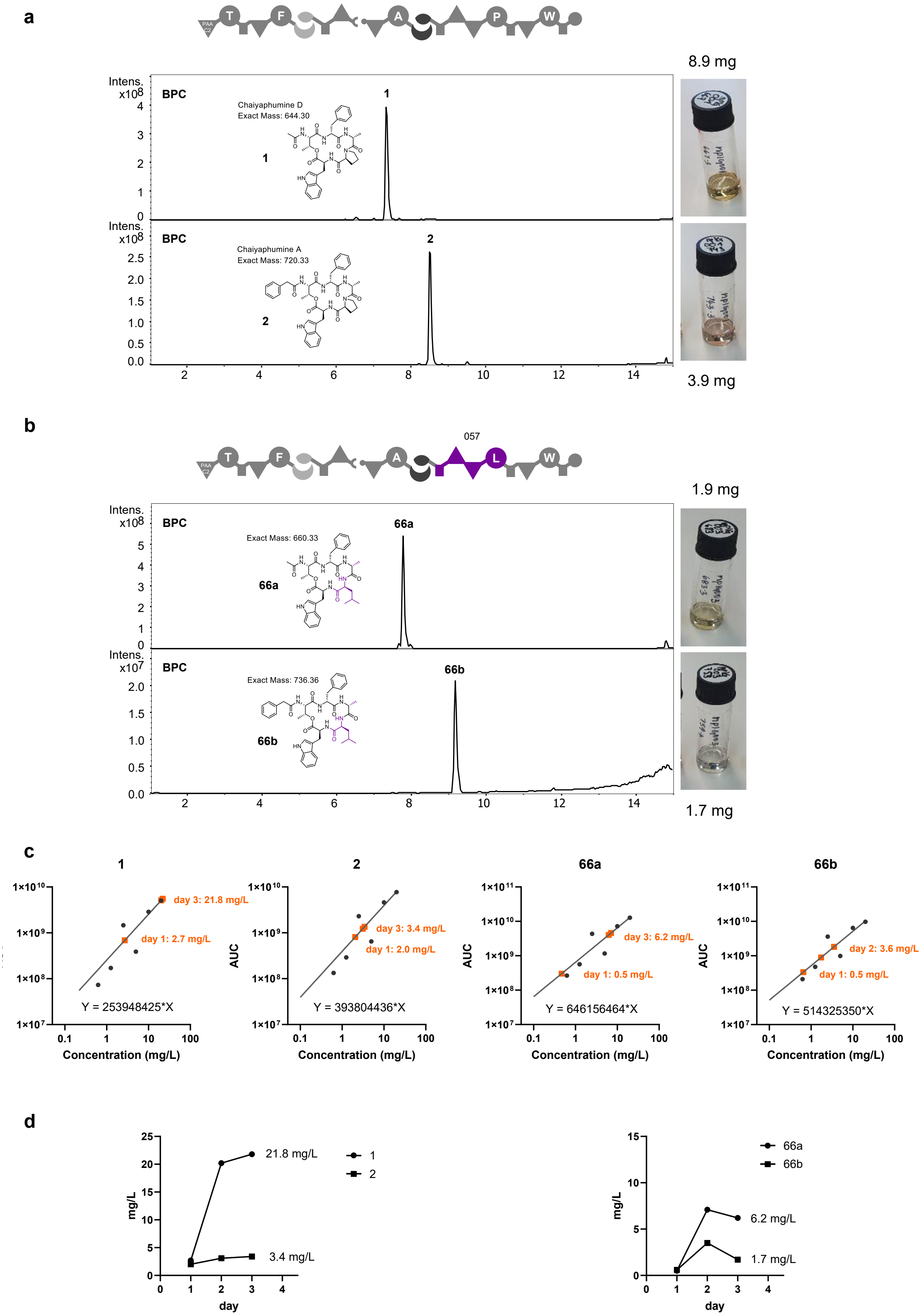

**Supplementary Figure 3 | Production titer determination.**

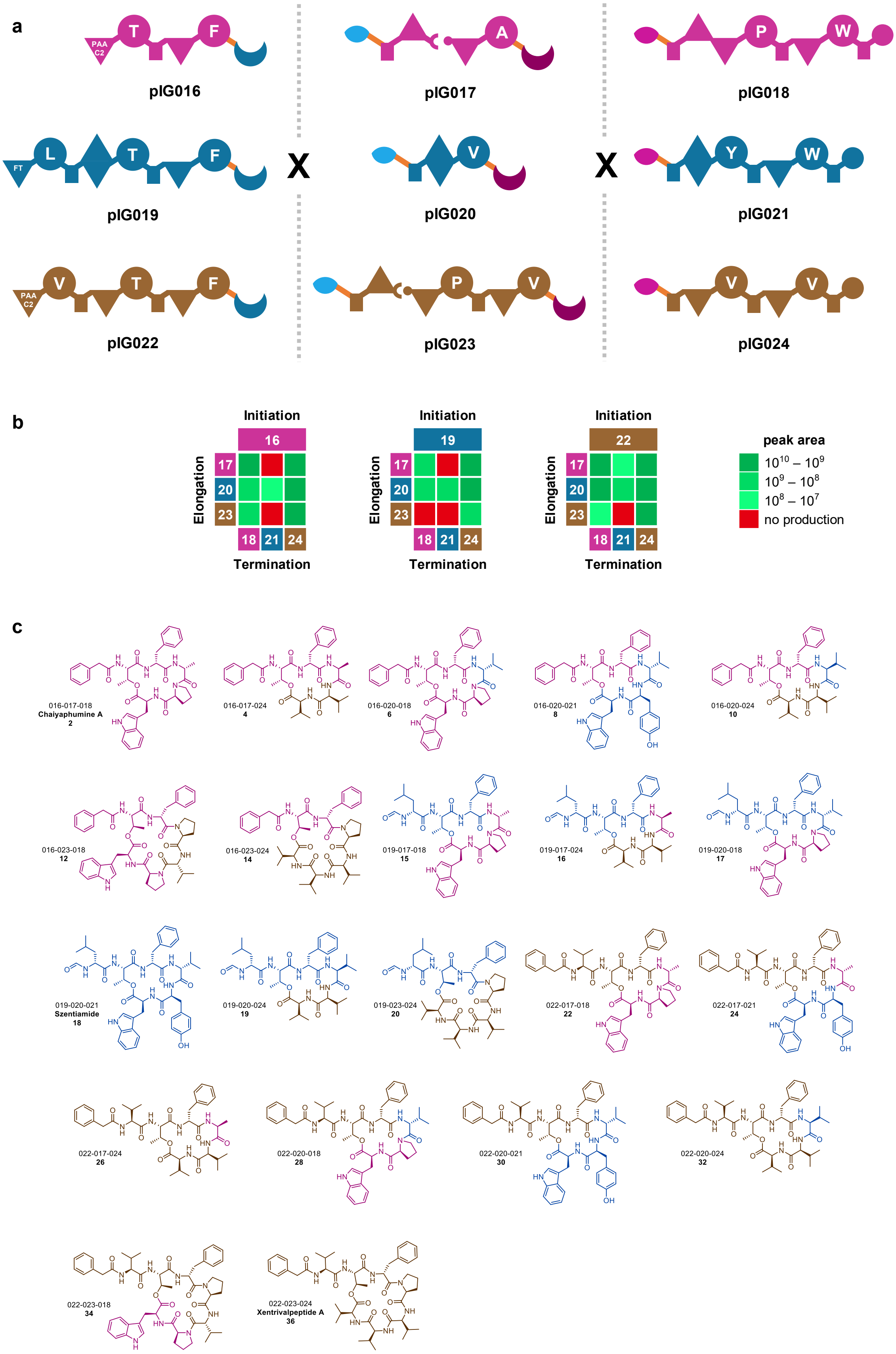

**Supplementary Figure 4 | Intein-mediated shuffling.** Initiation, elongation, and termination units from the Chaiyaphumine, Szentiamide, and Xentrivalpeptide NRPSs were combinatorially assembled using the two orthogonal split inteins gp41-8 and NrdJ-1. All corresponding chromatograms are shown in Supplementary Fig. 5.

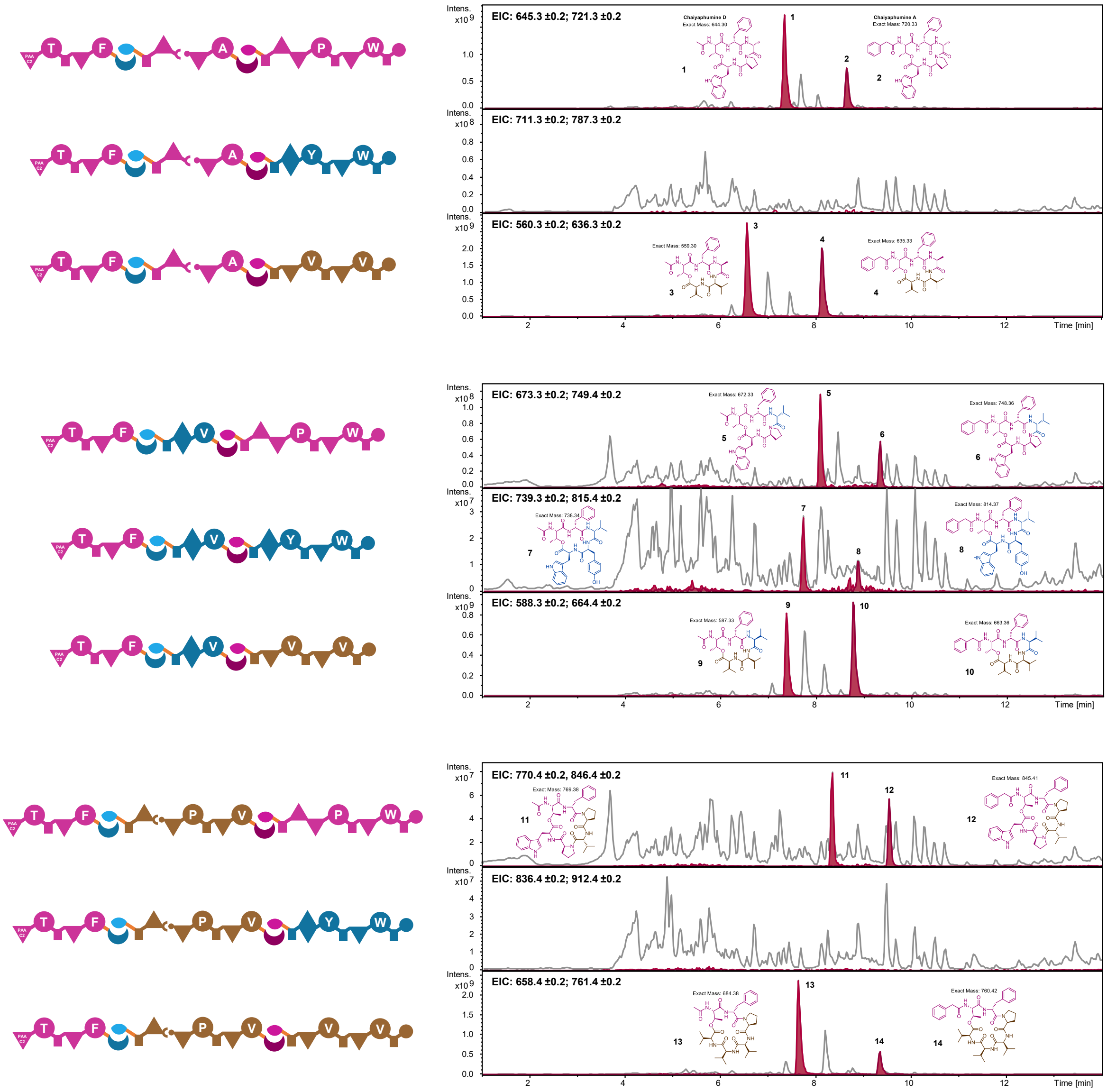

**Supplementary Figure 5 | Intein-mediated shuffling chromatograms.**

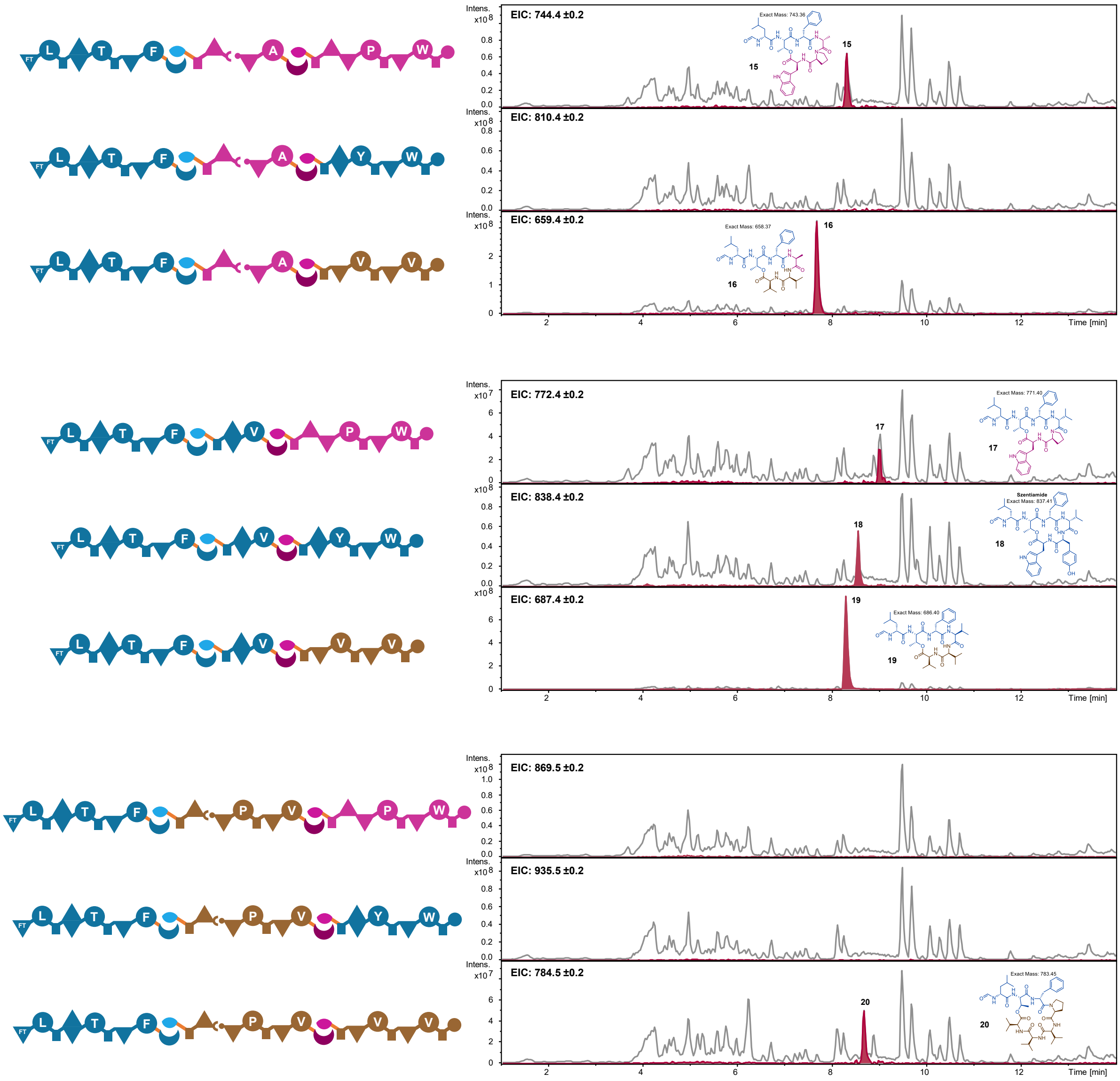

**Supplementary Figure 5 (continued) | Intein shuffling chromatograms.**

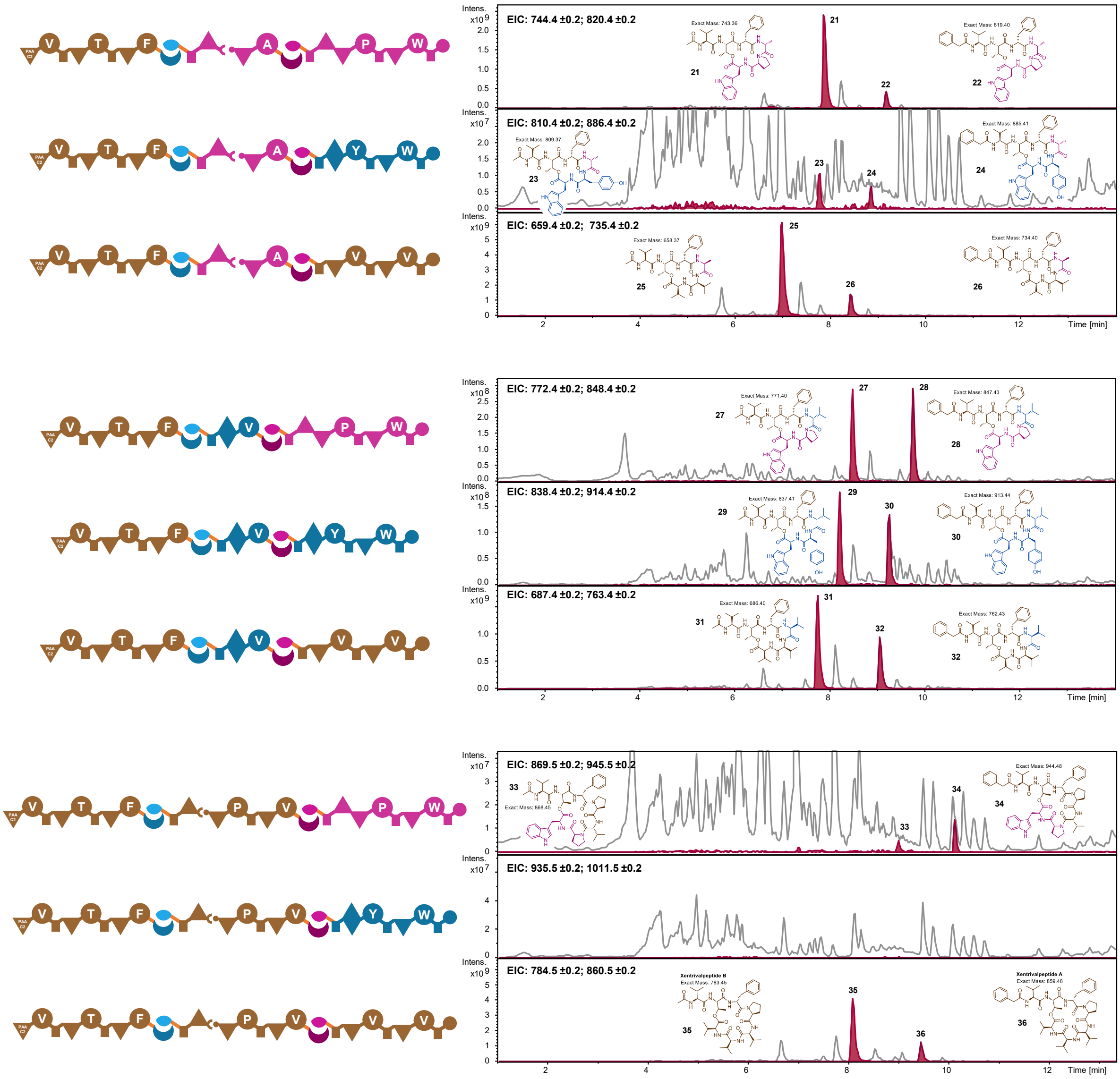

**Supplementary Figure 5 (continued) | Intein shuffling chromatograms.**

**a**

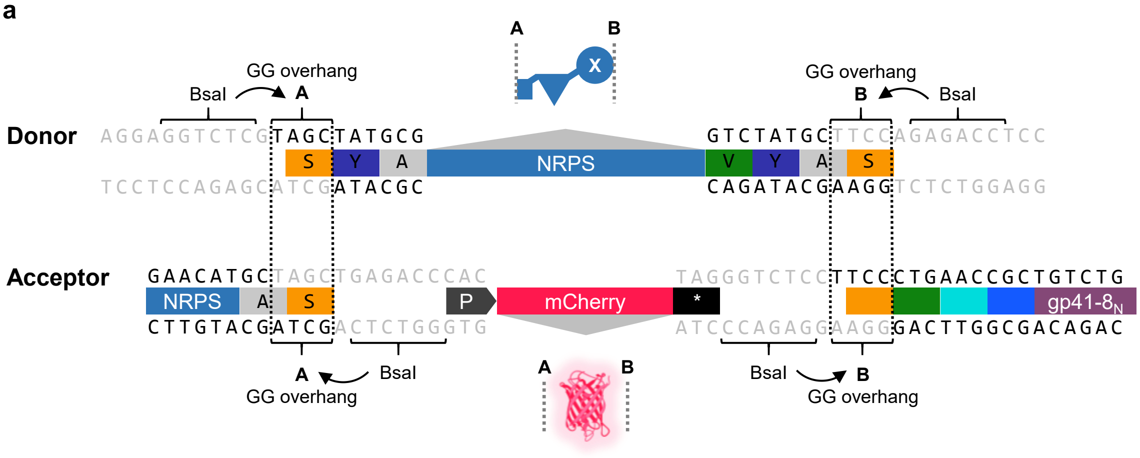

**b**

**Codons of *E. Coli***

| Ala | Ser |
|---|---|
| GCG | AGC |
| GCC | TCG |
| GCA | TCA |
| GCT | AGT |
| | TCT |
| | TCC |

**Possible Overhangs**

| | Ala | Ser | Overhang | GG bp |
|---|---|---|---|---|
| 1 | GC**G** | **AGC** | | GAGC |
| 2 | GC**G** | **TCG** | **D** | GTCG |
| 3 | GC**G** | **TCA** | | GTCA |
| 4 | GC**G** | **AGT** | **E** | GAGT |
| 5 | GC**G** | **TCT** | **F** | GTCT |
| 6 | GC**G** | **TCC** | | GTCC |
| 7 | GC**C** | **AGC** | | CAGC |
| 8 | GC**C** | **TCG** | | CTCG |
| 9 | GC**C** | **TCA** | | CTCA |
| 10 | GC**C** | **AGT** | | CAGT |
| 11 | GC**C** | **TCT** | **C** | CTCT |
| 12 | GC**C** | **TCC** | | CTCC |
| 13 | GC**A** | **AGC** | | AAGC |
| 14 | GC**A** | **TCG** | | ATCG |
| - | GC**A** | **TCA** | | comp. of **T** |
| 15 | GC**A** | **AGT** | | AAGT |
| 16 | GC**A** | **TCT** | | ATCT |
| 17 | GC**A** | **TCC** | | ATCC |
| 18 | GC**T** | **AGC** | **A** | TAGC |
| 19 | GC**T** | **TCG** | **D** | TTCG |
| 20 | GC**T** | **TCA** | | TTCA |
| 21 | GC**T** | **AGT** | | TAGT |
| 22 | GC**T** | **TCT** | | TTCT |
| 23 | GC**T** | **TCC** | **B** | TTCC |
| Starter | NN**A** | **ATG** | **S** | AATG |
| Termination | NN**T** | **GAT** | **T** | TGAT |

**Ligation Frequency Matrix**

| | | S | | T | | E | | F | | C | | A | | D | | B | |
|---|---|---|---|---|---|---|---|---|---|---|---|---|---|---|---|---|---|
| | | AATG | CATT | TGAT | ATCA | GAGT | ACTC | GTCT | AGAC | CTCT | AGAG | TAGC | GCTA | TTCG | CGAA | TTCC | GGAA |
| **S** | AATG | 0 | 307 | 0 | 0 | 0 | 0 | 0 | 0 | 0 | 0 | 0 | 0 | 0 | 0 | 0 | 0 |
| | CATT | 307 | 0 | 0 | 0 | 0 | 0 | 0 | 0 | 0 | 0 | 0 | 0 | 0 | 0 | 0 | 0 |
| **T** | TGAT | 0 | 0 | 0 | 271 | 0 | 0 | 1 | 0 | 0 | 0 | 0 | 0 | 0 | 0 | 0 | 0 |
| | ATCA | 0 | 0 | 271 | 0 | 0 | 0 | 0 | 0 | 0 | 0 | 0 | 0 | 0 | 0 | 0 | 0 |
| **E** | GAGT | 0 | 0 | 0 | 0 | 0 | 249 | 0 | 0 | 0 | 0 | 0 | 0 | 0 | 0 | 0 | 0 |
| | ACTC | 0 | 0 | 0 | 0 | 249 | 0 | 0 | 0 | 0 | 0 | 0 | 0 | 0 | 0 | 0 | 0 |
| **F** | GTCT | 0 | 0 | 1 | 0 | 0 | 0 | 0 | 243 | 0 | 4 | 0 | 0 | 0 | 0 | 0 | 0 |
| | AGAC | 0 | 0 | 0 | 0 | 0 | 0 | 243 | 0 | 1 | 0 | 0 | 0 | 0 | 0 | 0 | 0 |
| **C** | CTCT | 0 | 0 | 0 | 0 | 0 | 0 | 0 | 1 | 0 | 277 | 0 | 0 | 0 | 0 | 0 | 0 |
| | AGAG | 0 | 0 | 0 | 0 | 0 | 0 | 4 | 0 | 277 | 0 | 0 | 0 | 0 | 0 | 0 | 0 |
| **A** | TAGC | 0 | 0 | 0 | 0 | 0 | 0 | 0 | 0 | 0 | 0 | 0 | 259 | 0 | 0 | 0 | 0 |
| | GCTA | 0 | 0 | 0 | 0 | 0 | 0 | 0 | 0 | 0 | 0 | 259 | 0 | 0 | 0 | 0 | 0 |
| **D** | TTCG | 0 | 0 | 0 | 0 | 0 | 0 | 0 | 0 | 0 | 0 | 0 | 0 | 0 | 322 | 0 | 1 |
| | CGAA | 0 | 0 | 0 | 0 | 0 | 0 | 0 | 0 | 0 | 0 | 0 | 0 | 322 | 0 | 0 | 0 |
| **B** | TTCC | 0 | 0 | 0 | 0 | 0 | 0 | 0 | 0 | 0 | 0 | 0 | 0 | 0 | 0 | 0 | 351 |
| | GGAA | 0 | 0 | 0 | 0 | 0 | 0 | 0 | 0 | 0 | 0 | 0 | 0 | 1 | 0 | 351 | 0 |

97% estimated ligation fidelity
based on NEBridge Ligase Fidelity V1.0
https://ligasefidelity.neb.com/viewset/run.cgi

**Supplementary Figure 6 | Golden Gate overhangs.**

**a**

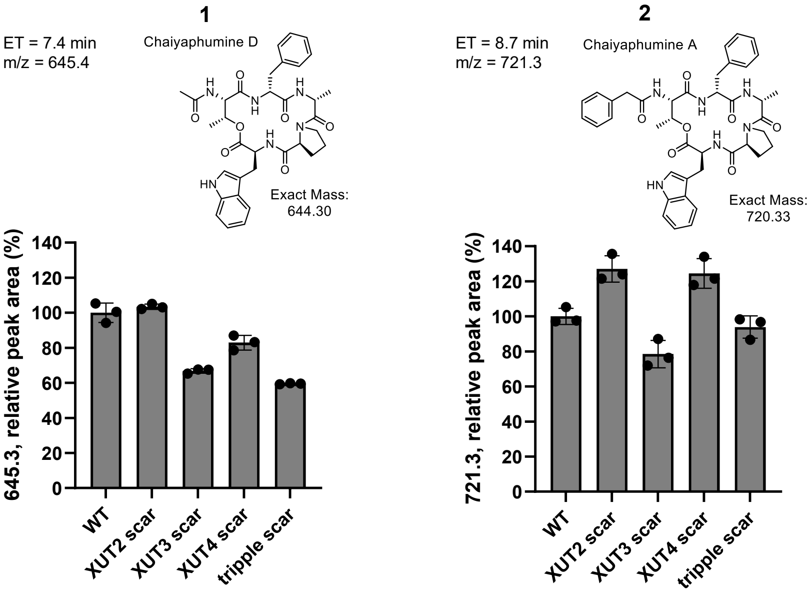

**b**

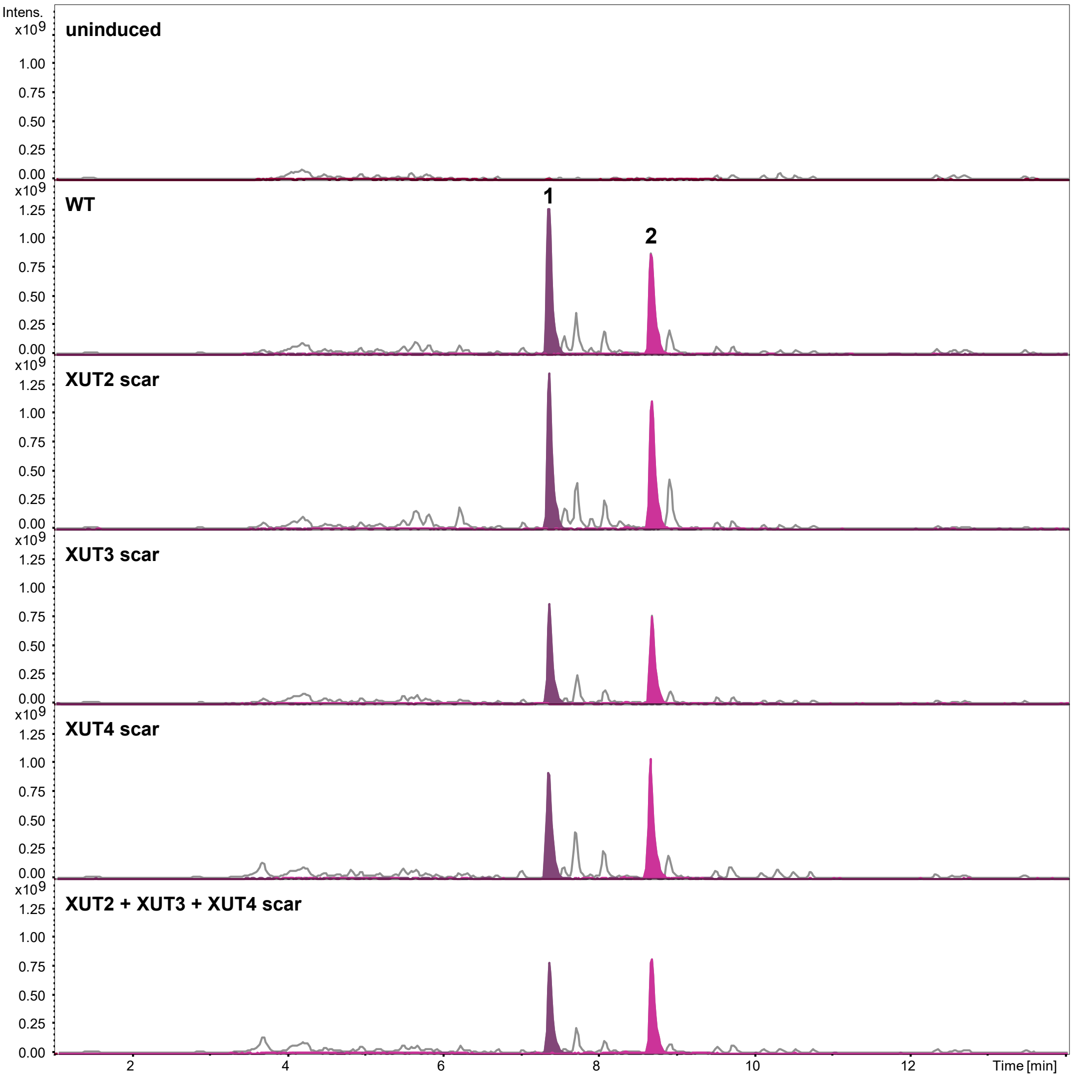

**Supplementary Figure 7 | Scar controls.**

**Chaiyaphumine** | *Xenorhabdus sp.* PB61.4 | pIG063, pIG037, pIG066

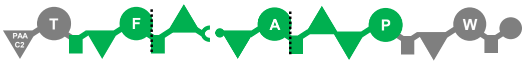

Chaiyaphumine A

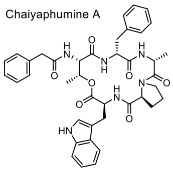

**Xenoamicin** | *X. khoisanae* | pIG038

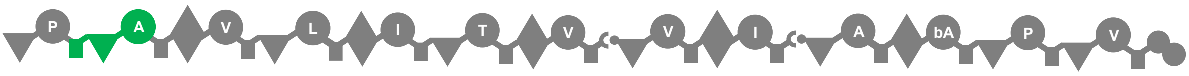

**Fritayylide** | *X. mauleonii* | pIG047

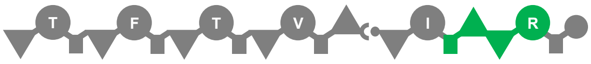

**Bicornutin derivative** | *X. cabanillasii* JM26 | pIG040, pIG039

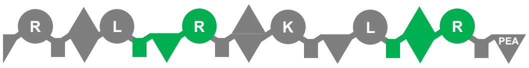

Bicornutin derivative

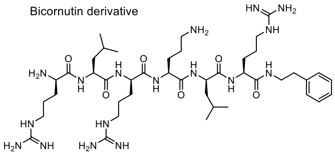

**Fabclavine** | *X. cabanillasii* JM26 | pIG041

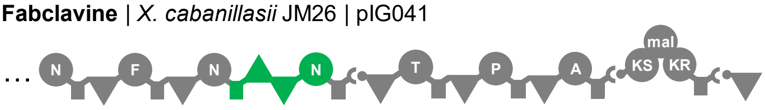

**Fabclavine** | *X. innexi* | pIG042

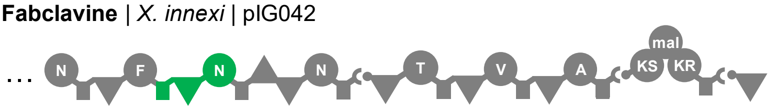

**Unknown** | *X. khoisanae* | pIG043

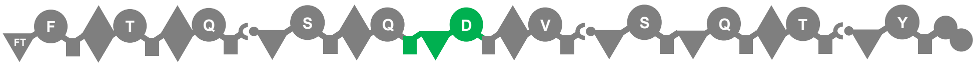

**Xenematide** | *X. nematophila* | pIG044

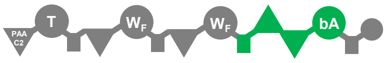

Xenematide A

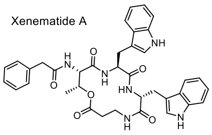

**Fitayylide** | *X. innexi* | pIG045, pIG076

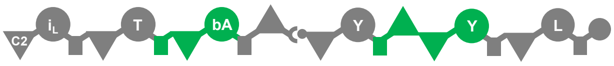

Fitayylide

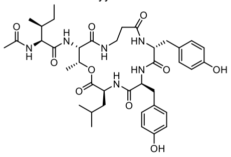

**Unknown** | *P. kayaii* | pIG046

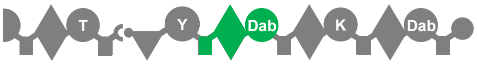

**Unknown** | *X. mauleonii* | pIG048

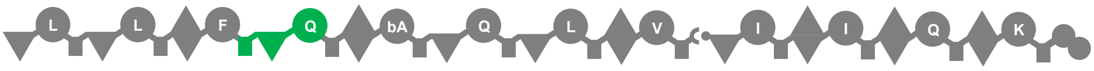

**Supplementary Figure 8 | Source BGCs.**

**Intraszentin / Xenolindicin** | *P. tharcensis* | pIG049

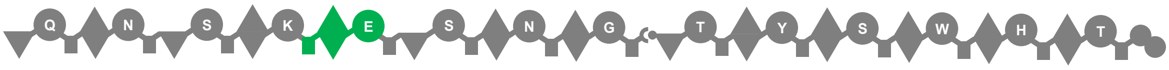

**Unknown** | *X. beddingii* | pIG050

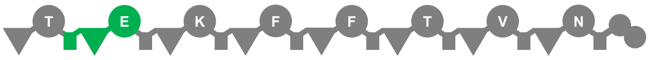

**Intraszentin / Xenolindicin** | *X. szentirmaii* | pIG051

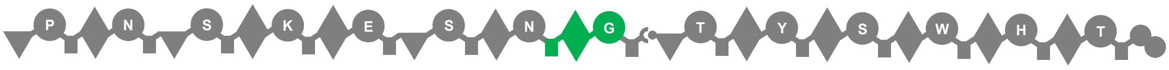

**Intraszentin / Xenolindicin** | *X. miranensis* | pIG053

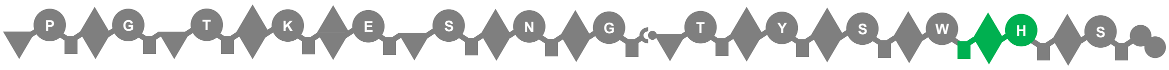

**Xenobactin** | *Xenorhabdus* KK7.4 | pIG071, pIG055

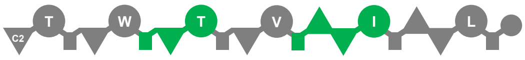

Xenobactin

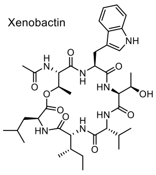

**unknown** | *Xenorhabdus* KK7.4 | pIG068, pIG056

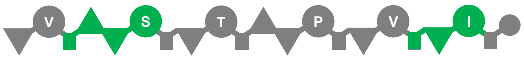

**Taxlllaide derivative** | *X. cabanillasii* JM26 | pIG057

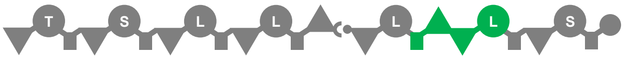

Taxlllaid derivative

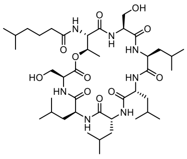

**Unknown** | *P. luminescens* IT4.1 | pIG059

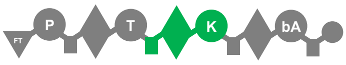

**PAX peptide** | *X. hominickii* | pIG060

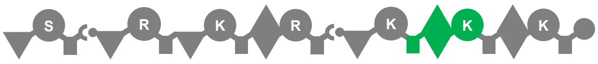

PAX peptide

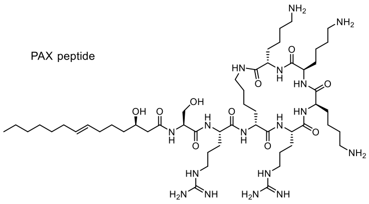

**PAX peptide** | *X. mauleonii* | pIG061

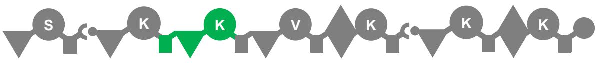

**Unknown** | *X. mauleonii* | pIG062

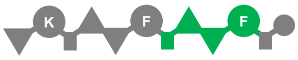

**Supplementary Figure 8 (continued) | Source BGCs.**

**GameXPeptide** | *P. laumondii* TTO1 | pIG064

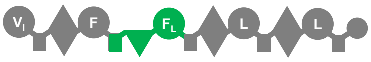

GameXPeptide A

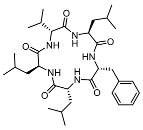

**Xenoamicin** | *X. nematophila* | pIG067

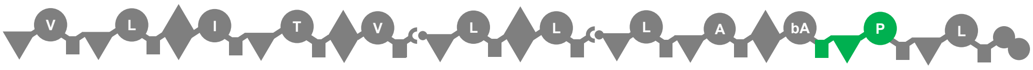

**Unknown** | P. *temperata* K122 | pIG070

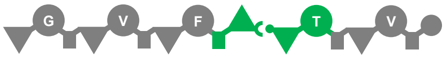

**Chaiyaphumine derivative** | *X. hominickii* | pIG079, pIG073

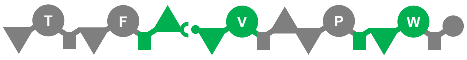

Chaiyaphumine derivative

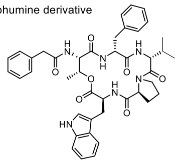

**Xenoprotide** | *Xenorhabdus* KJ12.1 | pIG074

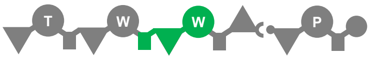

Xeneprotide A

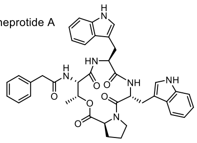

**Xenoprotide derivative** | *X. stockiae* | pIG077

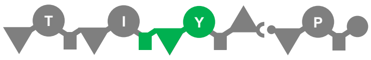

Xenoprotide derivative

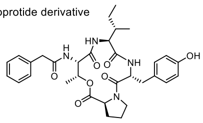

**Xentrivalpeptide** | *Xenorhabdus* KK7.4 | pIG080

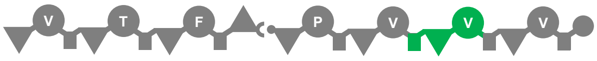

Xentrivalpeptide A

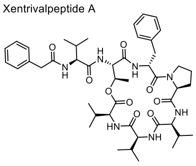

**Supplementary Figure 8 (continued) | Source BGCs.**

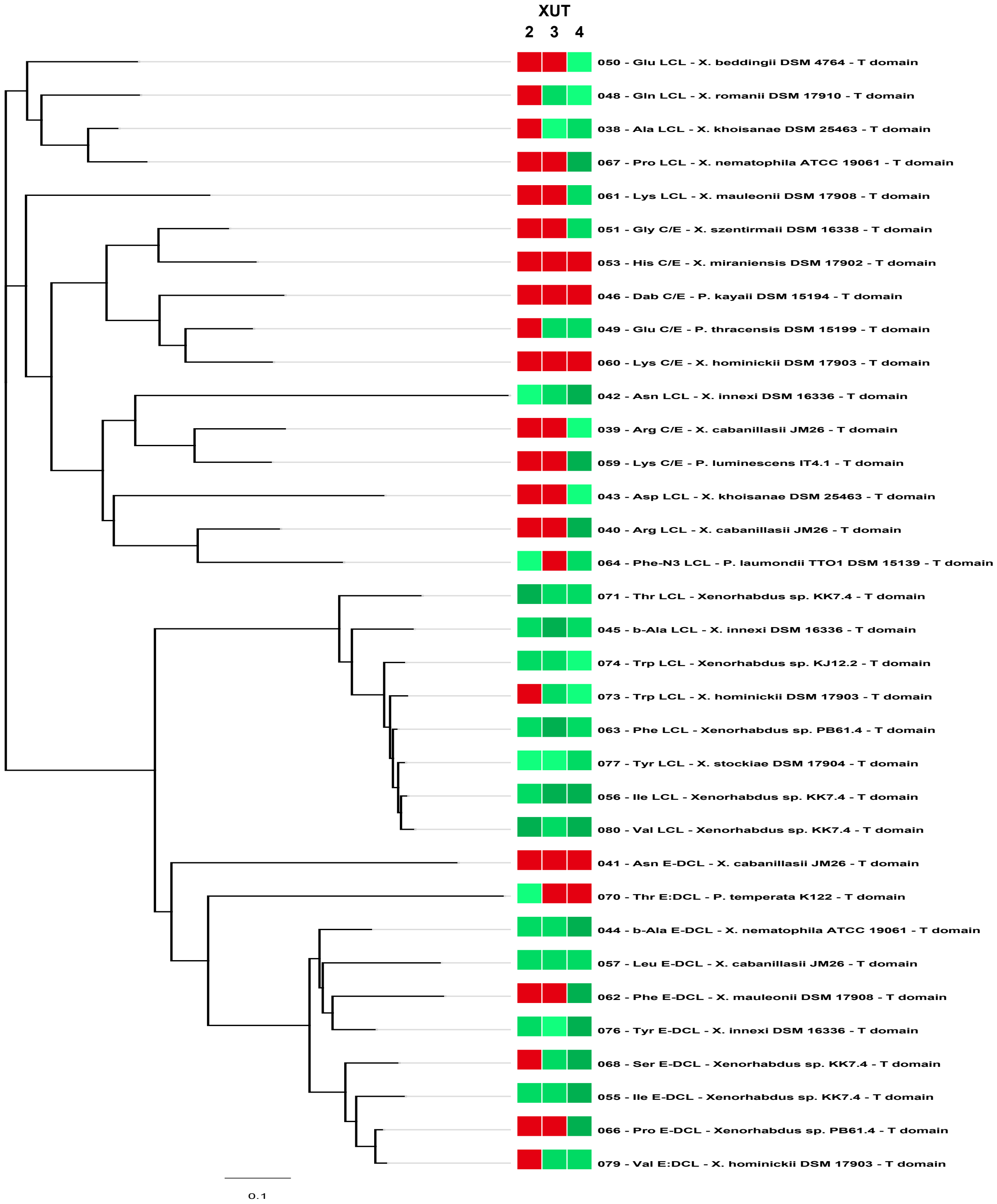

**Supplementary Figure 9 | T domain tree.**

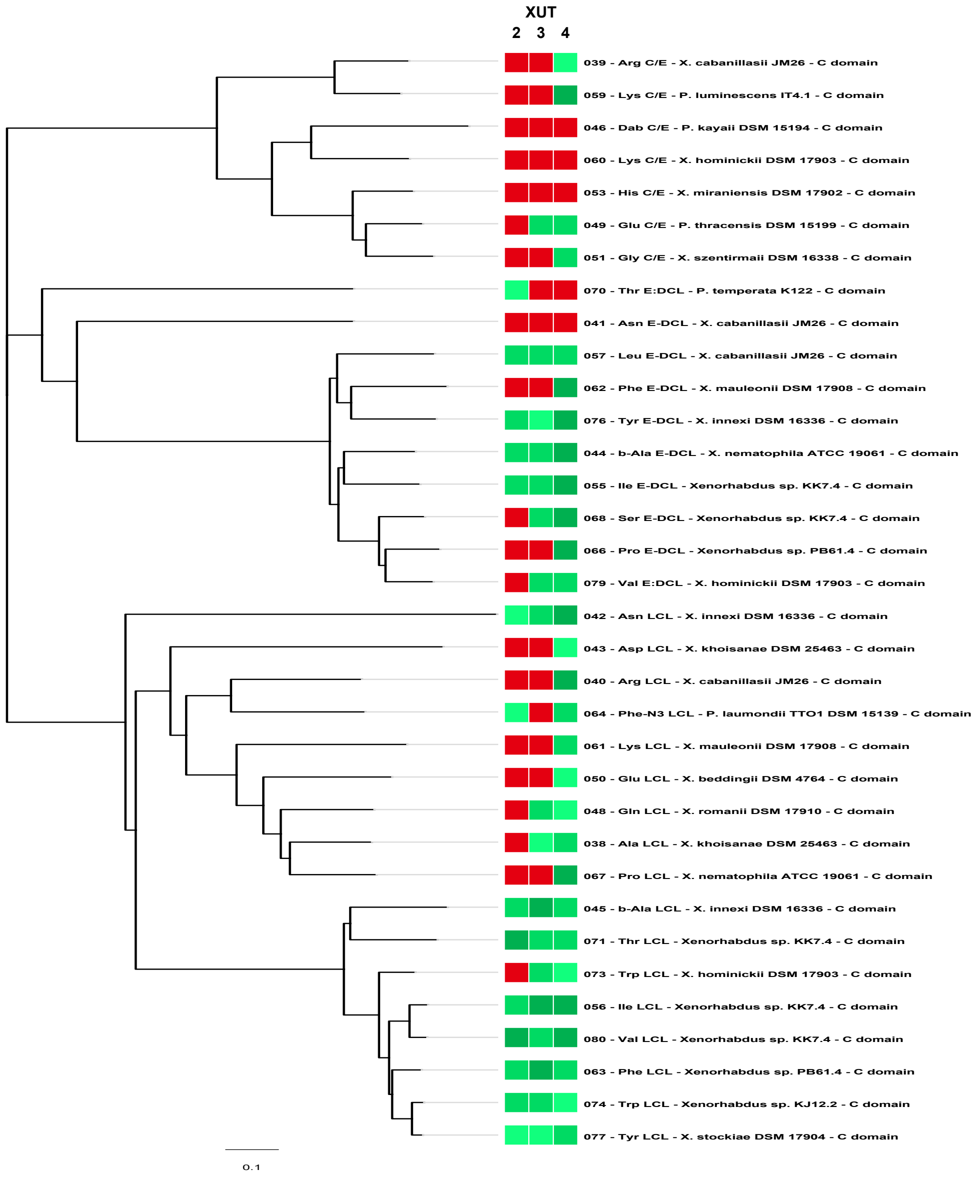

**Supplementary Figure 10 | C domain tree.**

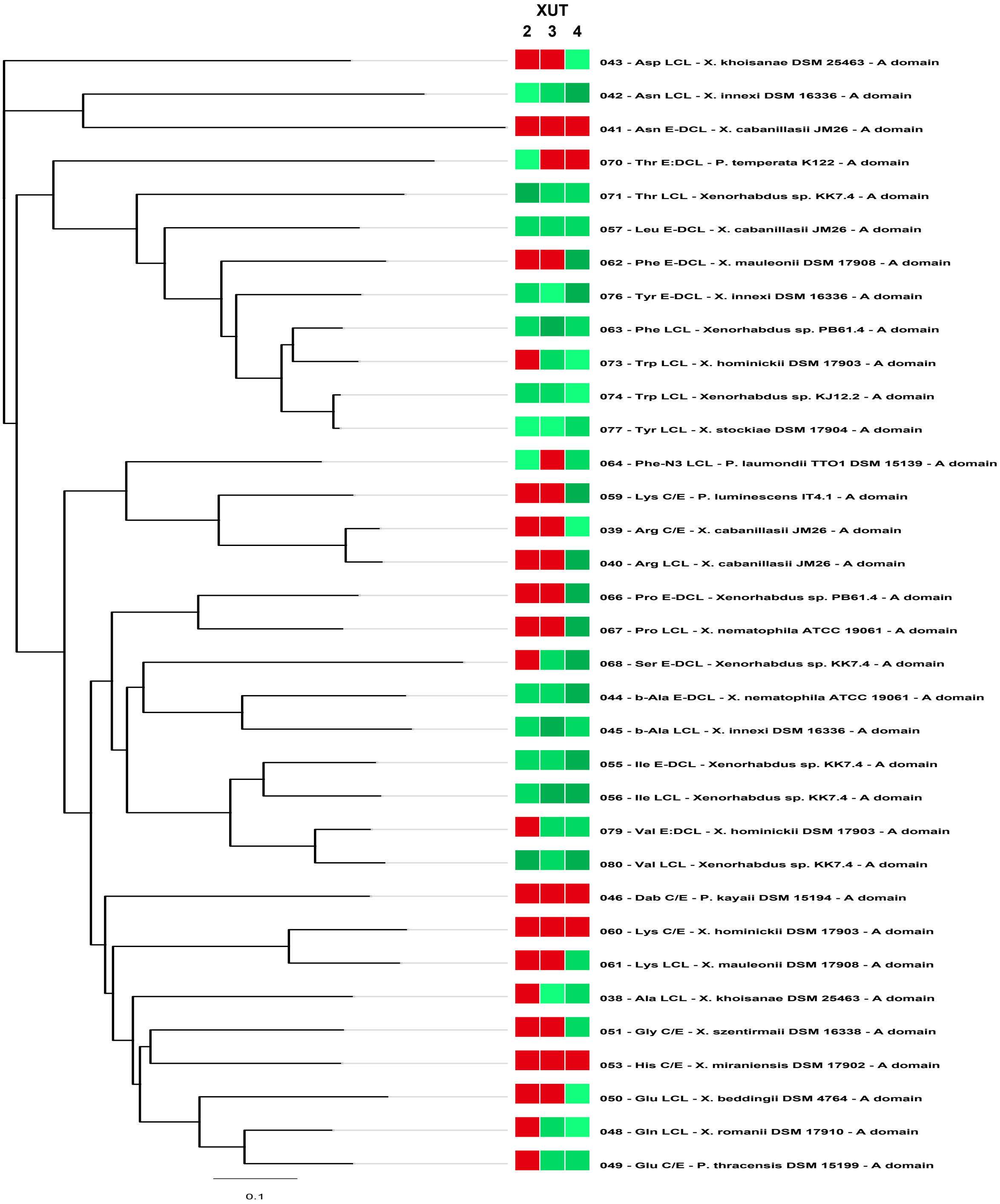

**Supplementary Figure 11 | A domain tree.**

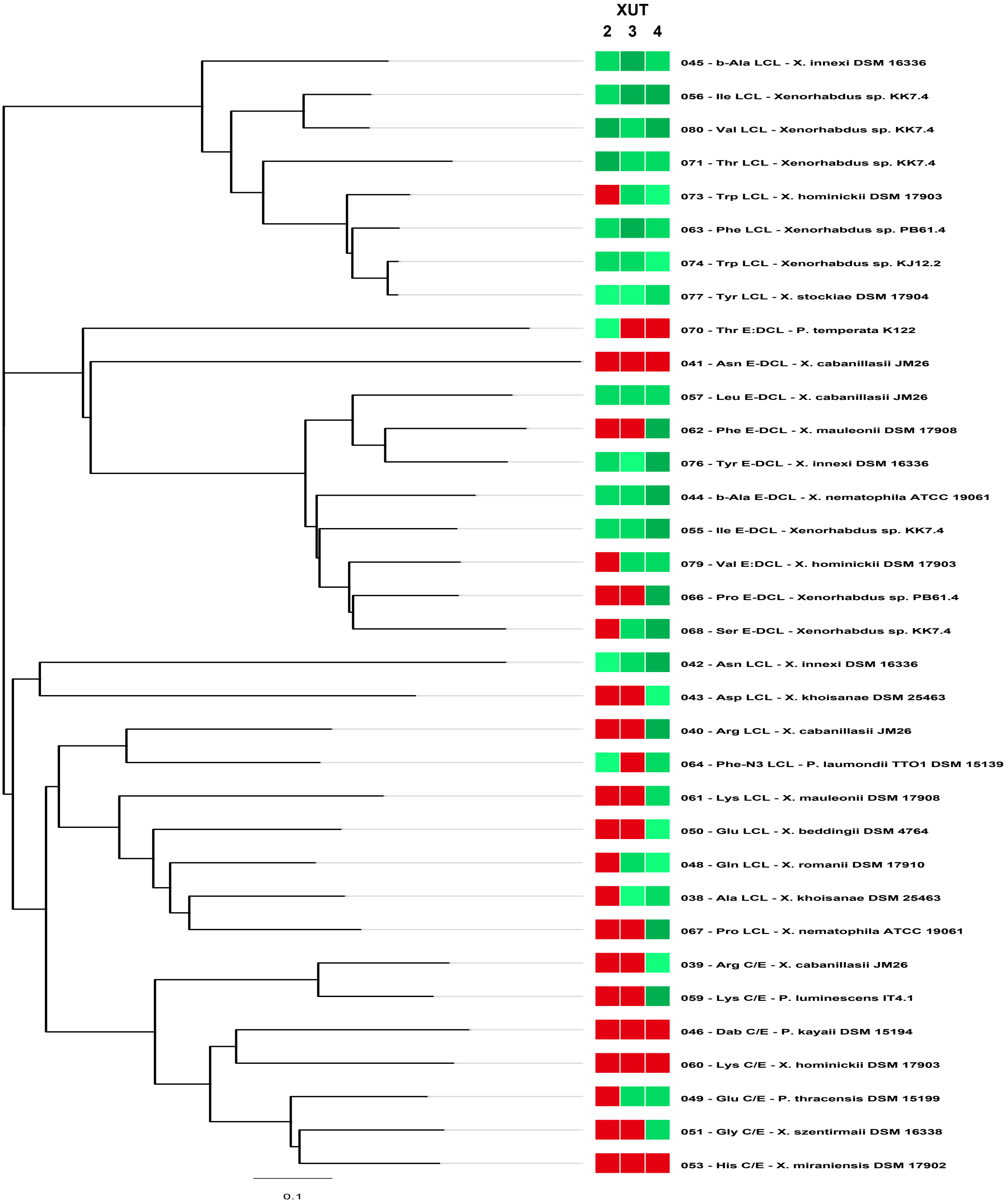

**Supplementary Figure 12 | TCA tridomain tree.**

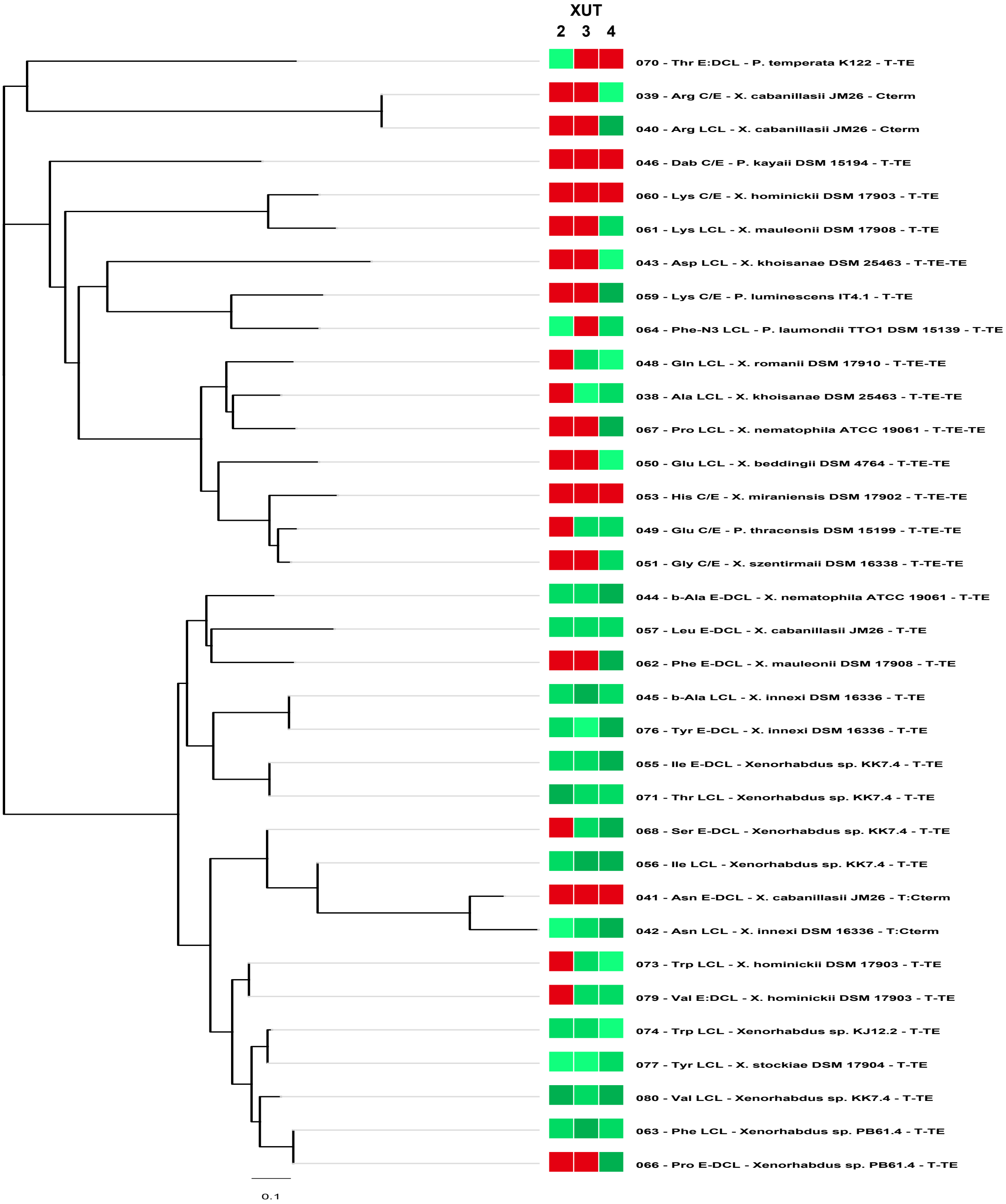

**Supplementary Figure 13 | TE domain tree.**

**a**

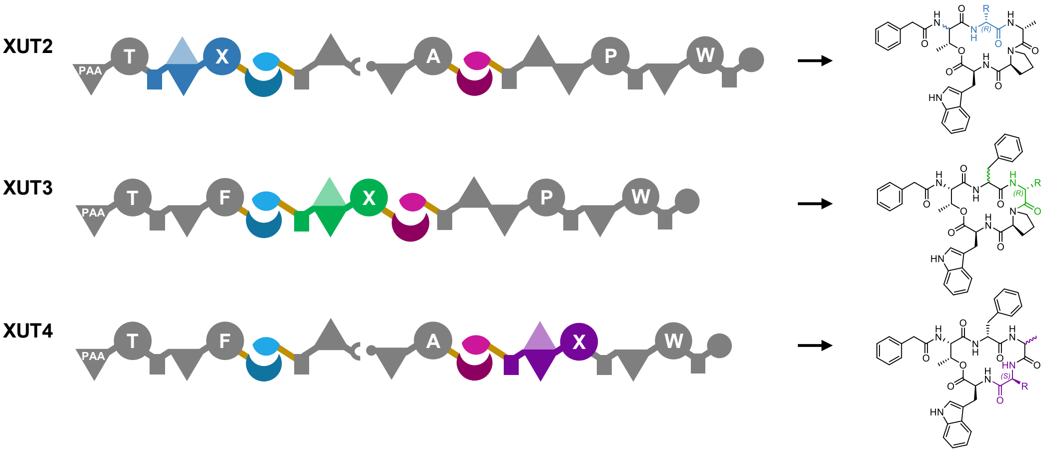

**b**

| | Architecture | | Source organsism | Natural product | Source | XUT | | |
|---|---|---|---|---|---|---|---|---|
| **#** | **C dom** | **A dom** | | | **XUT** | **2** | **3** | **4** |
| **037** | **E-DCL** | **Ala** | *Xenorhabdus* PB61.4 | Chaiyaphumine | XUT3 | | | |
| **038** | **LCL** | **Ala** | *X. khoisanae* DSM 25463 | Xenoamicin | XUT2 | | | |
| **047** | **E-DCL** | **Arg** | *X. mauleonii* DSM 17908 | Fitayylide derivative | XUT6 | | | |
| **039** | **CE** | **Arg** | *X. cabanillasii* JM26 | Bicornitin derivative | XUT6 | | | |
| **040** | **LCL** | **Arg** | *X. cabanillasii* JM26 | Bicornitin derivative | XUT3 | | | |
| **041** | **E-DCL** | **Asn** | *X. cabanillasii* JM26 | Fabclavine | XUT4 | | | |
| **042** | **LCL** | **Asn** | *X. innexi DSM* 16336 | Fabclavine | XUT3 | | | |
| **043** | **LCL** | **Asp** | *X. khoisanae* DSM 25463 | unknown | XUT6 | | | |
| **044** | **E-DCL** | **βAla** | *X. nematophila* ATCC 19061 | Xenematide | XUT4 | | | |
| **045** | **LCL** | **βAla** | *X. innexi* DSM 16336 | Fitayylide | XUT3 | | | |
| **046** | **CE** | **Dab** | *P. kayaii* DSM 15194 | unknown | XUT3 | | | |
| **048** | **LCL** | **Gln** | *X. romanii* DSM 17910 | unknown | XUT4 | | | |
| **049** | **CE** | **Glu** | *P. temperata thracensis* DSM 15199 | Intraszentin / Xenolindicin | XUT5 | | | |
| **050** | **LCL** | **Glu** | *X. beddingii* DSM 4764 | unknown | XUT2 | | | |
| **051** | **CE** | **Gly** | *X. szentirmaii* DSM 16338 | Intraszentin / Xenolindicin | XUT8 | | | |
| **053** | **CE** | **His** | *X. miraniensis* DSM 17902 | Intraszentin / Xenolindicin | XUT13 | | | |
| **055** | **E-DCL** | **Ile** | *Xenorhabdus* KK7.4 | Xenobactin | XUT5 | | | |
| **056** | **LCL** | **Ile** | *Xenorhabdus* KK7.4 | unknown | XUT6 | | | |
| **057** | **E-DCL** | **Leu** | *X. cabanillasii* JM26 | Taxlllaide derivat | XUT6 | | | |
| **059** | **CE** | **Lys** | *P. luminescens* IT4.1 | unknown | XUT3 | | | |
| **060** | **CE** | **Lys** | *X. hominickii* DSM 17903 | PAX peptide | XUT6 | | | |
| **061** | **LCL** | **Lys** | *X. mauleonii* DSM 17908 | PAX peptide | XUT3 | | | |
| **062** | **E-DCL** | **Phe** | *X. mauleonii* DSM 17908 | Protegomycin derivative | XUT3 | | | |
| **063** | **LCL** | **Phe** | *Xenorhabdus* PB61.4 | Chaiyaphumine | XUT2 | | | |
| **064** | **LCL** | **Phe** | *P. laumondii* TT01 DSM 15139 | GxpS | XUT3 | | | |
| **066** | **E-DCL** | **Pro** | *Xenorhabdus* PB61.4 | Chaiyaphumine | XUT4 | | | |
| **067** | **LCL** | **Pro** | *X. nematophila* ATCC 19061 | Xenoamicin | XUT11 | | | |
| **068** | **E-DCL** | **Ser** | *Xenorhabdus* KK7.4 | unknown | XUT2 | | | |
| **070** | **E-DCL** | **Thr** | *P. temperata* K122 | unknown | XUT4 | | | |
| **071** | **LCL** | **Thr** | *Xenorhabdus* KK7.4 | Xenobactin | XUT3 | | | |
| **073** | **LCL** | **Trp** | *X. hominickii* DSM 17903 | Chaiyaphumine derivative | XUT5 | | | |
| **074** | **LCL** | **Trp** | *Xenorhabdus* KJ12.1 | Xenoprotide | XUT3 | | | |
| **076** | **E-DCL** | **Tyr** | *X. innexi* DSM 16336 | Fitayylide | XUT5 | | | |
| **077** | **LCL** | **Tyr** | *X. stockiae* DSM 17904 | Xenoprotide derivative | XUT3 | | | |
| **079** | **E-DCL** | **Val** | *X. hominickii* DSM 17903 | Chaiyaphumine derivative | XUT3 | | | |
| **080** | **LCL** | **Val** | *Xenorhabdus* KK7.4 | Xentivialpeptide | XUT6 | | | |

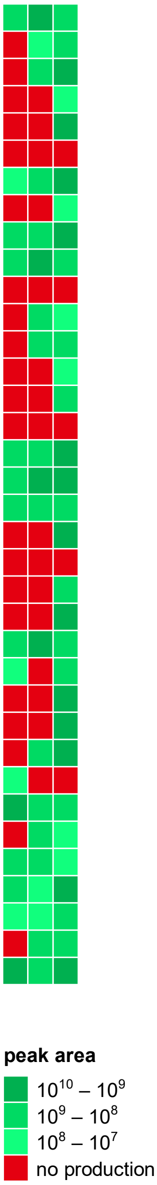

**Supplementary Figure 14 | Single-exchange NRPS.** All corresponding chromatograms are shown in Supplementary Fig. 15.

**c**

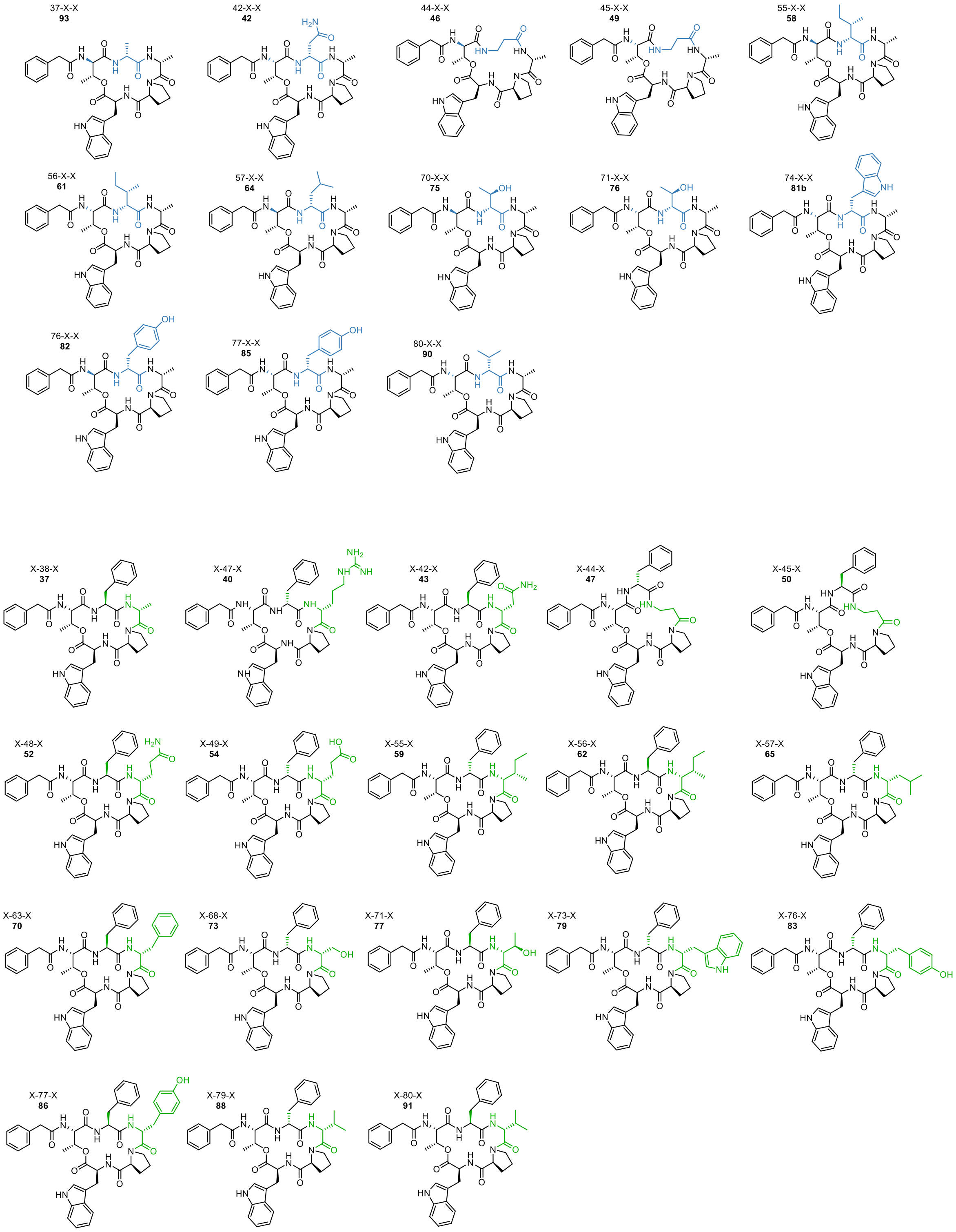

**Supplementary Figure 14 (continued) | Single-exchange NRPS.**

**c**

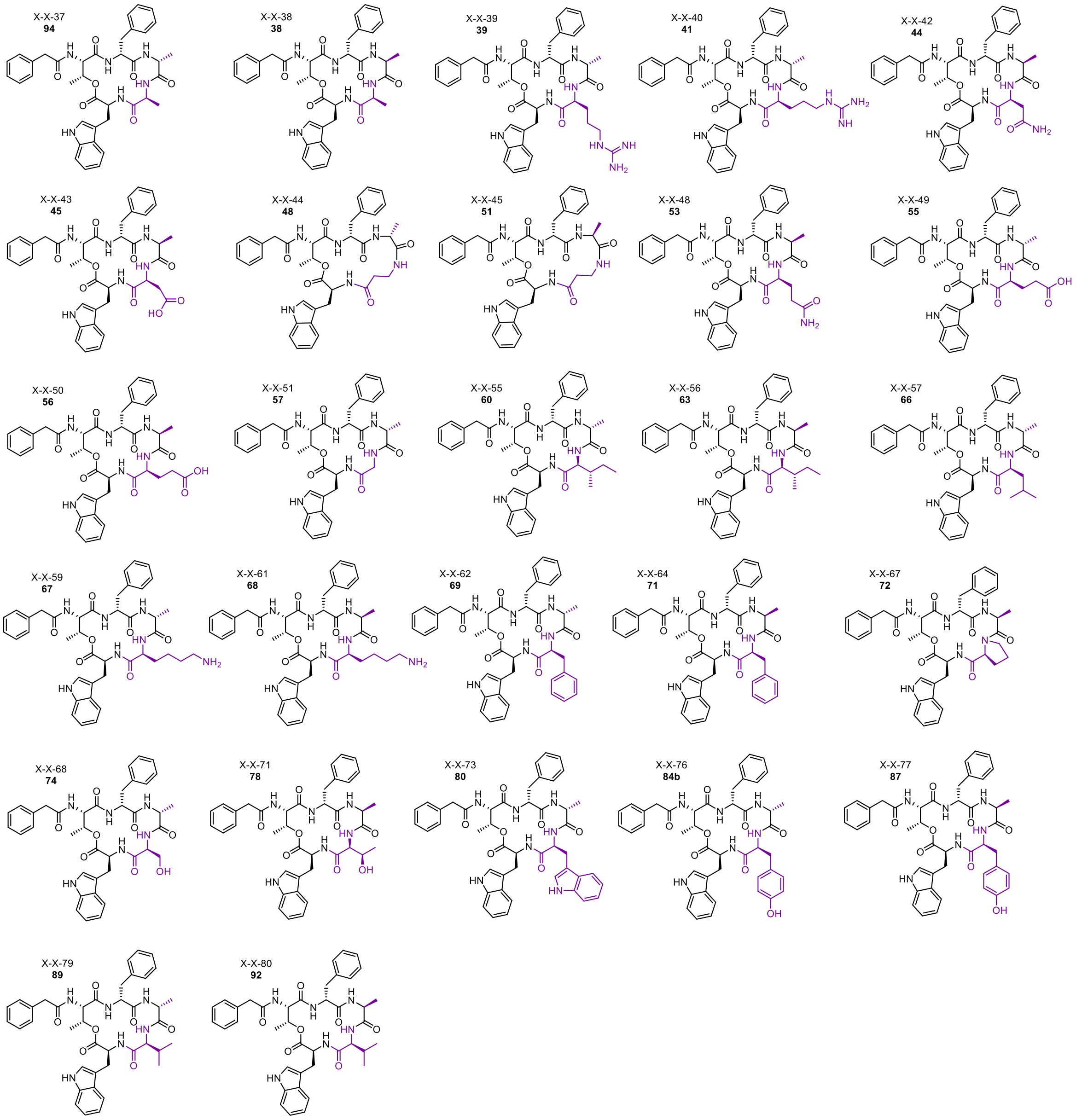

**Supplementary Figure 14 (continued) | Single-exchange NRPS.**

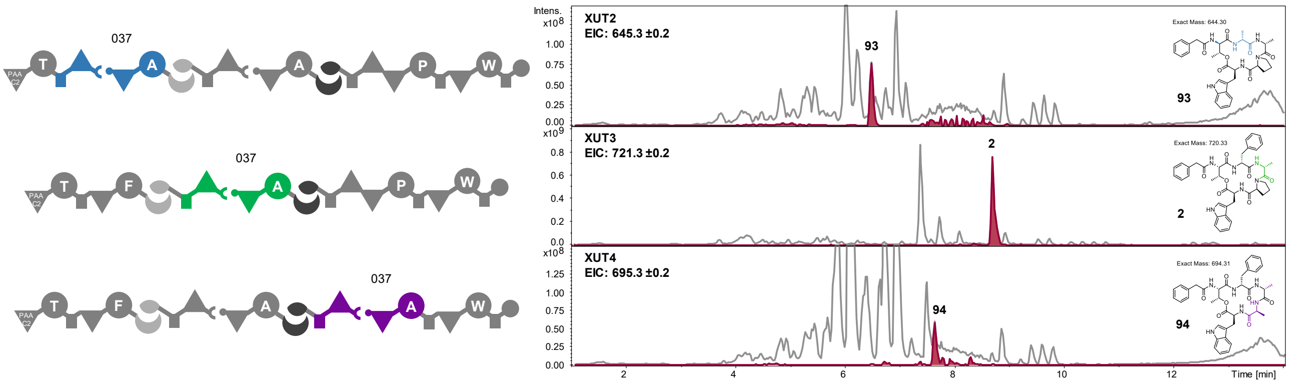

**Supplementary Figure 15 | Single-exchange NRPS chromatograms.**

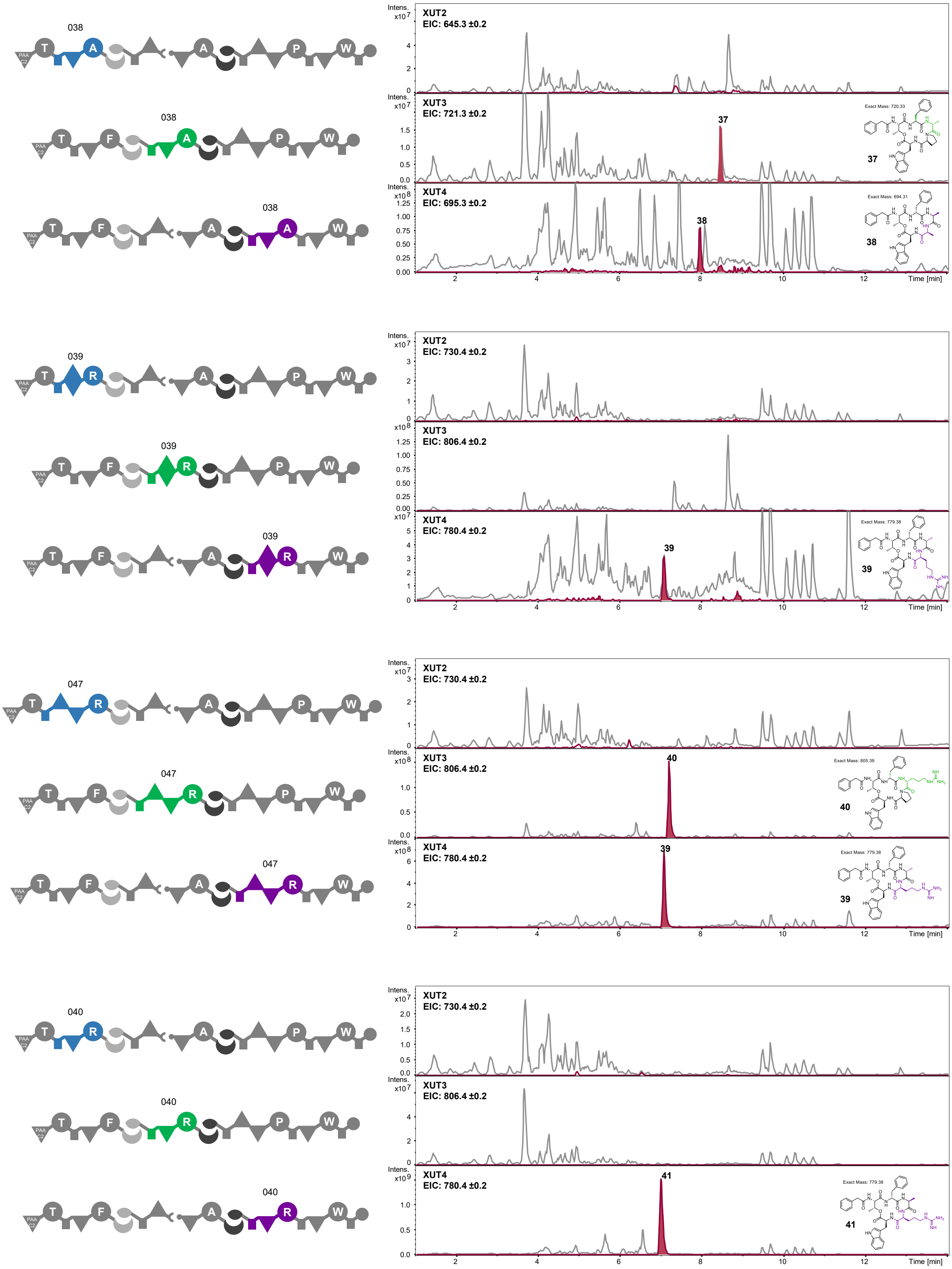

**Supplementary Figure 15 (continued) | Single-exchange NRPS chromatograms.**

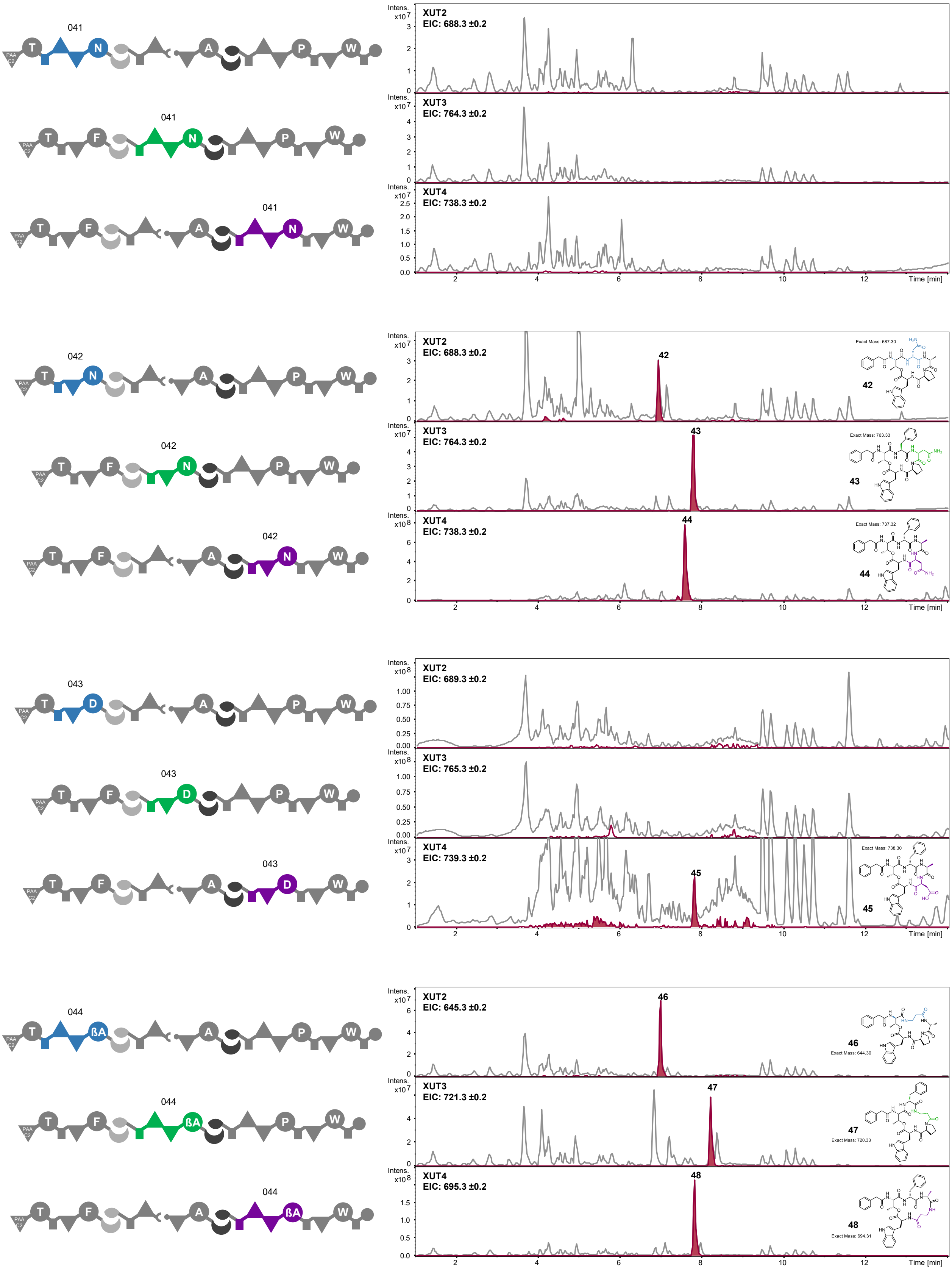

**Supplementary Figure 15 (continued) | Single-exchange NRPS chromatograms.**

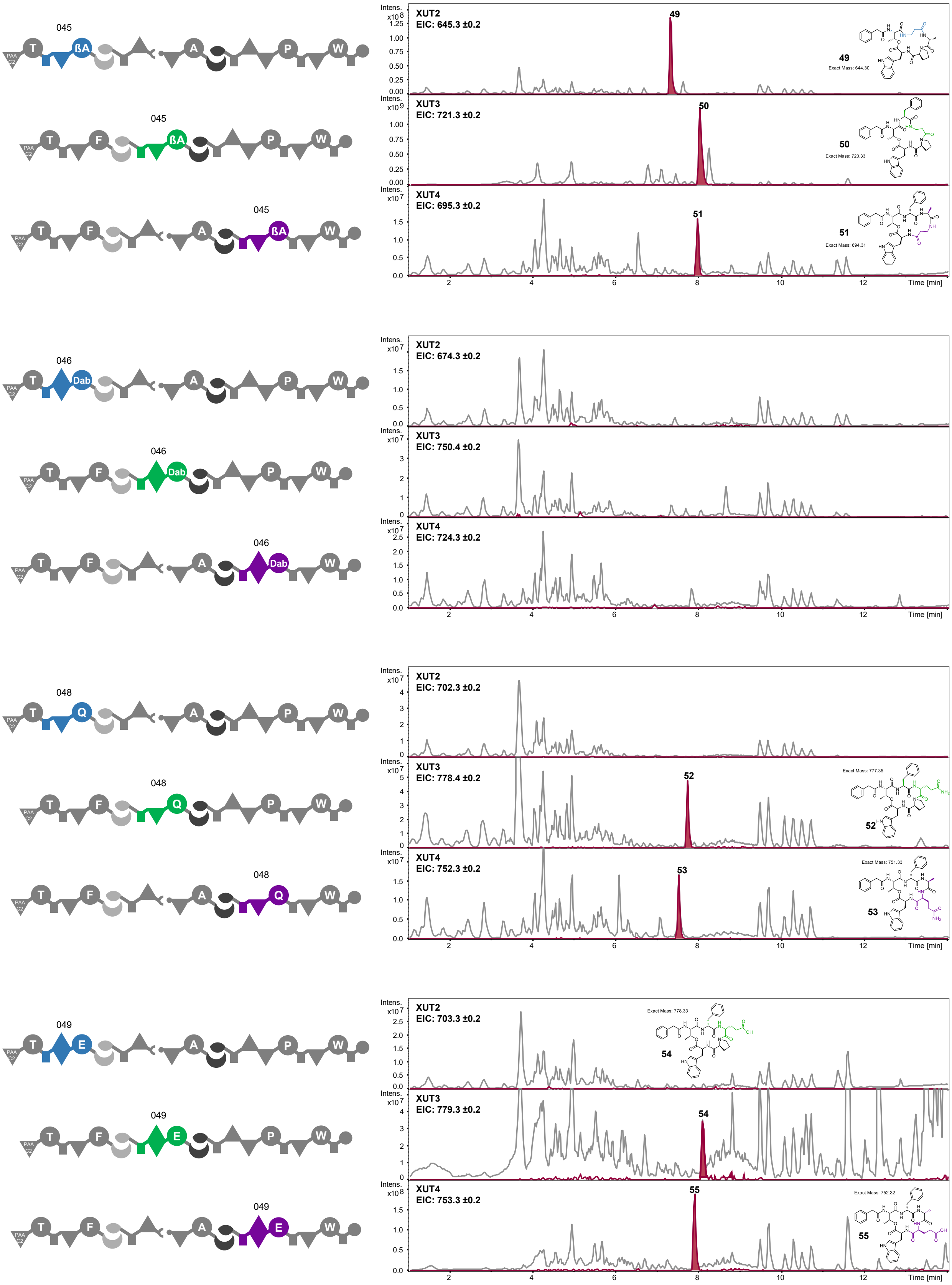

**Supplementary Figure 15 (continued) | Single-exchange NRPS chromatograms.**

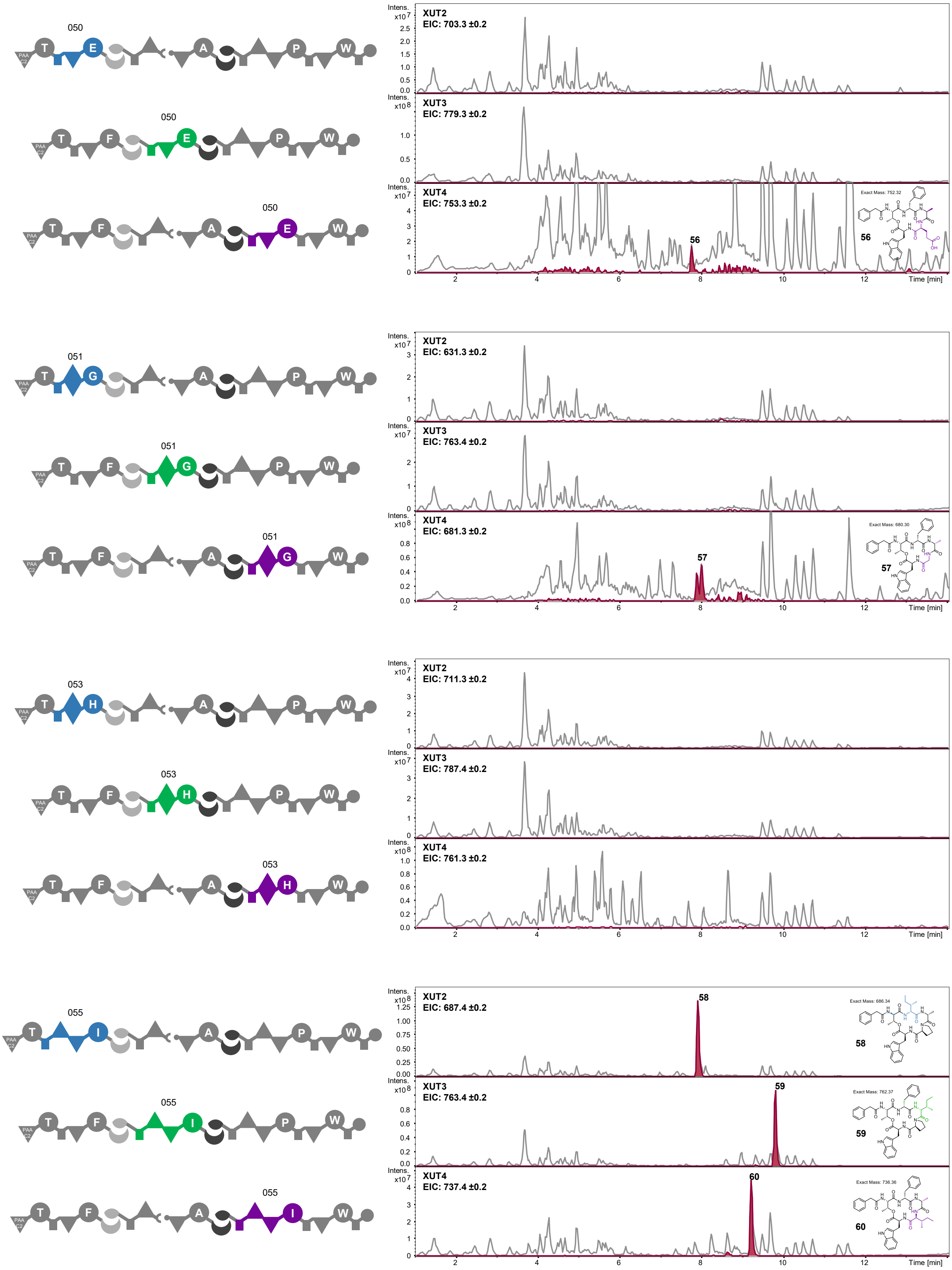

**Supplementary Figure 15 (continued) | Single-exchange NRPS chromatograms.**

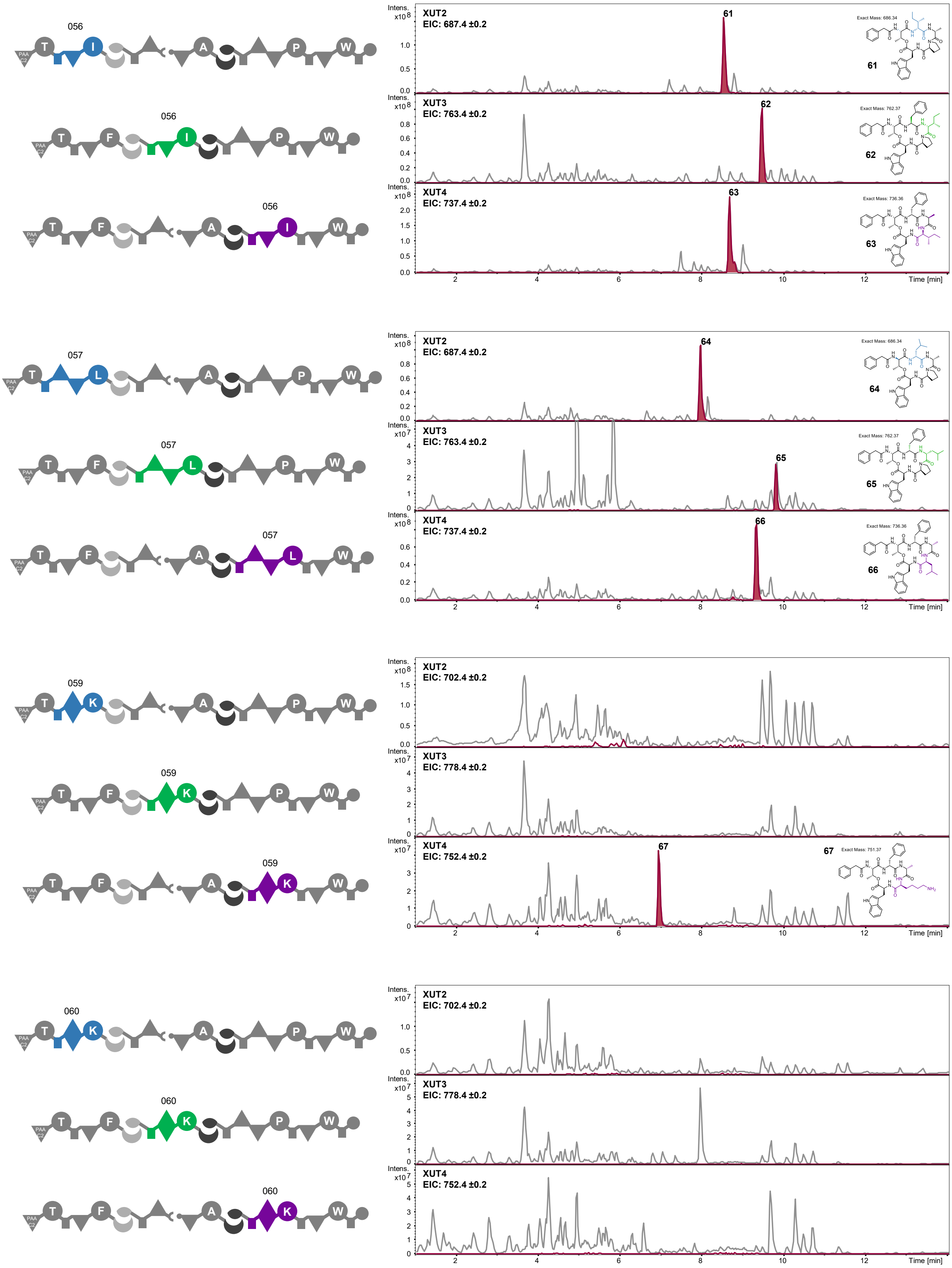

**Supplementary Figure 15 (continued) | Single-exchange NRPS chromatograms.**

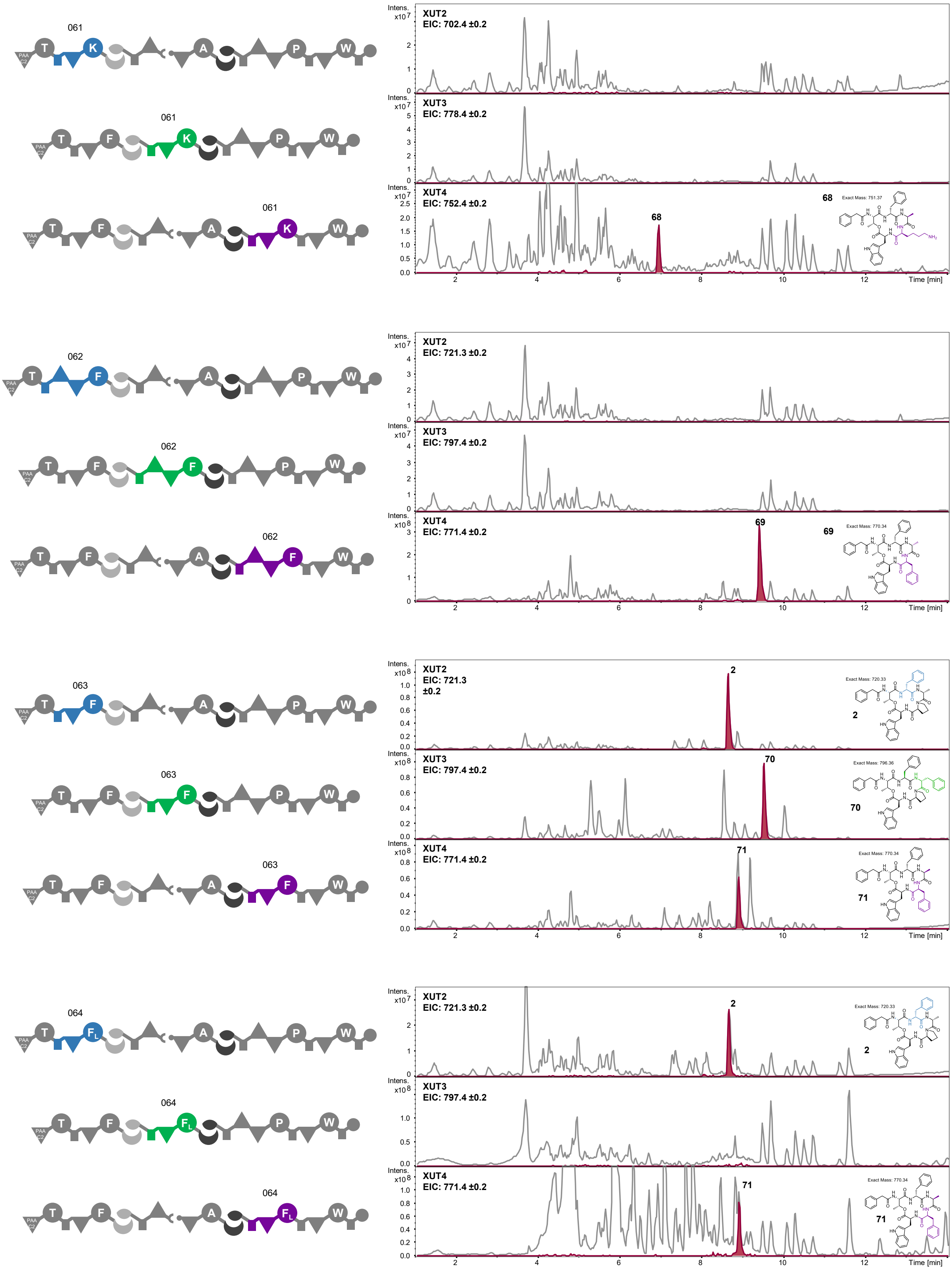

**Supplementary Figure 15 (continued) | Single-exchange NRPS chromatograms.**

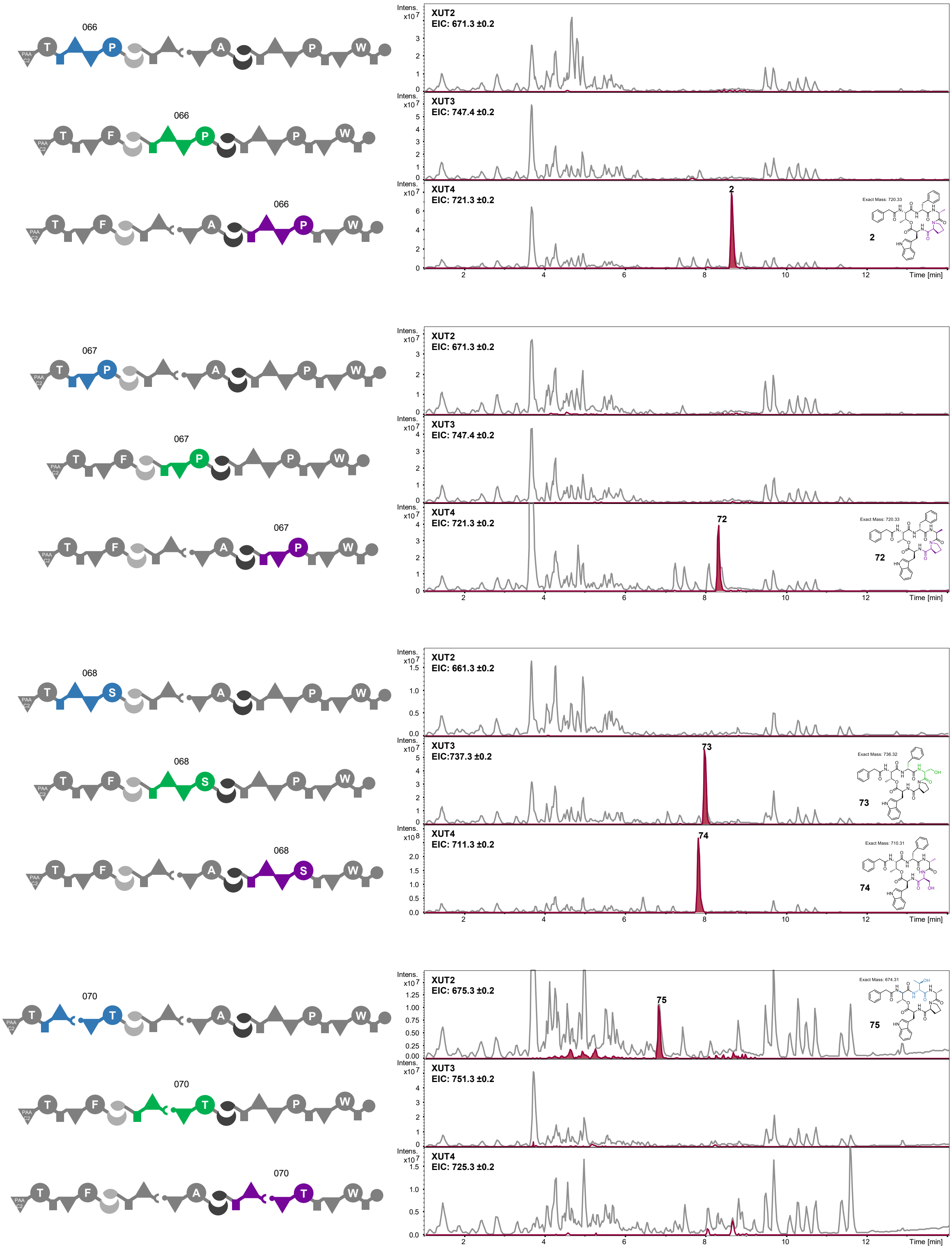

**Supplementary Figure 15 (continued) | Single-exchange NRPS chromatograms.**

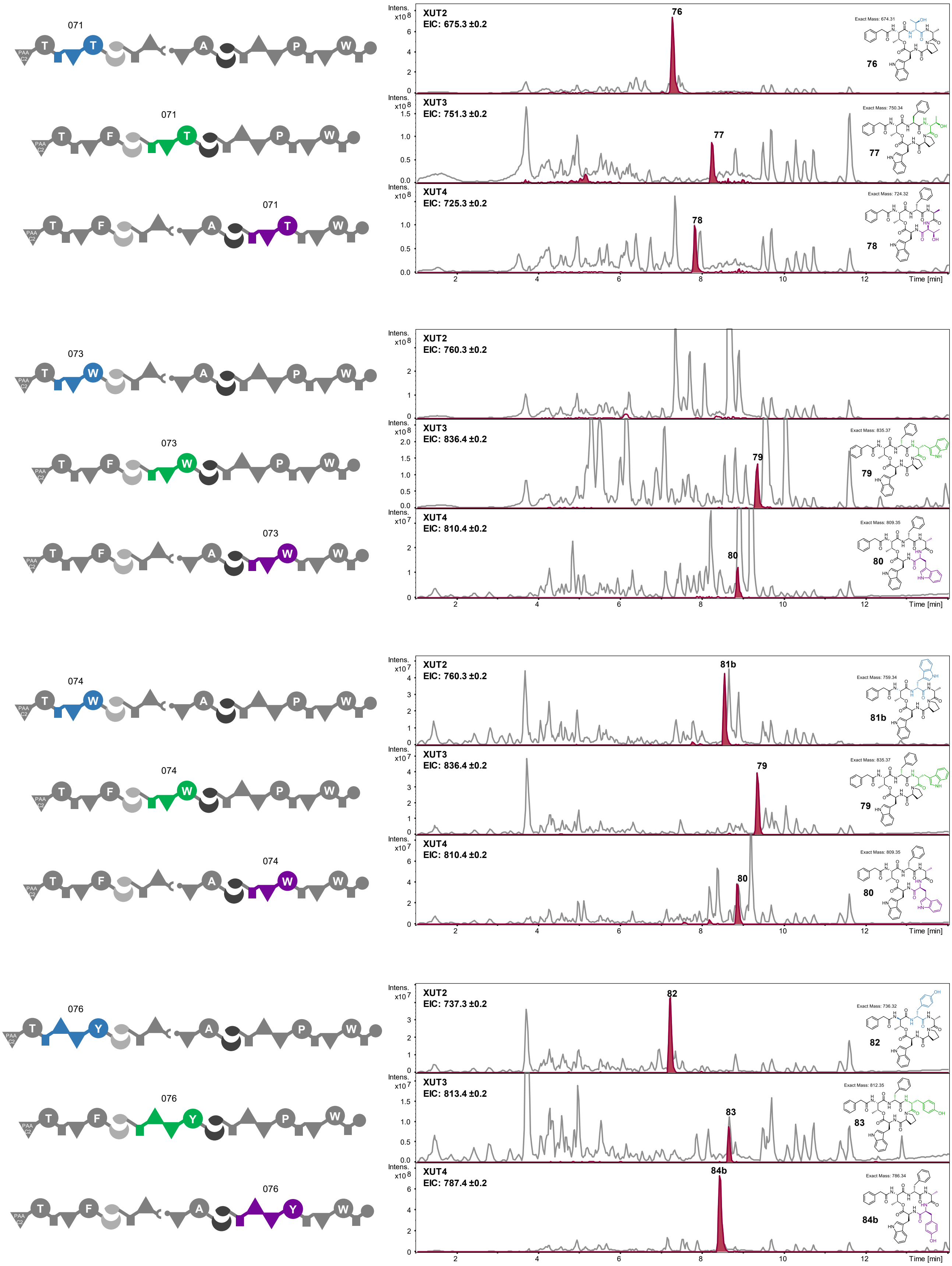

**Supplementary Figure 15 (continued) | Single-exchange NRPS chromatograms.**

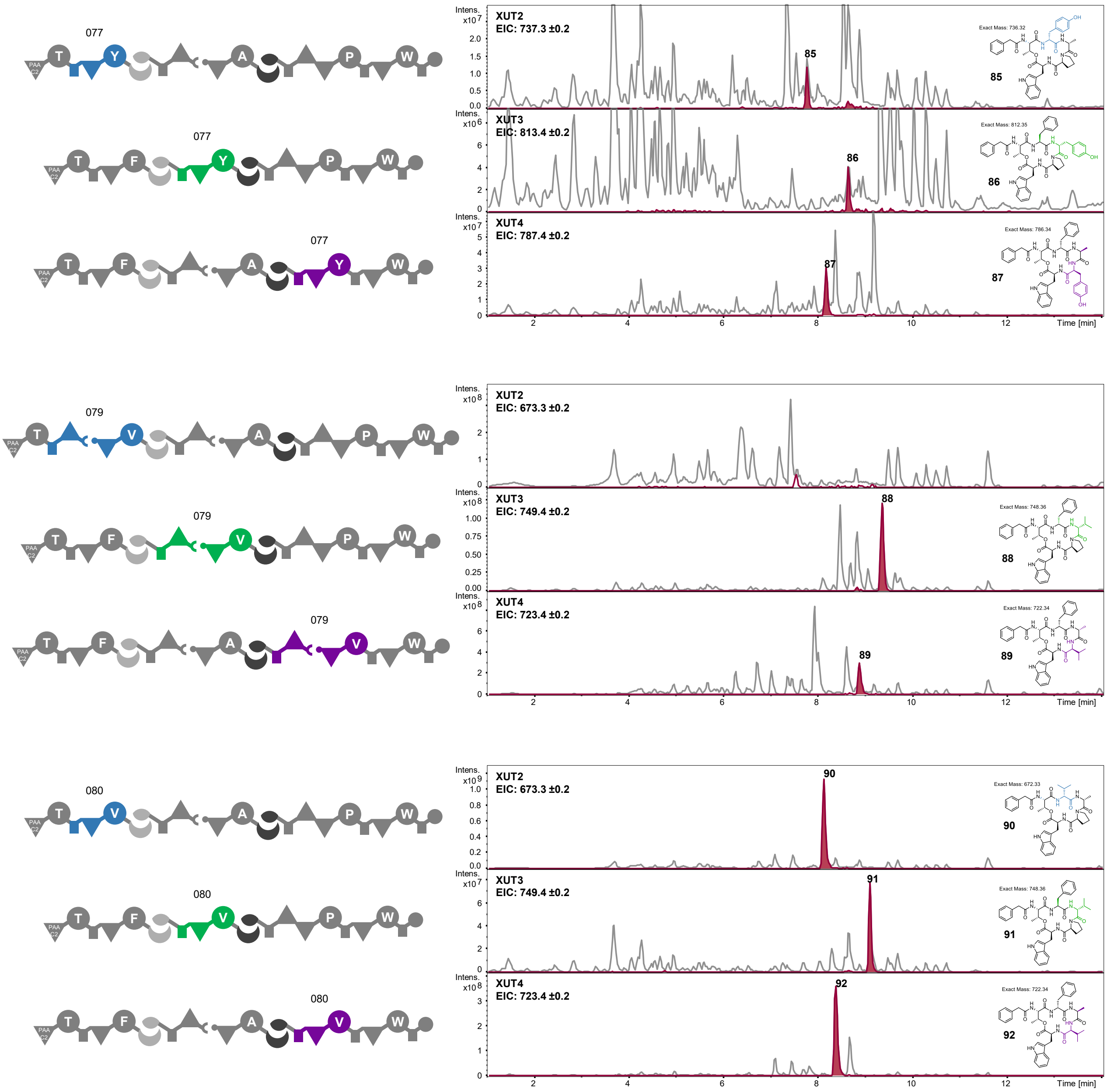

**Supplementary Figure 15 (continued) | Single-exchange NRPS chromatograms.**

**a**

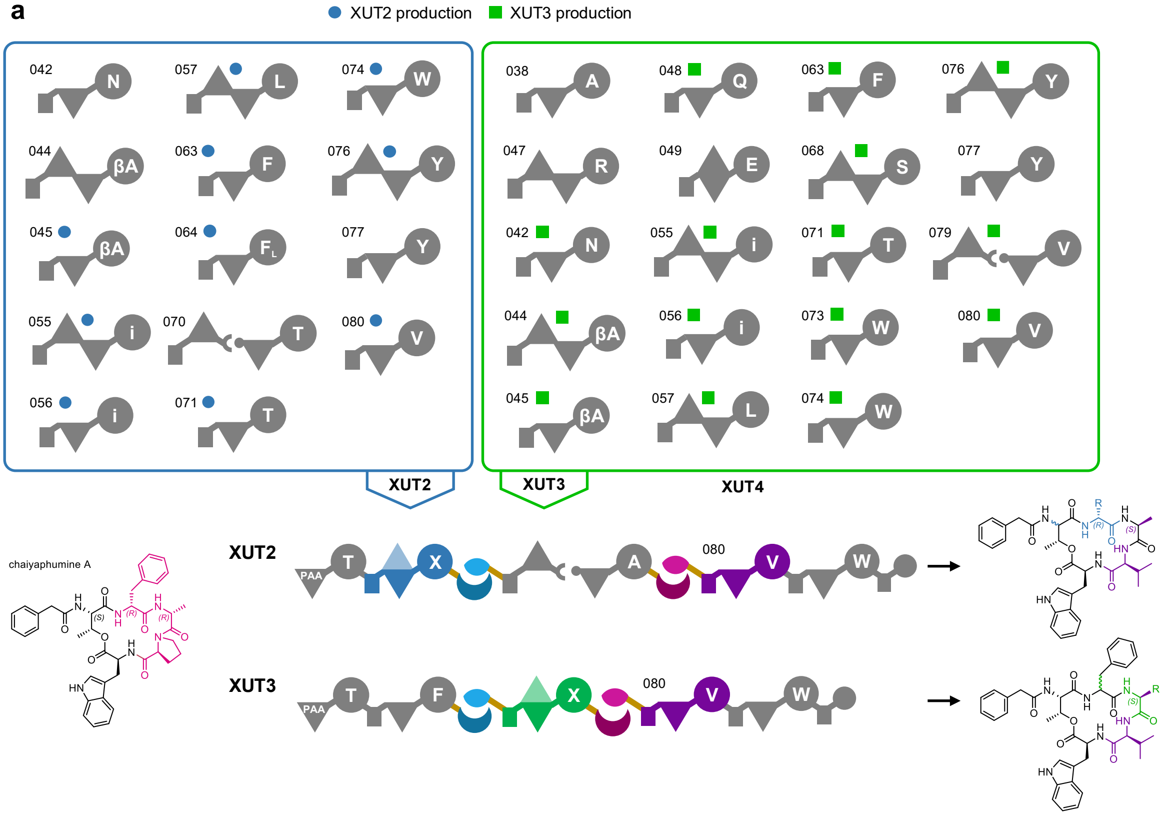

**b**

| | Architecture | | Source organsism | Source cluster | Source | XUT4 =Val | |
|---|---|---|---|---|---|---|---|
| **#** | **C dom** | **A dom** | | | **XUT** | **2** | **3** |
| **038** | **LCL** | **Ala** | *X. khoisanae* DSM 25463 | Xenoamicin | XUT2 | | |
| **047** | **E-DCL** | **Arg** | *X. mauleonii* DSM 17908 | Fitayylide derivat | XUT6 | | |
| **042** | **LCL** | **Asn** | *X. innexi DSM* 16336 | Fabclavine | XUT3 | | |
| **044** | **E-DCL** | **b-Ala** | *X. nematophila* ATCC 19061 | Xenematide | XUT4 | | |
| **045** | **LCL** | **b-Ala** | *X. innexi* DSM 16336 | Fitayylide | XUT3 | | |
| **048** | **LCL** | **Gln** | *X. romanii* DSM 17910 | Intrazentin derivat | XUT4 | | |
| **049** | **CE** | **Glu** | *P. temperata thracensis* DSM 15199 | unknown | XUT5 | | |
| **055** | **E-DCL** | **Ile** | *Xenorhabdus* KK7.4 | Xenobactin | XUT5 | | |
| **056** | **LCL** | **Ile** | *Xenorhabdus* KK7.4 | Fiayylide derivat | XUT6 | | |
| **057** | **E-DCL** | **Leu** | *X. cabanillasii* JM26 | Taxlllaide derivat | XUT6 | | |
| **063** | **LCL** | **Phe** | *Xenorhabdus* PB61.4 | Chaiyaphumine | XUT2 | | |
| **064** | **LCL** | **Phe** | *P. laumondii* TT01 DSM 15139 | GxpS | XUT3 | | |
| **068** | **E-DCL** | **Ser** | *Xenorhabdus* KK7.4 | Fitayylide derivat | XUT2 | | |
| **070** | **E-DCL** | **Thr** | *P. temperata* K122 | unknown | XUT4 | | |
| **071** | **LCL** | **Thr** | *Xenorhabdus* KK7.4 | Xenobactin | XUT3 | | |
| **073** | **LCL** | **Trp** | *X. hominickii* DSM 17903 | Xenematide/Taxlllaide | XUT5 | | |
| **074** | **LCL** | **Trp** | *Xenorhabdus* KJ12.1 | Xenoprotide | XUT3 | | |
| **076** | **E-DCL** | **Tyr** | *X. innexi* DSM 16336 | Fitayylide | XUT5 | | |
| **077** | **LCL** | **Tyr** | *X. stockiae* DSM 17904 | Xenoprotide derivat | XUT3 | | |
| **079** | **E-DCL** | **Val** | *X. hominickii* DSM 17903 | unknown | XUT3 | | |
| **080** | **LCL** | **Val** | *Xenorhabdus* KK7.4 | Xentivialpeptide | XUT6 | | |

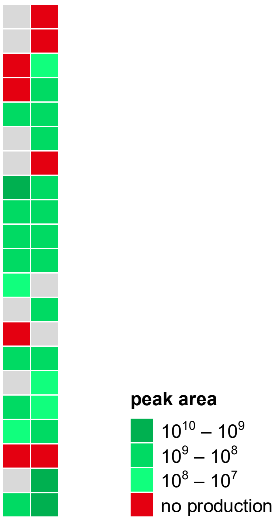

**Supplementary Figure 16 | Double-exchange NRPS.** All corresponding chromatograms are shown in Supplementary Fig. 17.

**c**

**25 / 33 novel NRPs produced**

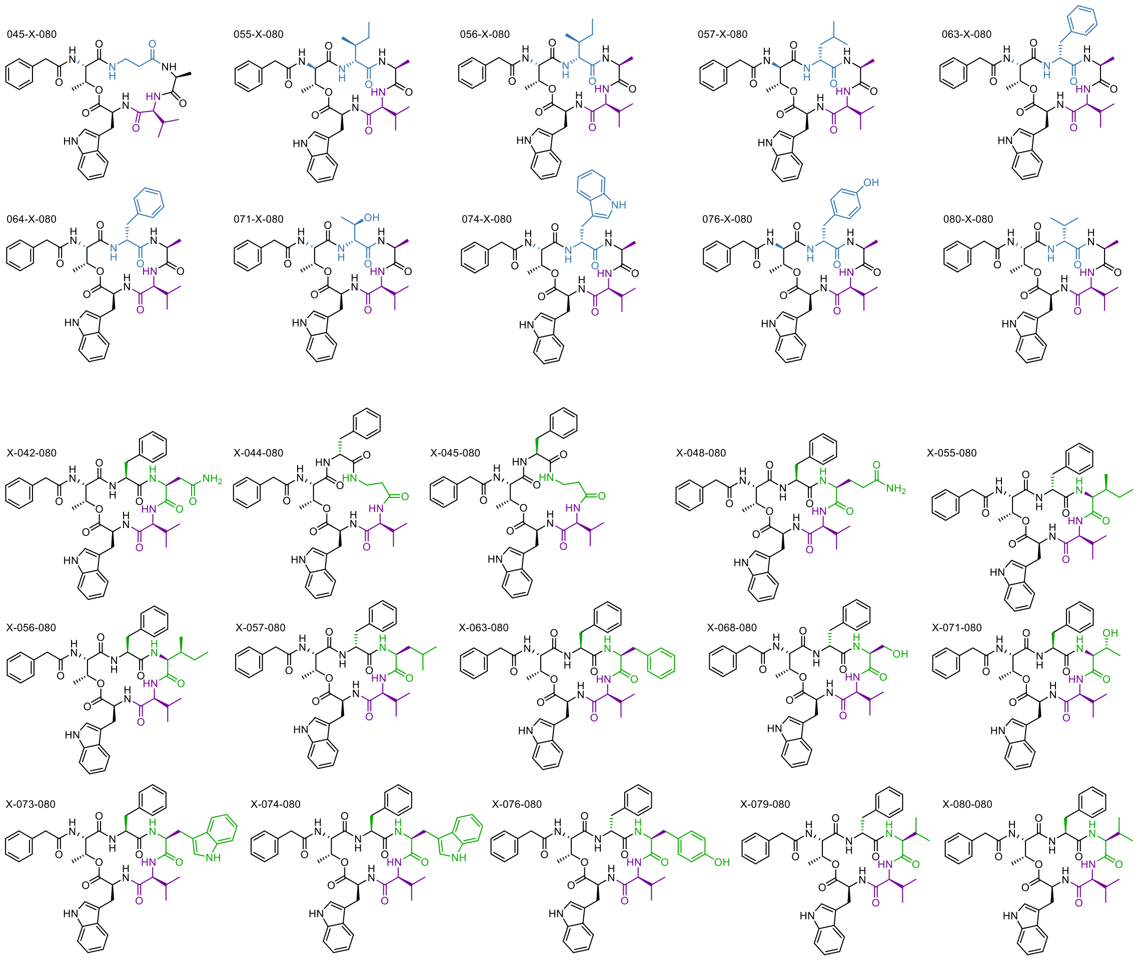

**Supplementary Figure 16 (continued) | Double-exchange NRPS.**

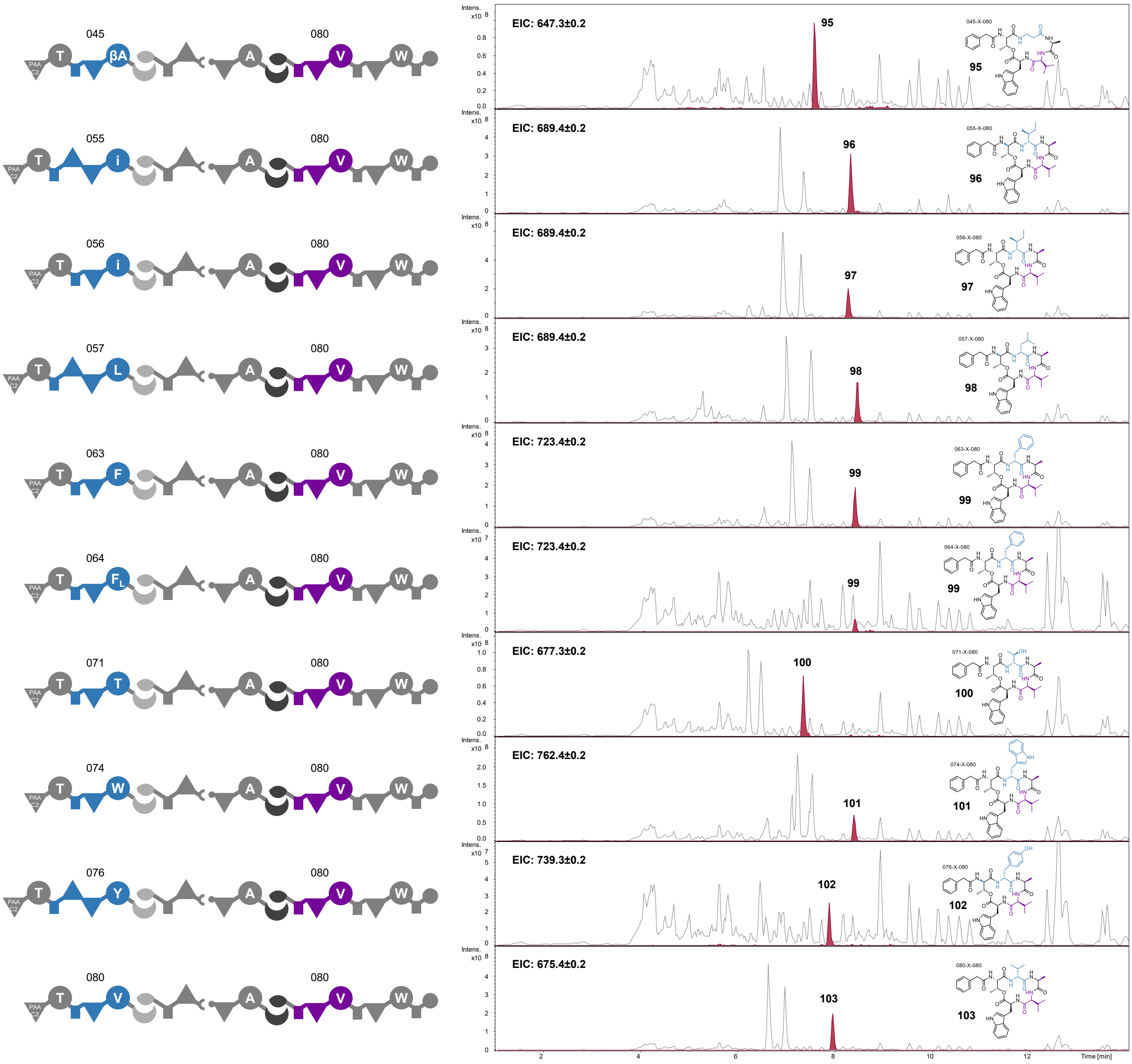

**Supplementary Figure 17 | Double-exchange NRPS chromatograms.**

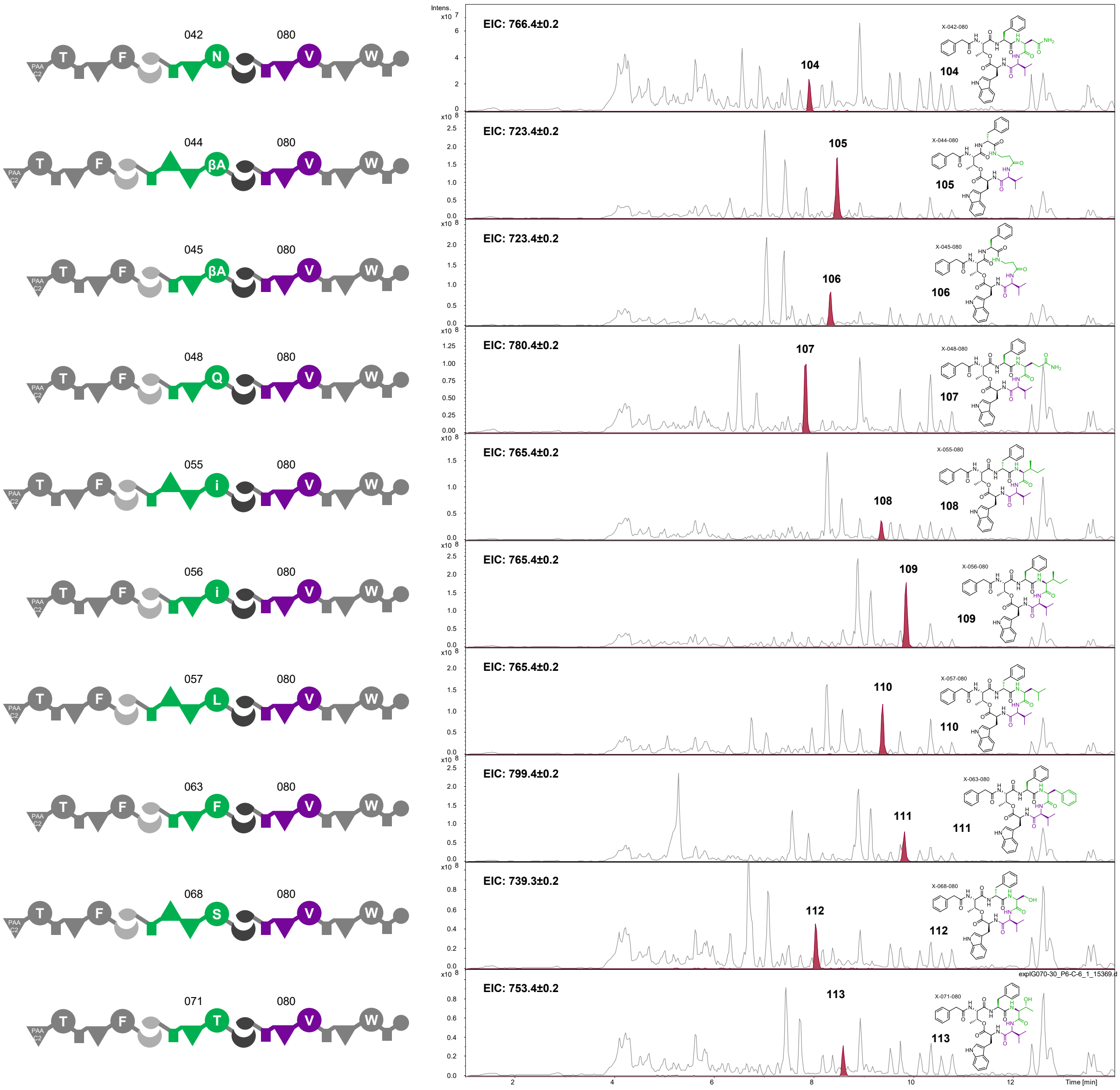

**Supplementary Figure 17 (continued) | Double-exchange NRPS chromatograms.**

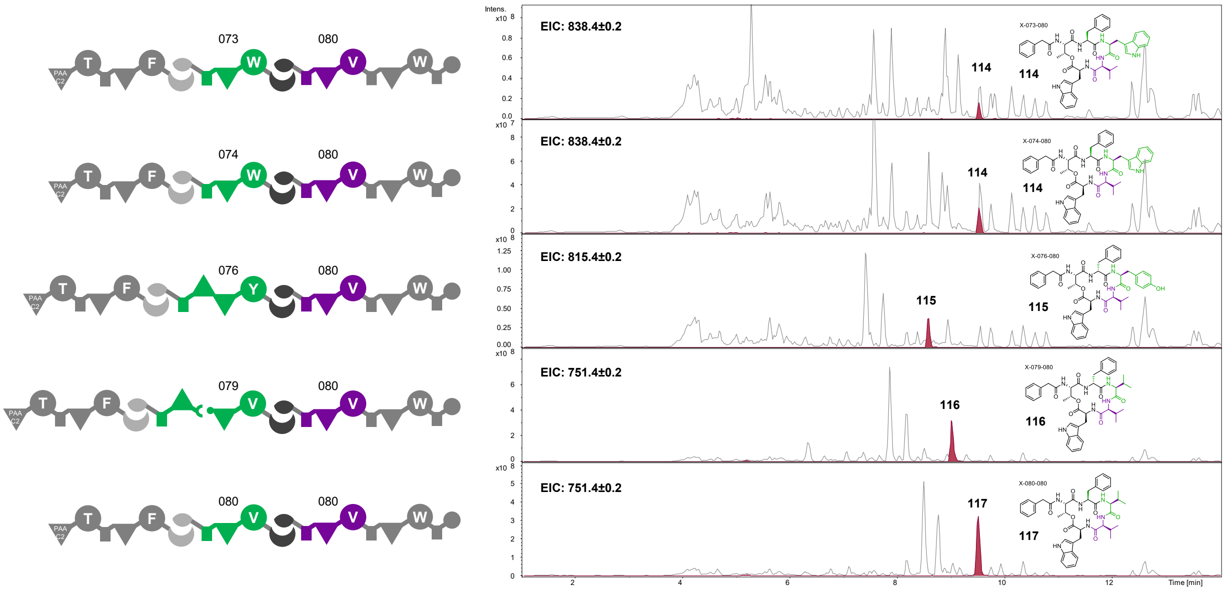

**Supplementary Figure 17 (continued) | Double-exchange NRPS chromatograms.**

**a**

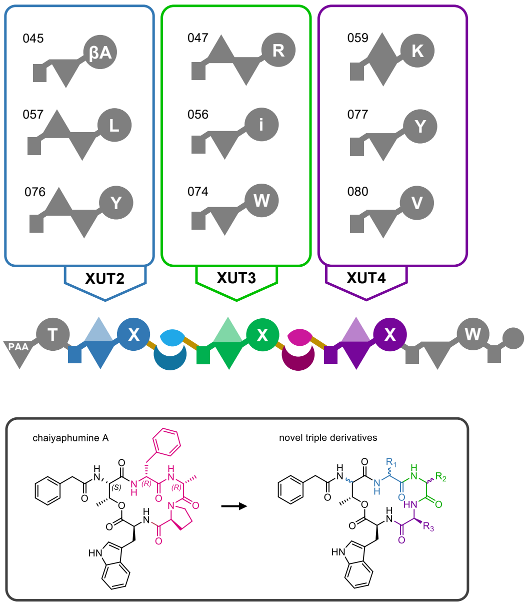

**c**

| | XUT2 | | XUT3 | | XUT4 | |
|---|---|---|---|---|---|---|
| **#** | **C dom** | **A dom** | **C dom** | **A dom** | **C dom** | **A dom** |
| 045-047-059 | LCL | b-Ala | E-DCL | Arg | CE | Lys |
| 045-047-077 | LCL | b-Ala | E-DCL | Arg | LCL | Tyr |
| 045-047-080 | LCL | b-Ala | E-DCL | Arg | LCL | Val |
| 045-056-059 | LCL | b-Ala | LCL | Ile | CE | Lys |
| 045-056-077 | LCL | b-Ala | LCL | Ile | LCL | Tyr |
| 045-056-080 | LCL | b-Ala | LCL | Ile | LCL | Val |
| 045-074-059 | LCL | b-Ala | LCL | Trp | CE | Lys |
| 045-074-077 | LCL | b-Ala | LCL | Trp | LCL | Tyr |
| 045-074-080 | LCL | b-Ala | LCL | Trp | LCL | Val |
| 057-047-059 | E-DCL | Leu | E-DCL | Arg | CE | Lys |
| 057-047-077 | E-DCL | Leu | E-DCL | Arg | LCL | Tyr |
| 057-047-080 | E-DCL | Leu | E-DCL | Arg | LCL | Val |
| 057-056-059 | E-DCL | Leu | LCL | Ile | CE | Lys |
| 057-056-077 | E-DCL | Leu | LCL | Ile | LCL | Tyr |
| 057-056-080 | E-DCL | Leu | LCL | Ile | LCL | Val |
| 057-074-059 | E-DCL | Leu | LCL | Trp | CE | Lys |
| 057-074-077 | E-DCL | Leu | LCL | Trp | LCL | Tyr |
| 057-074-080 | E-DCL | Leu | LCL | Trp | LCL | Val |
| 076-047-059 | E-DCL | Tyr | E-DCL | Arg | CE | Lys |
| 076-047-077 | E-DCL | Tyr | E-DCL | Arg | LCL | Tyr |
| 076-047-080 | E-DCL | Tyr | E-DCL | Arg | LCL | Val |
| 076-056-059 | E-DCL | Tyr | LCL | Ile | CE | Lys |
| 076-056-077 | E-DCL | Tyr | LCL | Ile | LCL | Tyr |
| 076-056-080 | E-DCL | Tyr | LCL | Ile | LCL | Val |
| 076-074-059 | E-DCL | Tyr | LCL | Trp | CE | Lys |
| 076-074-077 | E-DCL | Tyr | LCL | Trp | LCL | Tyr |
| 076-074-080 | E-DCL | Tyr | LCL | Trp | LCL | Val |

**b**

**15 / 27 novel NRPs produced**

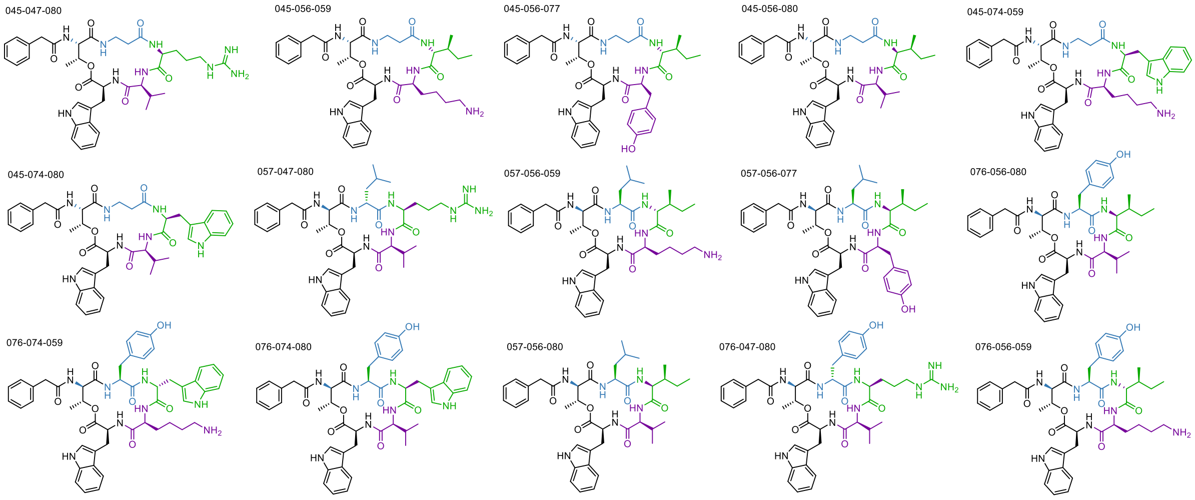

**Supplementary Figure 18 | Triple-exchange NRPS.** All corresponding chromatograms are shown in Supplementary Fig. 19.

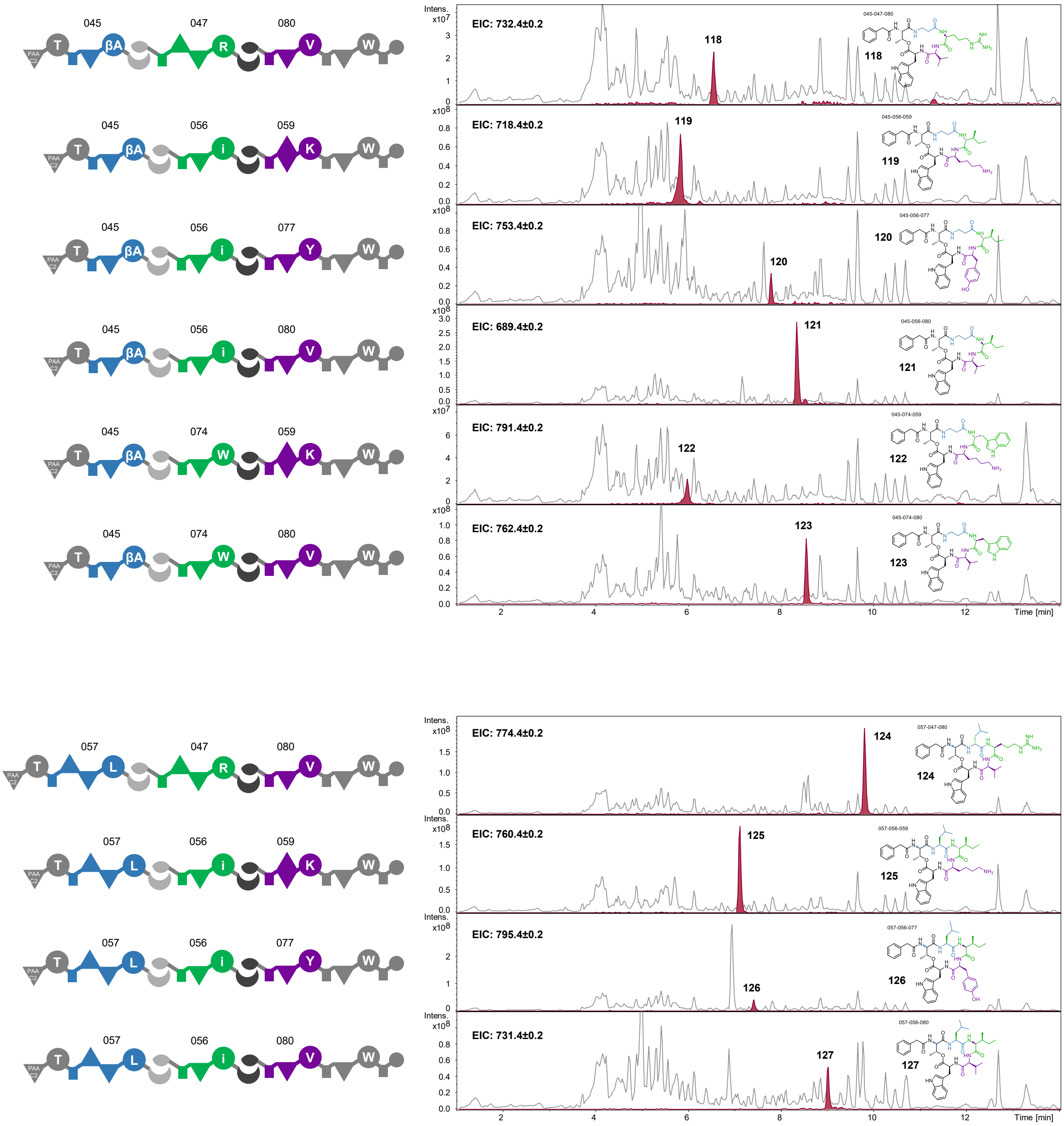

**Supplementary Figure 19 | Triple-exchange NRPS chromatograms.**

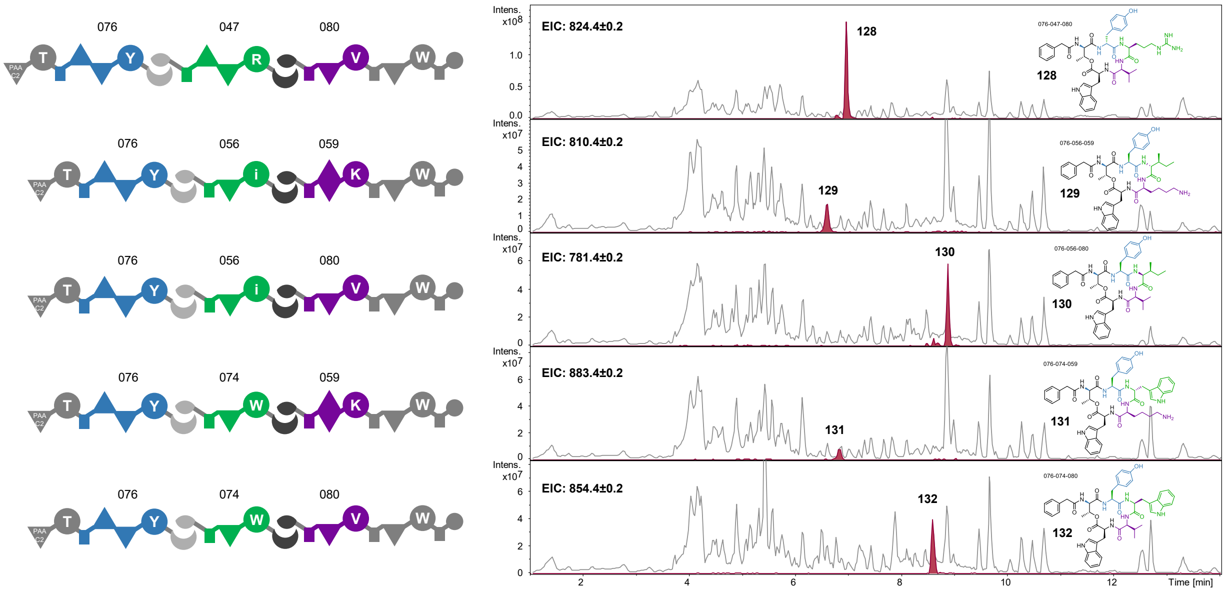

**Supplementary Figure 19 (continued) | Triple-exchange NRPS chromatograms.**
